# Post-integration restriction of HIV-1 by genome maintenance factors and transcriptional regulators

**DOI:** 10.64898/2026.12.15.774096

**Authors:** Meta Volcic, Guillermo Gosálbez, Annika C. Betzler, Caterina Prelli Bozzo, Alexandre Laliberté, Qinya Xie, Chiara Pastorio, Sabrina Noettger, Denise Clesle, Dorota Kmiec, Stefan Krebs, Alexander Graf, Antoine Dutilleul, Maryam Bendoumou, Gael Petitjean, Monsef Benkirane, Carine van Lint, Konstantin M.J. Sparrer, Frank Kirchhoff

## Abstract

Viral fitness is shaped by antiviral defenses as well as cellular factors and processes that viruses exploit for productive infection. While dedicated antiviral factors are well studied, host-dependency and cell-state regulators remain poorly understood. To systematically identify cellular constraints on HIV-1 replication, we developed a genome-wide CRISPR-Cas9 screen using fully replication-competent HIV-1 libraries encoding >77,000 sgRNAs. At endogenous expression levels, HIV-1 replication was mainly restricted by host-dependency and cell-state regulators rather than interferon-induced antiviral sensors and effectors. Functionally diverse hits converged on proviral transcription and included genome maintenance factors and structurally diverse C2H2 zinc-finger proteins. Among these, ZNF628, a constitutively expressed zinc-finger protein lacking a KRAB domain, potently and selectively suppressed HIV-1 LTR activity. All eleven candidates examined restricted HIV-1 replication in primary CD4⁺ T cells. Our findings reveal genome maintenance and transcriptional regulation as determinants of HIV-1 fitness and establish proviral gene expression as recurrent target of cellular restriction.

**Highlights:**

- Genome-wide HIV-1-guided CRISPR screens identify restrictive host factors
- HIV-1 group M is constrained by host-dependency and cell-state regulators
- DNA metabolism and repair factors suppress HIV-1 replication fitness
- ZNF628 is a potent and selective repressor of the HIV-1 LTR

## INTRODUCTION

Viruses and their hosts co-evolve in a dynamic interplay in which host cells deploy intrinsic and innate defenses to restrict infection, while viruses evolve mechanisms to exploit, evade, counteract and reprogram cellular functions^1–5^. Cellular constraints on viral replication can be conceptually divided into three classes^6–9^. First, antiviral defense factors sense infection and activate innate responses or directly inhibit viral components or replication steps. Second, host-dependency regulators limit cellular processes that viruses require for efficient replication. Third, cell-state regulators establish cellular conditions that limit the magnitude or duration of productive infection. Viral fitness therefore depends not only on engaging dependency factors and overcoming antiviral defenses, but also on reshaping cellular processes and states to maximize production of infectious progeny^10,11^. Although a variety of host dependency and restriction factors have been identified, many remain to be discovered, and even less is known about the complex cellular pathways and states that collectively shape viral replication^4,5,12,13^. Defining these host determinants is essential for understanding virus–host interactions and assessing pandemic risks.

HIV-1 exemplifies the evolutionary arms race between viruses and their hosts. Its accessory proteins Vif, Vpu, Vpr and Nef antagonize well-characterized restriction factors, while extensively remodelling infected cells to promote productive replication^1,4,14^. Despite significant advances, our understanding of the cellular mechanisms that constrain HIV-1 replication remains incomplete. Potent anti-HIV activities persist in primary CD4⁺ T cells, macrophages, and commonly used cell models, after known restriction factors are eliminated^15–18^. These observations indicate that important cellular constraints of HIV-1 remain to be discovered.

Previous screens provided insights into host determinants of HIV-1 replication but have intrinsic limitations^19–22^. For example, many relied on overexpression, VSV-G-pseudotyped particles, single-cycle infection systems, or HIV variants lacking accessory genes. RNAi approaches can suffer from limited reproducibility^19,20,23^ and may activate innate sensors, potentially confounding *bona fide* antiviral effectors^20,23,24^. CRISPR screens relied on single-round infection assays in cells modified to express Cas9 and sgRNAs prior to viral challenge^19,20,22,25^. These approaches are therefore biased towards early stages of the viral replication cycle and may fail to identify determinants that act during later stages of infection or only become evident over several rounds of replication.

To address these gaps, we developed a replication-competent HIV-1–guided CRISPR screen in which the virus itself encodes sgRNAs targeting host genes^26^. This “traitor virus” (TV) approach allows HIV-1 to genetically disable cellular functions that limit its replication at endogenous expression levels and without prior manipulation of the target cells^27^. Thus, virus-driven enrichment of sgRNAs is a direct indicator of replication fitness and allows identification of antiviral defense factors, host-dependency and cell-state regulators. Because selection occurs during multi-round replication with authentic HIV-1 and intact accessory genes, effects are amplified during viral propagation and cover all steps of the viral replication cycle after proviral integration.

Our initial HIV-1 and SIVcpz TV screens identified cellular factors restricting viral transcription, release, and infectivity but were limited to ∼500 host genes^26,28^. Here, we expanded the TV approach to the genome-wide level for systematic high-resolution identification of cellular constraints on HIV-1 fitness. Our screen identified diverse, largely IFN-independent candidates involved in transcriptional regulation, cell-cycle control and apoptosis, Wnt and NF-κB signaling, trafficking, RNA metabolism, and DNA/chromatin-associated processes. Functional analyses uncovered roles for DNA metabolism and repair factors in restricting productive HIV-1 infection in primary CD4⁺ T cells and identified the transcriptional regulator ZNF628 as a selective inhibitor of HIV-1 transcription. Together, these findings reveal cellular factors and processes that restrict pandemic HIV-1 at endogenous levels in human T cells beyond classical antiviral defenses. The available genome-wide TV screen data and libraries provide valuable information and resources.

## RESULTS

### Genome-wide HIV-1 TV screens identify candidate restrictive host genes

To generate replication-competent HIV-1 constructs capable of targeting all annotated protein-encoding human genes, we inserted >77,000 distinct sgRNAs representing the genome-wide Brunello library^29^ into the NL4-3 molecular clone (Figure 1A; STAR Methods). Restriction analysis confirmed the presence of the sgRNA expression cassettes and the absence of undesired recombination products (Figure S1A). Deep sequencing showed that all sgRNAs were represented in the proviral library, with >99.8% of all 19,112 targeted genes represented by 4 sgRNAs (Figure S1B). The sgRNA distribution in viral stocks produced by transfected HEK293T cells closely matched that of the proviral TV library (Figures 1B and S1C) and insertion of the cassettes did not impair HIV-1 infectivity (Figure 1C).

**Figure 1.**
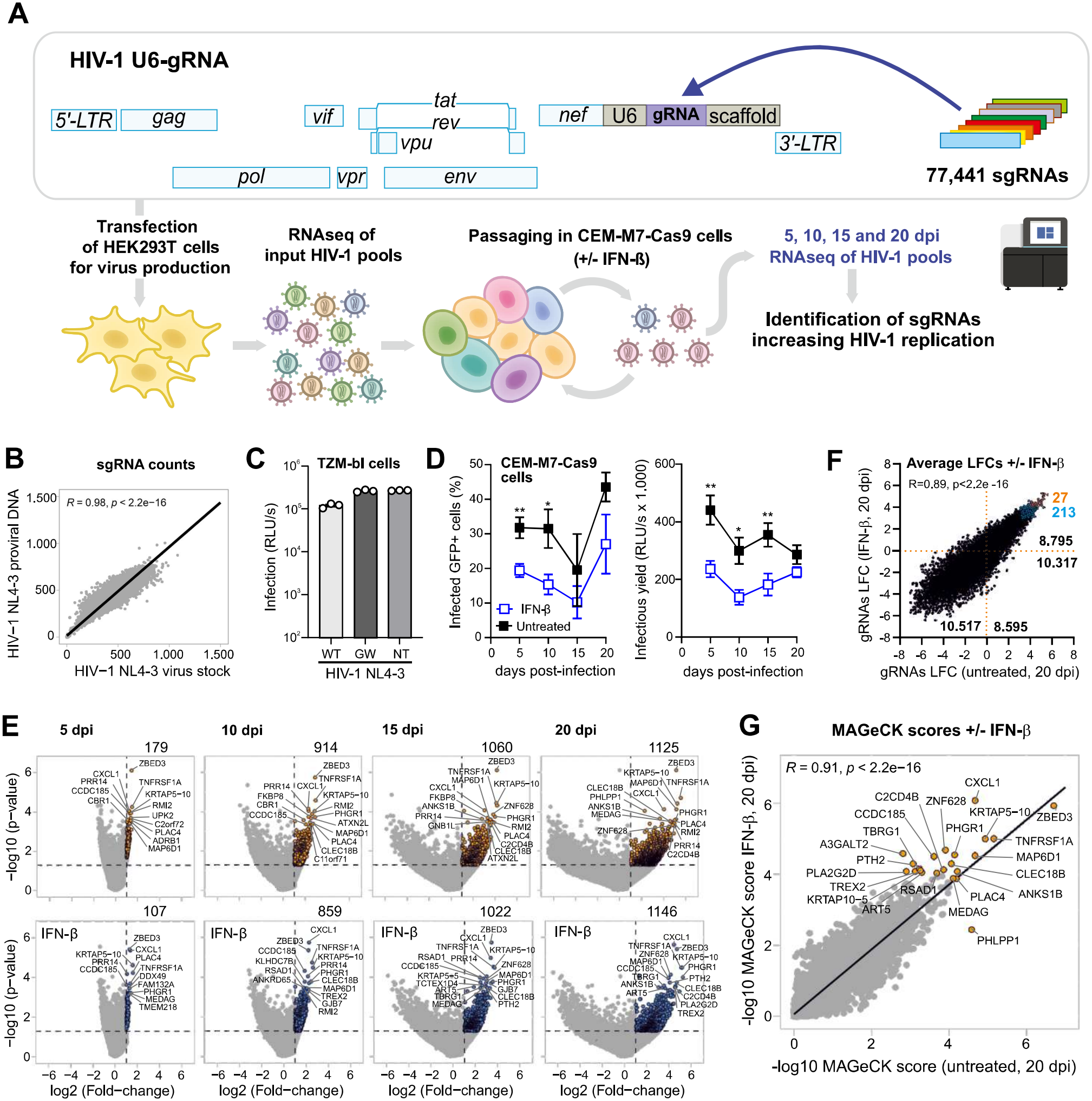
Genome-wide HIV-1 CRISPR screens in CEM-M7-Cas9 cells. **(A)** Schematic of the pooled HIV-1–based CRISPR screening strategy. Proviral HIV-1 constructs encoding sgRNA cassettes are transfected into HEK293T cells, and progeny viruses are passaged in Cas9-expressing cells ± IFN-β. Supernatants collected at 5, 10, 15, and 20 dpi are sequenced to quantify sgRNA enrichment, and top candidates are functionally validated. The U6–sgRNA scaffold is not to scale. **(B)** Correlation of sgRNA read counts between the proviral DNA and virus stock of the HIV-1 NL4-3 library. **(C)** Infectious virus production from HEK293T cells transfected with parental HIV-1 NL4-3 (WT), or derivative thereof containing the genome-wide sgRNA library (GW), or a non-targeting control (NT), measured by TZM-bl assay (mean ± SEM, n = 3). **(D)** Replication kinetics of the HIV-1 sgRNA library in CEM-M7-Cas9 cells ± IFN-β, showing percentages of infected (GFP⁺) cells (left) and infectious virus yields (right) (mean ± SD, *n* = 3; two-tailed Welch’s *t*-test, *p < 0.05, **p < 0.01). **(E)** Volcano plots of sgRNA enrichment over time ± IFN-β. Highlighted genes have log₂ fold-change > 1 and p < 0.05; total enriched gene counts and the top 15 hits are indicated. **(F)** Correlation of mean sgRNA log₂ fold-changes (LFCs) at 20 dpi in untreated versus IFN-β-treated cells (4 sgRNAs/gene). Orange, 27 genes with LFC > 4; light blue, 213 genes with LFC between 3 and 4 under both conditions. **(G)** Correlation of gene-level MAGeCK scores at 20 dpi in untreated versus IFN-β-treated cells. See also Figures S1 and S2.

The HIV-1 TV library was passaged in CEM-M7-Cas9 cells in six independent cultures, three each with and without IFN-β (Figure 1D). Essentially all sgRNAs were represented in the input virus stock (Figure S1D). Sequencing of viral progeny followed by MAGeCK analysis^30^ revealed progressively declining library evenness and increasing enrichment of specific sgRNAs (Figure 1E). These changes were highly reproducible across infections (Figures 1F and S1D), consistent with selection rather than stochastic bottlenecking.

After 20 days, sgRNAs targeting >1,000 genes showed a mean enrichment of >2-fold with a MAGeCK *p value* <0.05 (Figure 1E; Tables S1 and S2; all timepoints in Table S3). Other sgRNAs were rapidly depleted, particularly those targeting core-essential cellular genes, such as *POLR1A*, which encodes the catalytic subunit of RNA polymerase I required for ribosomal RNA synthesis (log₂FC −6.1), or known HIV-1 dependency factors, such as *CUL5* (Vif–Cullin5), *ALIX/PDCD6IP* (ESCRT budding), *TNPO3* and *NUP153* (nuclear import) and *DDX3X* (Rev-dependent RNA export) (Figure S1E). Enrichment was more reproducible than depletion (Figure S1F) and fold-changes of sgRNA abundance during virus propagation correlated well across independent infections (R² = 0.727 and 0.779 in the absence and presence of IFN-β, respectively; Figure S1G). Candidates were defined as genes with a MAGeCK positive-selection p value below 0.05, a gene-level log₂ fold change above 1, and support from at least two independent sgRNAs. Combining effect size with concordance across independent sgRNAs sharing the same target gene provides the most informative ranking in this design^30^.

The sgRNA distributions emerging in the presence and absence of IFN-β correlated strongly (Figures 1F and 1G). sgRNAs targeting 27 genes showed an average increase of ≥16-fold and those targeting an additional 213 genes showed 8- to 16-fold enrichment under both conditions. A further 39 genes exceeded 8-fold enrichment in both conditions but fell into different enrichment classes in the two conditions (Table S4). Daily selection coefficients were calculated by normalizing the observed fold enrichment to the observation period in days. For the 27 top hits, median daily selection coefficients were 0.160 day⁻¹ (range, 0.139–0.193) without IFN-β and 0.151 day⁻¹ (range, 0.139–0.182) with IFN-β (untreated versus IFN-β-treated, paired Wilcoxon test, p = 0.003). For comparison, the absence of IFN-β conferred a daily replication advantage of similar magnitude (s ≈ 0.125 day⁻¹), estimated from viral yields at 5 days post-infection (dpi). The top 27 hits included ZBED3, a regulator of Wnt/β-catenin signaling^31^; CXCL1, a chemokine with potential autocrine anti-HIV activity^32^; and *TNFRSF1A*, encoding TNFR1, the receptor for TNF-α that mediates inflammatory signaling and CXCL1 induction^33^ (Figure 1G). All 27 genes enriched >16-fold carried at least 3 of 4 concordant targeting sgRNAs under both conditions.

IFN-β treatment reduced HIV-1 replication in CEM-M7-Cas9 cells (Figure 1D), induced ISGs and established antiviral factors (Figure S2A). It changed the mean gene-level log₂ fold change (LFC) of gRNAs targeting some innate immune genes, including IFITM2 and OAS1 from negative to positive (Table S5). None of these reached the candidate thresholds, and interferon-stimulated genes did not change more often than the genome-wide background (6.5% versus 7.4%; p = 0.74). Overall, gene expression levels correlated strongly between CEM-M7 cells and primary CD4⁺ T cells (Figure S2B). IFN-β treatment induced a core ISG response in both cell types (Figure S2C). HIV-1 infection upregulated 1,538 genes and downregulated 775 genes in CEM-M7 cells (Figure S2D). The IFN-induced transcriptional signature overlapped with but was weaker than the response to IFN-β (Figures S2E and S2F). The LFC of gRNAs targeting some ISGs increased ≥1.5-fold after HIV-1 infection, despite no detectable induction of IFN transcripts (Table S6).

Altogether, these results demonstrate highly reproducible HIV-1-driven sgRNA enrichment and indicate that most cellular genes limiting viral replication are constitutively expressed.

### Functional landscape of host genes limiting HIV-1 spread

To characterize the functional landscape of candidate restriction hits, we ranked all genes by MAGeCK (v0.5.9.2) score at day 20 post-infection and examined the 200 highest-ranked genes in untreated and IFN-β-treated CEM-M7-Cas9 cells (Figure 2A). Hits were assigned to four processes defined by explicit Gene Ontology Biological Process terms with ancestor propagation; no category nests within another, and genes qualifying for more than one process were assigned to a single category by priority order (Table S7). Among the 200 highest-ranked genes with positive log₂ fold changes, antiviral and innate immune defense accounted for six (3.0%) untreated and three (1.5%) with IFN-β, the highest ranked being TICAM1, at position 39 in the IFN-β screen and 126 in untreated cells. The predominant categories were gene expression and genome maintenance, cell fate, proliferation and adhesion, and protein and membrane homeostasis (Figures 2A and 2B). The untreated and IFN-β-treated sets shared 113 genes (56.5%) (Figure 2C). The 87 genes unique to each top-200 set were also candidates supported by several sgRNAs, with MAGeCK scores only slightly below those of the 113 shared hits. Thus, many differences between the two top-200 lists reflect the arbitrary ranking cutoff rather than genuine differences in antiviral activity in response to IFN-β.

**Figure 2.**
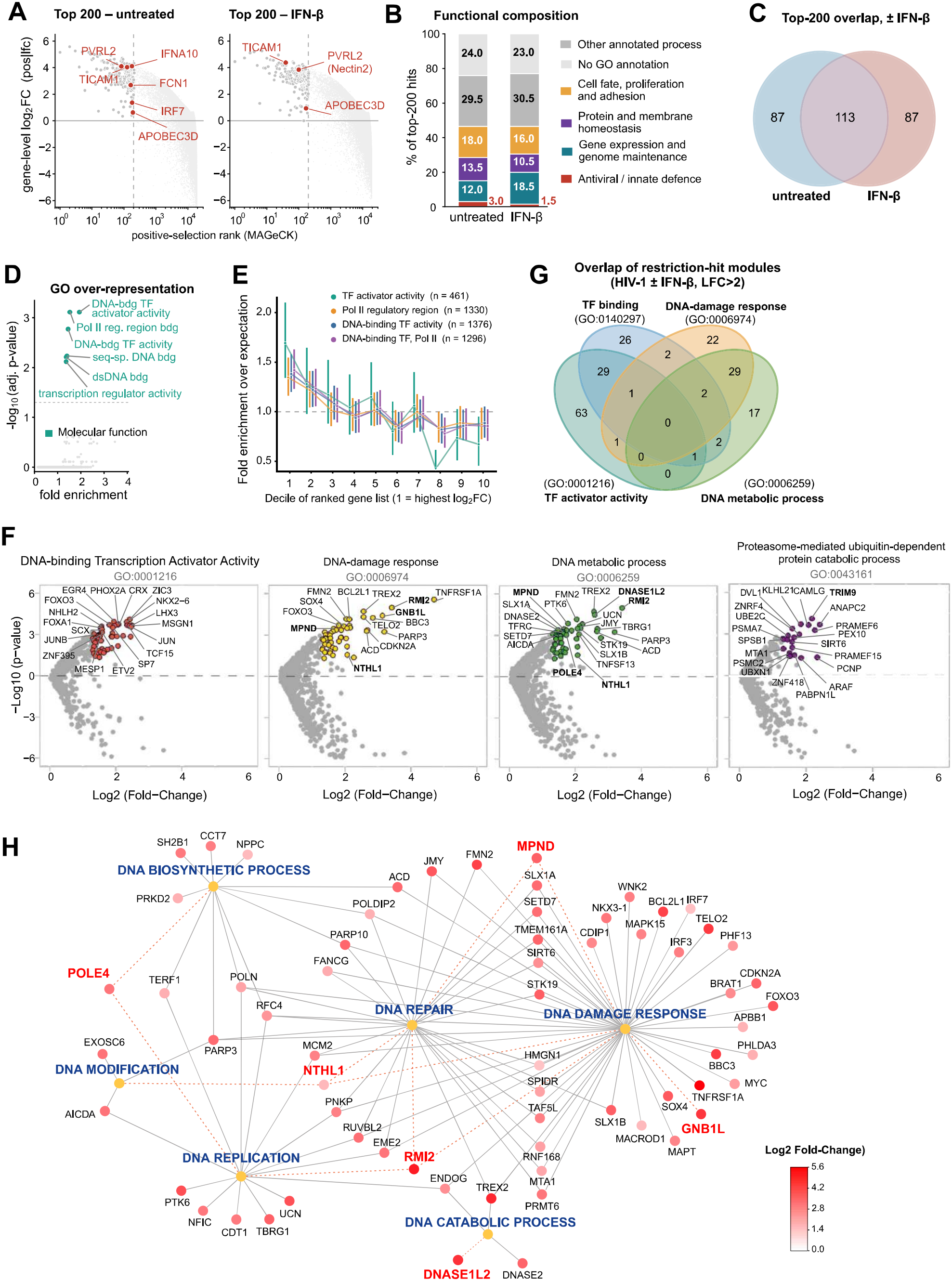
Functional classification of the top-ranked hits. (A) Gene-level log₂ fold changes versus MAGeCK positive-selection ranks at 20 dpi in untreated (left) and IFN-β-treated (right) CEM-M7-Cas9 cells. Light gray indicates all 19,112 screened genes, dark gray the 200 highest-ranked genes with positive log₂ fold changes, and red labeled genes involved in antiviral and innate immune defense. Dashed lines indicate rank 200. (B) Percentage of the top 200 hits assigned to the indicated GO biological process categories. All six categories are mutually exclusive; genes qualifying for more than one of the first four were assigned by priority order, and the last two comprise genes with broader or absent biological process annotations. See Table S7 for GO terms, individual gene assignments, and sensitivity analyses. (C) Overlap between the untreated and IFN-β-treated top-200 candidate sets (113 shared, 87 unique to each set; 287 unique genes). (D) GO enrichment of significant hits in untreated cells at 20 dpi (n = 1,019). Fold enrichment is plotted against −log₁₀ of Benjamini–Hochberg-adjusted p values. The dashed line indicates an adjusted p value of 0.05. Only representative terms from redundant categories are labeled. See Table S8 for all 18 significantly enriched terms, associated genes, and expression levels. (E) Genes (n = 18,781) were ranked by gene-level log₂FC. The ranking was split into ten bins of ∼1,878 genes, each an independent count; points show observed/expected membership per bin for four GO molecular function categories, offset horizontally to avoid overlap. Source values in Table S9. (F) Gene-level screen results for genes annotated to DNA-binding transcription activator activity (GO:0001216), DNA-damage response (GO:0006974), DNA metabolic process (GO:0006259), and proteasome-mediated ubiquitin-dependent protein catabolic process (GO:0043161). Colored points highlight genes in the indicated category; other genes are gray. Selected genes are labeled. The horizontal axis shows log₂ fold-change. (G) Overlap among enriched candidates (LFC>2, ± IFN-β) assigned to DNA-binding transcription activator activity, transcription-factor binding, DNA-damage response, and DNA metabolic process. (H) Gene–term network linking selected candidates to DNA biosynthetic process, DNA modification, DNA replication, DNA repair, DNA-damage response, and DNA catabolic process. Pink-to-red nodes represent genes; yellow nodes represent GO terms. Edges indicate annotation membership rather than physical interactions. Gene-node color intensity indicates log₂ fold-change. Selected candidates and their associated edges are highlighted in red. See also Figure S3.

GO overrepresentation analysis of the enriched gene set identified DNA-binding and transcription-related functions, including RNA polymerase II regulatory-region binding and cis-regulatory region sequence-specific DNA binding (Figure 2D; Table S8). To assess where in the screen transcription-regulatory genes fall, they were ranked by gene-level log₂FC and divided into ten equal bins. All four DNA-binding categories were significantly enriched in the top decile (1.35- to 1.69-fold; p = 8 × 10⁻⁷ to 3 × 10⁻⁵, hypergeometric test) but modestly depleted in the lowest deciles (Figure 2E; Table S9). These findings indicate that transcriptional regulators pose constraints on viral fitness. Consistent with this, the H3K9 methyltransferase EHMT2 (G9a), an established repressor of HIV-1 transcription^34^, ranked 237 and 112 in untreated and IFN-β-treated cells (Tables S1 and S2), providing an internal benchmark for the screen. Because HIV-1 replication is sensitive to cellular activation and proliferation, we specifically tested Gene Ontology categories covering T-cell proliferation, cell activation, cell-cycle progression and apoptotic signaling. None was significantly over-represented in the enriched or depleted arms (Figure S3A). Nevertheless, individual candidates mapped to these processes, as well as to RNA polymerase II-associated functions, transcriptional and chromatin regulation, innate immune signaling, ubiquitin-dependent protein regulation, and cytoskeletal trafficking (Figure S3B). Some of them have documented roles in HIV-1 replication. For example, the AP-1 subunit JUN binds the LTR^35^, and SLX1A and SLX1B form the structure-selective nuclease whose scaffold SLX4 is targeted by HIV-1 Vpr^36^.

Candidates also mapped to DNA-damage responses, DNA metabolic processes, and proteasome-mediated ubiquitin-dependent protein catabolism (Figure 2F). Only three genes in the DNA-binding transcription activator set overlapped with these sets (*IRF3*, *MYC* and *FOXL2*; Figure 2G). Genome-maintenance and transcription factors are therefore largely independent functional groups. A network analysis of the DNA-associated hits revealed numerous interconnected factors spanning DNA repair, replication, damage response, modification, biosynthesis and catabolism, with several strong hits distributed across these processes (Figure 2H). Altogether, these results indicate that DNA-related activities such as transcriptional regulation, DNA metabolism and the DNA-damage response play a major role in constraining HIV-1 replication.

### Factors involved in DNA metabolism restrict HIV-1 replication

While DNA-repair/metabolism and transcription factor hits showed little overlap, these processes are known to be mechanistically linked. For example, DNA-damage signaling activates LTR-binding factors such as NF-κB and chromatin-modifying metabolic and repair enzymes affect the accessibility and transcription of the proviral LTR^37–40^. Notably, our screen recovered factors at this interface, including the NAD⁺-dependent H3K9/H3K56 deacetylase SIRT6^41^ (enriched in both the chromatin and senescence sets) and the DNA-damage sensor PARP3^42^. We therefore hypothesized that these two modules act as a functionally linked axis rather than independent pathways (Figure S4A), and focused our initial functional validation on DNA-repair/metabolism factors to uncover previously unrecognized suppressors of HIV-1 fitness.

We prioritized *RMI2, NTHL1, DNASE1L2, GNB1L, MPND* and *POLE4* based on strong positive selection in both untreated and IFN-β-treated CEM-M7-Cas9 cells (Figure 3A) and support by independent sgRNAs (Table S10). Altogether, these candidates span the genome-maintenance activities highlighted by the network (Figure 2H). RMI2 is a component of the BLM–TOP3A–RMI1–RMI2 (BTR) complex, which resolves recombination intermediates and preserves genome integrity^43^. NTHL1 is a DNA glycosylase involved in base excision repair^44^, DNASE1L2 degrades chromatin during terminal differentiation^45^ and GNB1L promotes ATR- and ATM-dependent DNA damage responses^46^. MPND links ubiquitin signaling at damaged chromatin to DNA repair and transcriptional silencing^47,48^. POLE4 interacts with POLE3 to stabilize the DNA polymerase ε (POLε) complex required for leading-strand DNA synthesis^49^. Notably, POLE3 was recently shown to repress unintegrated HIV-1 DNA, thereby promoting integration and evasion of immune sensing^50^. Other base excision repair factors have been reported to facilitate rather than restrict HIV-1 integration^51^; none was enriched here, with OGG1, MUTYH and POLB ranking above 6,000 under both conditions (Tables S1 and S2), placing NTHL1 outside that paradigm. Their known roles in DNA metabolism and chromatin regulation prompted us to investigate whether they affect HIV-1 transcription and replication. For comparison, we also included TRIM9, as an E3 ubiquitin ligase and negative regulator of NF-κB activity^52^.

**Figure 3.**
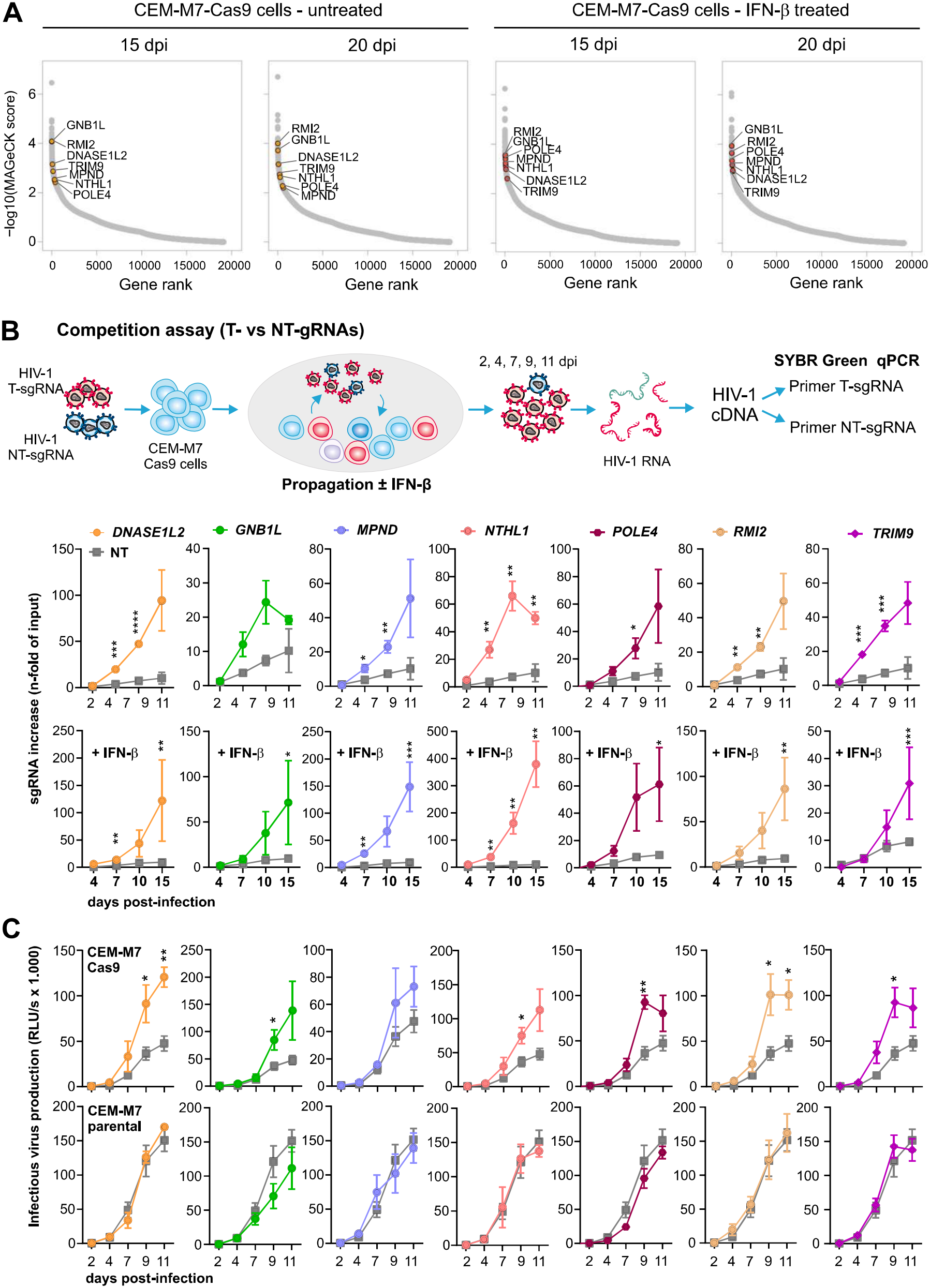
Validation of host genes involved in DNA metabolism and repair. **(A)** Gene rankings and MAGeCK scores at 15 and 20 dpi without (left) or with (right) IFN-β, highlighting GNB1L, RMI2, DNASE1L2, MPND, NTHL1, POLE4, and TRIM9. **(B)** Competition assays between isogenic R5-HIV-1 NL4-3 TV constructs carrying targeting or non-targeting (NT) sgRNAs in CEM-M7-Cas9 cells ± IFN-β. Top: experimental schematic. Bottom: relative abundance of targeting sgRNA genomes quantified by SYBR Green qPCR and normalized to input virus (day 0 = 1; mean ± SEM, n = 4; unpaired two-tailed t-test, *p < 0.05, **p < 0.01, ***p < 0.001, ****p < 0.0001). **(C)** Infectious virus production (RLU/s × 1,000) in CEM-M7-Cas9 (top, n = 4) and parental Cas9⁻ CEM-M7 cells (bottom, n = 3) infected with the indicated TV constructs (mean ± SEM; unpaired two-tailed t-test, *p < 0.05, **p < 0.01). See also Figure S4.

The enrichment efficiency of the sgRNAs was highly reproducible but varied between the individual guides (examples shown in Figure S4B). On average, sgRNAs containing higher levels of C and G residues showed increased enrichment rates, presumably due to stronger target binding (Figure S4C). To validate the screen, we used CCR5-tropic HIV-1 NL4-3 derivatives carrying the Env V3 loop of 92TH014^53^ and sgRNAs targeting each candidate or a non-targeting (NT) control.

In CEM-M7-Cas9 cells, viruses carrying individual targeting sgRNAs efficiently outcompeted the otherwise isogenic NT control, both with and without IFN-β (Figure 3B). All targeting sgRNAs increased infectious virus production in CEM-M7-Cas9 cells, whereas no increase was observed in parental cells lacking Cas9 (Figure 3C). Conversely, overexpression of all factors, except NTHL1, reduced HIV-1 replication in CEM-M7 cells (Figure S4D). The candidates were expressed at the mRNA and protein level and were not further induced by IFN-β (Figures S4E and S4F). Targeting sgRNAs reduced GNB1L, NTHL1, POLE4, RMI2 and TRIM9 protein levels by 26–51% in bulk cultures (Figure S4G). Because only a fraction of cells was infected, these measurements likely underestimate depletion in infected cells. Altogether, these results indicate that all seven factors restrict HIV-1 replication in CEM-M7-Cas9 cells at endogenous expression levels.

### DNA metabolism and repair factors limit HIV-1 replication in primary CD4⁺ T cells

We next examined the potential relevance of the seven candidates for HIV-1 replication in primary CD4⁺ T cells. RNA-seq indicated similar expression levels of the candidates in primary CD4⁺ T cells and CEM-M7-Cas9 cells (Figure S4E). Immunoblotting detected TRIM9, POLE4, GNB1L, NTHL1 and RMI2 in unstimulated primary CD4⁺ T cells, while MPND expression was strongly induced by PHA or CD3/CD28 stimulation (Figure S5A). Low-level DNASE1L2 expression was detectable by RT-PCR and RNA-seq but not by western blot. Consistent with our functional data, treatment with IFN-α, -β or -γ did not induce these factors (Figure S5B). Altogether, our findings show that the candidate factors are expressed in primary CD4⁺ T cells, albeit TRIM9 and DNASE1L2 only at low levels.

To test HIV-1 restriction in its primary target cells, we introduced Cas9 into activated primary CD4⁺ T cells and then infected the cells with HIV-1 constructs encoding gene-targeting or NT sgRNAs (Figure 4A). *Cas9* mRNA was detected by RT-qPCR (Figure 4B), and Cas9 protein was detectable after immunoprecipitation (Figure S5C). All seven targeting sgRNAs increased HIV-1 replication (Figure 4C). On average, infectious yields and p24 levels were about 2-fold higher than in NT controls (Figure 4D). In contrast, no significant enhancement was observed in CD4⁺ T cells lacking Cas9 expression (Figures 4D and S5D). Infectious yields correlated with p24 levels (R² = 0.761; p < 0.0001; Figure 4E). Targeting sgRNAs increased infectious virus yields and viral protein expression in Cas9-expressing primary T cells at 5 dpi (Figures 4F and 4G). Independent disruption of these candidate genes by conventional CRISPR/Cas9 prior to infection also increased production of the transmitted/founder HIV-1 strain CH058 by 2.2- to 5.5-fold (Figure 4H). Altogether, these findings show that endogenous RMI2, NTHL1, DNASE1L2, GNB1L, MPND, POLE4, and TRIM9 expression limits HIV-1 replication in primary CD4⁺ T cells.

**Figure 4.**
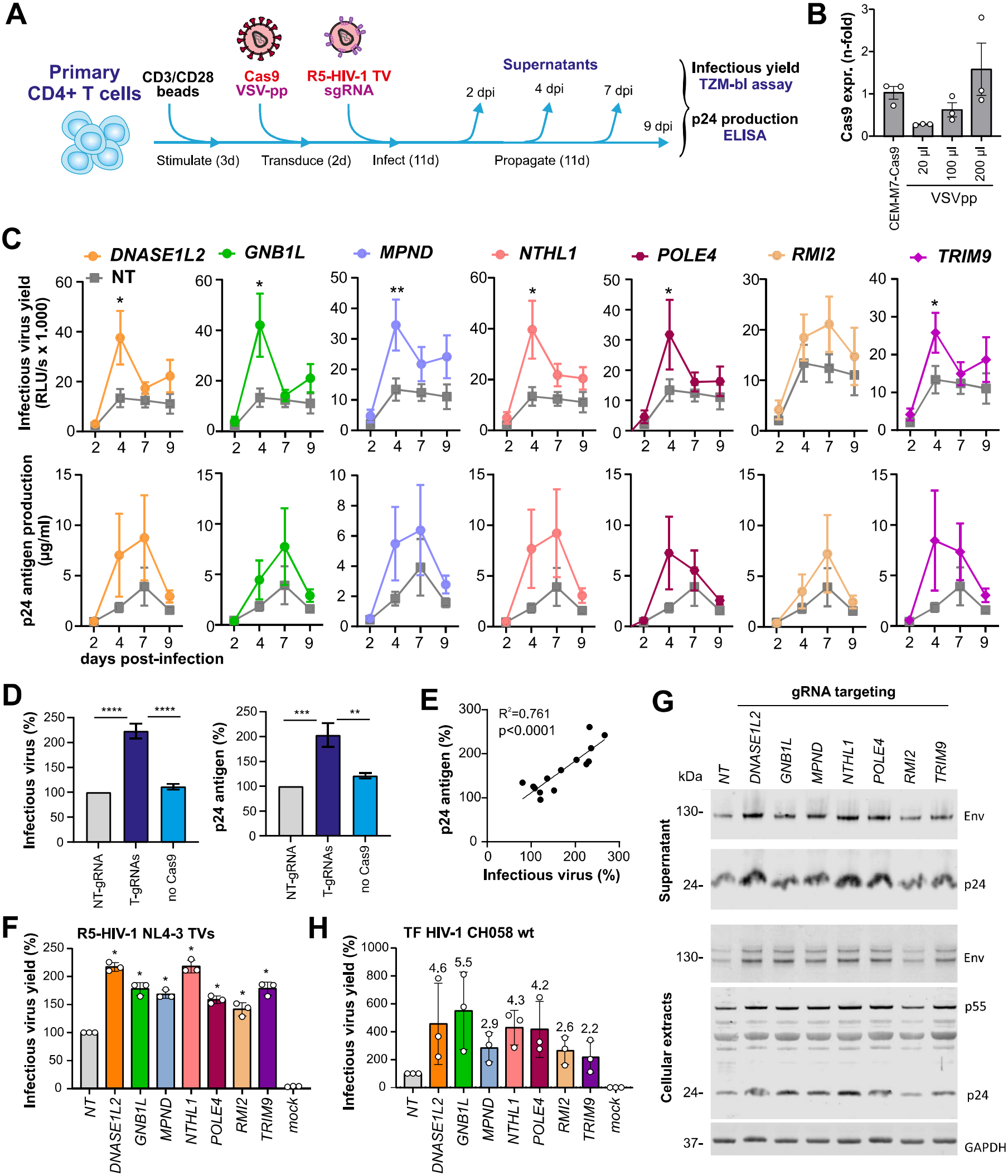
Effect of selected DNA metabolism and repair factors and TRIM9 on HIV-1 replication in primary CD4⁺ T cells. (A) Workflow for Cas9 lentiviral transduction and CCR5-tropic HIV-1 TV infection in CD3/CD28-activated primary CD4⁺ T cells. (B) Cas9 mRNA levels in primary CD4⁺ T cells 2 days post-transduction at the indicated vector doses, normalized to CEM-M7-Cas9 cells (RT-qPCR). (C) Infectious virus yields (top) and p24 antigen levels (bottom) over time in Cas9-expressing primary CD4⁺ T cells infected with CCR5-tropic HIV-1 NL4-3 TV constructs targeting the indicated genes. NT controls are shown in gray. Data are means ± SEM from independent donors. (D) Normalized infectious virus yields (left) and p24 levels (right) in Cas9⁺ (T-gRNAs) versus Cas9⁻ (no Cas9) primary CD4⁺ T cells, relative to NT controls (100%; two-tailed Welch’s t-test, *p < 0.05, **p < 0.01, ***p < 0.001, ****p < 0.0001). (E) Correlation between normalized infectious virus yields and p24 antigen levels. (F) Normalized infectious virus yields at 5 dpi in primary CD4⁺ T cells from three additional donors transduced with the higher Cas9-vector dose and infected with R5-HIV-1 NL4-3 TV constructs (NT = 100%). (G) Representative immunoblot (1 of 3 donors) of HIV-1 Env and Gag in supernatants and lysates of Cas9-expressing primary CD4⁺ T cells at 5 dpi. GAPDH served as loading control. (H) Infectious yields of transmitted/founder HIV-1 CH058 at 5 dpi following CRISPR/Cas9 knockout of the indicated genes in primary CD4⁺ T cells (mean ± SEM, n = 3 donors; NT = 100%). Fold changes are indicated above bars. See also Figure S5.

### Candidate factors suppress HIV-1 transcription and productive infection

Given the roles of several candidates in DNA repair and genome maintenance, we examined whether they affect the levels of proviral integration. Targeting sgRNAs increased the frequency of integrated proviruses 3- to 6-fold at 5 days post-infection in CEM-M7-Cas9 cells, but not in parental CEM-M7 cells (Figure 5A). However, increases in integration were abolished by treatment with the protease inhibitors saquinavir and lopinavir (Figure 5B), indicating that they required secondary rounds of infection. In agreement with post-integration effects, inhibition of integration by raltegravir almost completely prevented sgRNA expression (Figure 5C).

**Figure 5.**
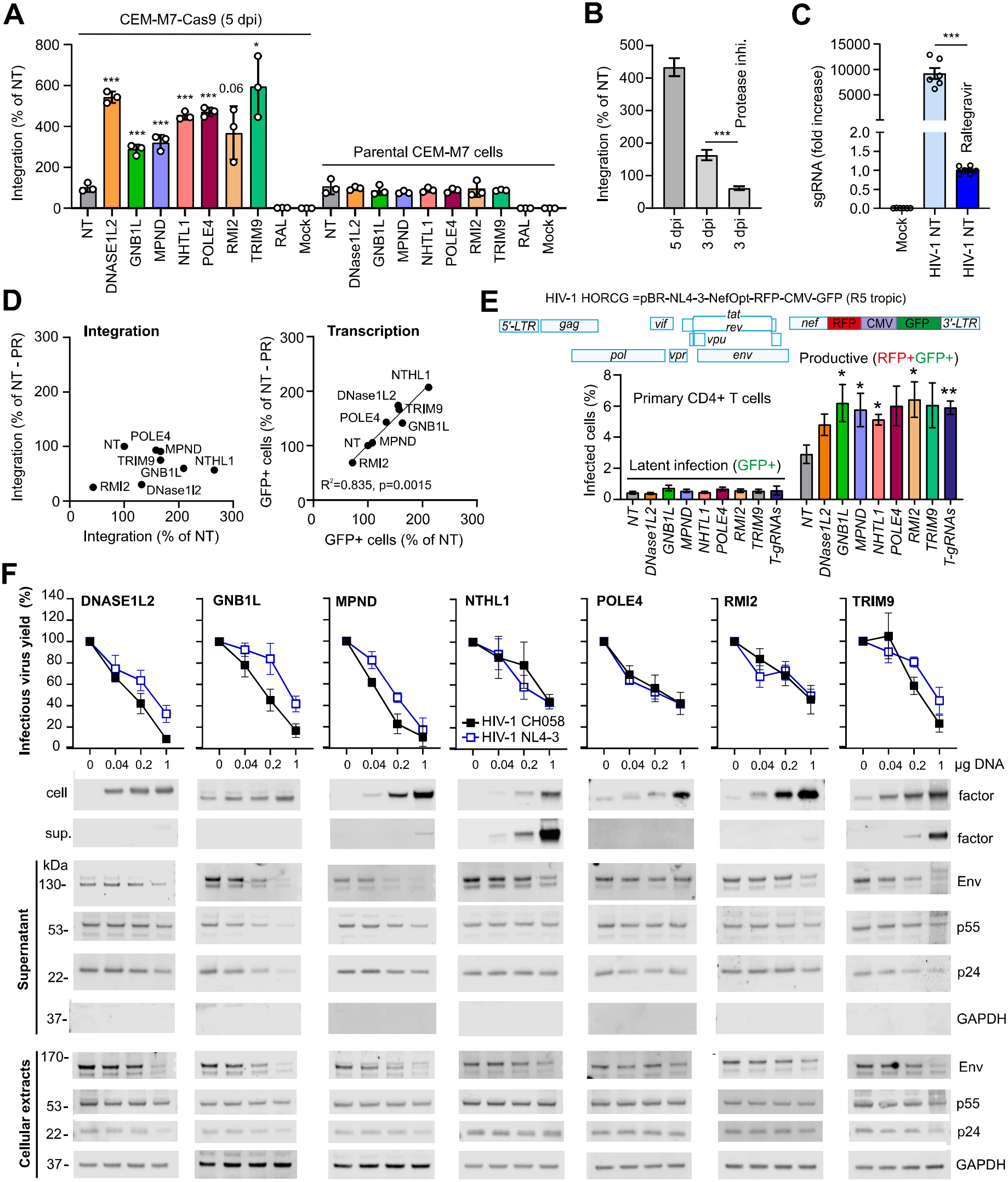
Candidate factors limit HIV-1 transcription and productive infection. **(A)** Integrated HIV-1 DNA at 5 dpi in CEM-M7-Cas9 and parental CEM-M7 cells infected with the indicated HIV-1 TVs, normalized to NT (100%). RAL, raltegravir; mock, uninfected. **(B)** Integrated HIV-1 DNA at 5 dpi without protease inhibitors and at 3 dpi ± protease inhibitors (NT = 100%). **(C)** Relative sgRNA abundance in mock or HIV-1 TV-infected cells ± raltegravir. **(D)** Correlation between measurements without (x-axis) and with (y-axis) protease inhibitors for integrated HIV-1 DNA (left) and GFP⁺ cell frequency (right), normalized to NT (100%). Linear regression, *R*², and *p value* are shown for GFP⁺ cells. **(E)** Top: schematic of the R5-tropic dual-color HIV-1 HORCG reporter (LTR-driven RFP, CMV-driven GFP). Bottom: frequencies of latent (GFP⁺/RFP⁻) and productive (GFP⁺/RFP⁺) infection at 3 dpi in primary CD4⁺ T cells electroporated with Cas9–sgRNA RNPs (mean ± SEM, *n* = 3–6 donors; two-tailed Welch’s *t*-test, *p < 0.05, **p < 0.01). **(F)** Dose-dependent effects of candidate-factor overexpression (0, 0.04, 0.2, or 1 µg plasmid) on infectious yields (top; NT/empty vector = 100%) and viral/cellular protein levels (bottom) in ZAP-deficient HEK293T cells cotransfected with HIV-1 CH058 (filled squares) or NL4-3 (open squares). See also Figure S6.

CEM-M7 cells express eGFP under control of the HIV-1 LTR, allowing quantification of viral transcription activity in infected cells. Targeting most candidate genes increased both the frequency and intensity of eGFP expression (Figure S6A). In contrast to the integration phenotype, the enhancing effects on LTR-driven eGFP expression were retained under protease inhibition (R² = 0.835, p = 0.0015; Figure 5D) and thus did not require secondary rounds of infection. Candidate-gene targeting also increased HIV-1 RNA abundance (Figure S6B). Overexpression of DNASE1L2, GNB1L, MPND, NTHL1 and TRIM9 significantly reduced basal LTR-driven luciferase activity, while only DNASE1L2 achieved this in the presence of Tat (Figure S6C). DNASE1L2 also reduced the activity of other promoters (Figure S6D). However, effects of DNASE1L2 might result from degradation of the transfected plasmid DNA. Knockout of *RMI2* and *POLE4* increased LTR activity and virus production in infected cells (Figures 4F, S6A, and S6B) but overexpression had no inhibitory effect on LTR-driven luciferase activity in transfected HEK293T cells (Figure S6C). Overexpression of DNASE1L2, GNB1L, MPND and NTHL1 reduced GAS- and ISRE-driven reporter activity to roughly 35 to 65% of control, whereas POLE4, RMI2 and TRIM9 left both promoters essentially unchanged. All seven candidates reduced basal NF-κB reporter activity, while after TNF-α stimulation the effects ranged from well below control (DNASE1L2, GNB1L) to above it (POLE4). Altogether, these findings indicate that reduced viral gene expression contributes to restriction of HIV-1 fitness.

To assess the effects on promoter activity in primary cells, we electroporated CD4⁺ T cells with Cas9–sgRNA ribonucleoprotein complexes targeting the seven candidate genes and infected them with the dual-color HIV-1 HORCG construct. This replication-competent virus expresses GFP from a constitutive CMV promoter and RFP from the HIV-1 LTR, distinguishing latent (GFP⁺/RFP⁻) from productive (GFP⁺/RFP⁺) infection (Figure 5E). At 3 days post-infection, targeting each candidate increased the mean frequency of productively infected cells, whereas latent infection remained infrequent (Figure 5E).

Finally, overexpression of all seven candidates dose-dependently reduced infectious yields of both HIV-1 NL4-3 and the TF strain CH058 in HEK293T cells. Immunoblotting revealed factor-dependent effects on viral protein abundance in cellular extracts and supernatants (Figure 5F). NTHL1 and TRIM9 were detectable in the culture supernatants in both virus-producing and control cells, although at lower levels in the latter (Figure 5F and S6E). Taken together, the loss- and gain-of-function experiments identify DNASE1L2, GNB1L, MPND, NTHL1, POLE4, RMI2 and TRIM9 as inhibitors of productive HIV-1 replication and suggest that suppression of viral gene expression contributes to their antiviral activity and in some cases partly depends on proviral integration.

### Diverse zinc-finger proteins restrict HIV-1 replication

Our findings indicated that constitutively expressed DNA metabolism factors restrict HIV-1 fitness at least in part by suppressing viral transcription. Next, we examined factors that might be directly recruited to the LTR to restrict viral replication. We focused on C2H2 zinc-finger proteins (ZNFs), a large and functionally diverse family involved in chromatin organization, transcription, RNA metabolism, DNA repair, and innate immunity^54,55^. Among ZNF genes identified in the screen, *ZNF628* was the top hit (ranks 15/5, LFCs 4.84/4.16 untreated/IFN-β), followed by *ZNF580*, *ZNF837* and *ZNF446* (Figure S7A and Table S11).

All four of these C2H2 ZNFs are encoded on chromosome 19 but differ markedly in size, domain architecture, and known functions (Table S11). ZNF628 is a large, 1,059-aa multi-zinc-finger transcriptional regulator^56,57^, whereas ZNF580 is only 172 aa and has been linked to endothelial and inflammatory responses and inhibition of foamy virus replication^58,59^. ZNF446 and ZNF837 are intermediate-sized C2H2 proteins, with ZNF446 implicated in transcriptional repression and ZNF837 remaining poorly characterized^60^. As negative controls, we included the KRAB-ZNFs ZNF426 and ZNF563, whose gRNAs were lost in our screen. ZNF628 was particularly intriguing because, despite being the strongest ZNF hit, it lacks the KRAB repression domain characteristic of many antiviral ZNFs^61^ and has not previously been implicated in antiviral defense.

All six ZNFs were expressed in CEM-M7-Cas9 cells and in primary CD4⁺ T cells but ZNF628 was not further induced by IFN-α, -β or -γ (Figure S7B and S7C). Analysis of individual R5-HIV-1 TV constructs confirmed that sgRNAs targeting *ZNF628*, *ZNF580, ZNF446*, and *ZNF837* enhance HIV-1 replication and protein expression in a Cas9-dependent manner, while targeting *ZNF426* or *ZNF563* had no enhancing effect (Figures 6A, S7D, and S7E). Importantly, KO of *ZNF628, ZNF580, ZNF446* and *ZNF837* (but not of *ZNF426* and *ZNF563*) also increased HIV-1 replication in Cas9-expressing primary human CD4⁺ T cells (Figure 6B), whereas no enhancement was seen in Cas9⁻ cells (Figure S7F). Thus, despite their marked structural and functional diversity, all four hit C2H2 ZNFs act as endogenous inhibitors of HIV-1 replication in its primary target cells. The *ZNF628*-targeting gRNA increased not only the percentage of HIV-1-infected CEM-M7-Cas9 cells but also the levels of LTR-driven eGFP expression (Figure 6C). Conversely, ZNF628 overexpression efficiently reduced proviral HIV-1 transcription (Figure 6D) and protein expression (Figure S7G), without reducing the metabolic activity of the transfected HEK293T cells (Figure S7H). ZNF628 inhibited primary HIV-1 strains representing clades A–D (Figure 6E).

**Figure 6.**
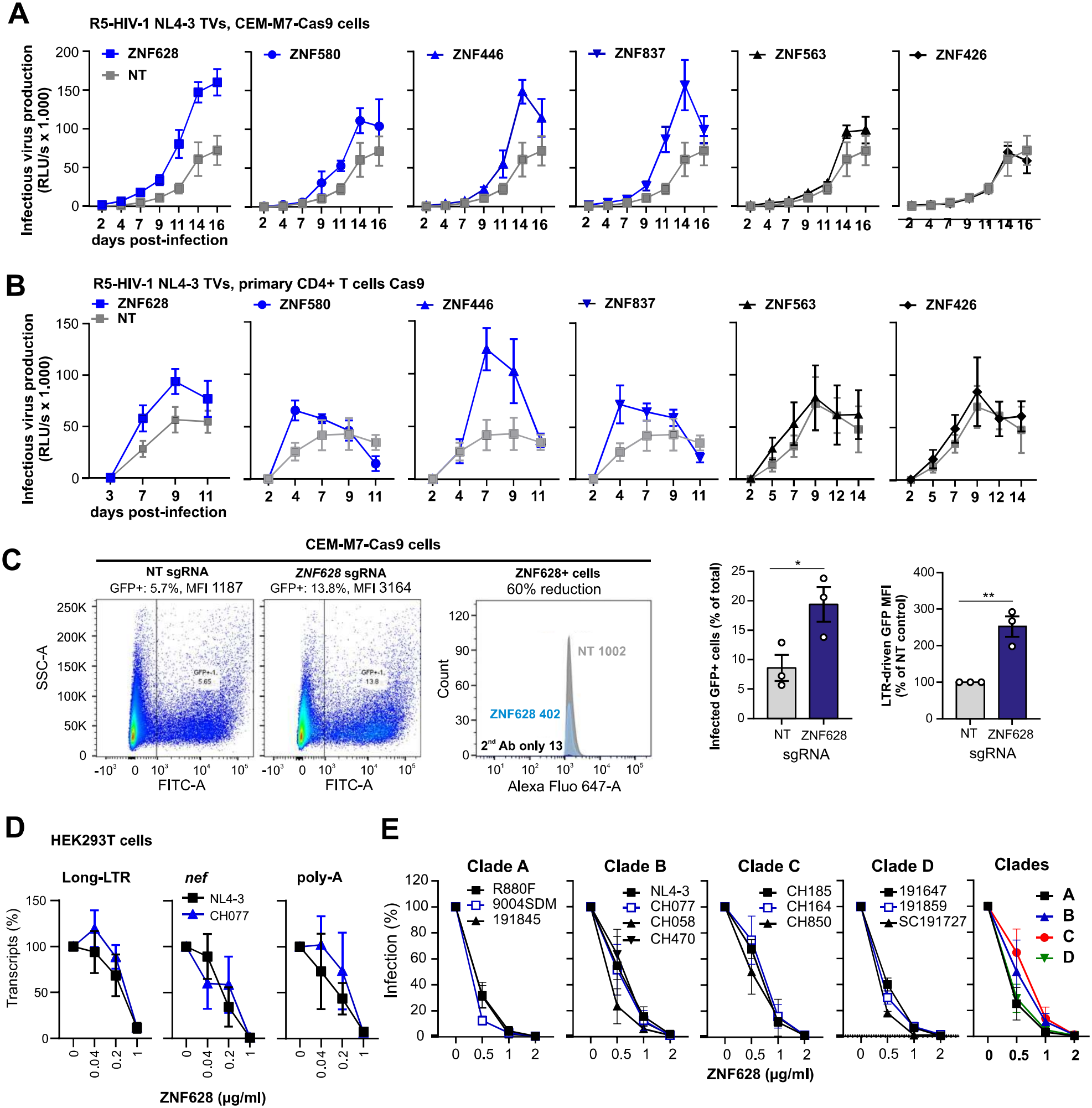
Impact of candidate zinc-finger proteins on HIV-1 replication. **(A)** Infectious virus yields from CEM-M7-Cas9 cells infected with R5-HIV-1 TV constructs targeting the indicated ZNFs (two-way ANOVA, *p < 0.05). **(B)** Infectious virus yields from Cas9-transduced primary CD4⁺ T cells infected with the indicated R5-HIV-1 TV constructs (see Figure 4A). **(C)** CEM-M7-Cas9 cells were infected with the NL4-3 HIV-1 expressing ZNF628 or NT sgRNAs, normalized for p24 levels. Infection, LTR-driven eGFP and ZNF628 expression were measured at 7 dpi by flow cytometry. The left panel shows representative primary data; the right panel results from 3 independent experiments (unpaired two-tailed t-test, *p < 0.05, **p < 0.01). No significant differences were observed in parental CEM-M7 cells. **(D)** Relative HIV-1 RNA levels in HEK293T cells cotransfected with HIV-1 NL4-3 or CH077 and increasing doses of ZNF628 (mean ± SD, *n* = 3; vector control = 100%). **(E)** Effects of ZNF628 overexpression on infectious virus yields across HIV-1 group M clades A–D (mean ± SD, *n* = 3; vector control = 100%), clade summaries on the right. See also Figure S7.

Our screen identified structurally diverse C2H2 zinc-finger proteins as endogenous restrictors of HIV-1 replication. Among these, ZNF628 suppresses proviral transcription and exhibits potent antiviral activity despite lacking a KRAB repression domain.

### ZNF628 is a selective suppressor of HIV-1 transcription

ZNF628 is a large multi-zinc-finger protein containing 16 C2H2 zinc fingers (Figure 7A) that has not previously been implicated in antiviral defense. ZNF628 inhibited LTR activity both in the absence and (more strongly) presence of Tat, and this effect was attenuated in the absence of Sp1-binding sites (Figure 7B). Chromatin immunoprecipitation revealed preferential association of ZNF628 with the HIV-1 LTR (Figure 7C). Suppression of HIV-1 LTR-driven transcription was selective rather than reflecting global transcriptional repression: ZNF628 also reduced NF-κB- and ISRE-dependent transcription but had little effect on CMV, HSV-TK, IFN-β, or EF-1 promoter activity, while GAS and GAPDH promoter activities were enhanced (Figure 7D).

**Figure 7.**
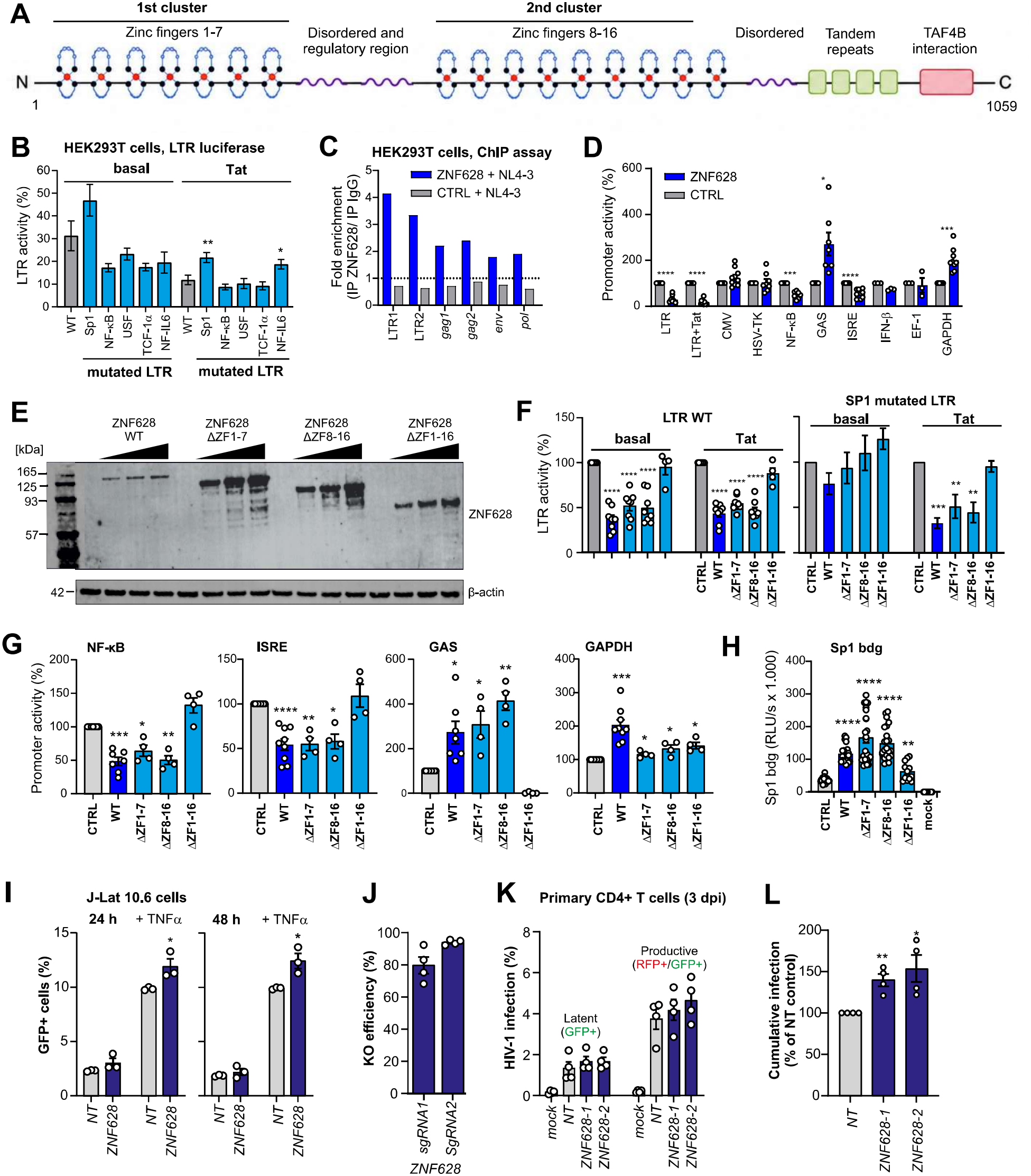
ZNF628 suppresses HIV-1 LTR activity and limits viral gene expression. **(A)** Domain architecture of ZNF628, highlighting C2H2 zinc-finger clusters (1–7 and 8–16), disordered regions, tandem repeats, and the C-terminal TAF4B-binding region. **(B)** Effects of transcription-factor-binding-site mutations on ZNF628-mediated repression of basal and Tat-activated HIV-1 LTR activity (no-ZNF628 control = 100%). WT, wild type. **(C)** ChIP–qPCR enrichment of ZNF628 across HIV-1 genomic regions in HEK293T cells cotransfected with NL4-3 and ZNF628 or vector control, normalized to IgG. **(D)** Effects of ZNF628 on basal/Tat-activated HIV-1 LTR and heterologous viral or cellular luciferase reporters in HEK293T cells (mean ± SEM, *n* = 3; vector control = 100%; unpaired two-tailed *t*-test, *p < 0.05, **p < 0.01, ***p < 0.001, ****p < 0.0001). **(E)** Immunoblot of wild-type ZNF628 and deletion mutants lacking zinc fingers 1–7 (ΔZF1–7), 8–16 (ΔZF8–16) or 1–16 (ΔZF1–16) at increasing plasmid doses, with β-actin loading control. **(F)** Repression of basal and Tat-stimulated wild-type (left) or Sp1-mutated (right) HIV-1 LTR activity by wild-type ZNF628 and deletion mutants (vector control = 100%). **(G, H)** Effects of wild-type ZNF628 and deletion mutants on (G) heterologous viral or cellular luciferase reporters and (H) an Sp1-dependent luciferase reporter in HEK293T cells (RLUs; mock = background). **(I)** Basal and TNF-α-induced HIV-1 reactivation (GFP⁺ cells) in J-Lat 10.6 cells at 24 and 48 h after electroporation with ZNF628-targeting or NT Cas9 RNPs. **(J)** ZNF628 knockout in activated primary CD4⁺ T cells using two targeting sgRNAs or an NT control. (K) Latent (GFP⁺RFP⁻) and productive (GFP⁺RFP⁺) infection frequencies of primary CD4⁺ T cells at 3 dpi with the dual-color HIV-1 HORCG reporter virus. Mock, uninfected. (L) Normalized infection rates as in panel K compared to the NT control (100%). See also Figure S8.

We found that only combined deletion of the N-terminal and central C2H2 zinc-finger clusters of ZNF628 abolished inhibition of LTR, NF-κB and ISRE activity and reversed the stimulatory effect on the GAS promoter (Figures 7E–7G). Unexpectedly, ZNF628 enhanced rather than reduced Sp1-dependent reporter activity, with the effect retained upon deletion of individual zinc-finger clusters (Figure 7H). ZNF628 depletion by electroporation moderately increased TNF-α-induced HIV-1 reactivation in J-Lat cells at 24 and 48 h (Figure 7I). In primary CD4⁺ T cells, ZNF628 knockout by 68% to 95% (Figures 7J and S8A) moderately increased both latent and productive infection (Figure 7K). On average, knockout of ZNF628 increased total HIV-1 infection by about 50% in activated primary human T cells (Figure 7L and S8B). Altogether, these findings identify ZNF628 as an intrinsic inhibitor of HIV-1 that preferentially associates with the viral LTR and suppresses viral transcription without causing global transcriptional repression.

## DISCUSSION

Here, we used replication-competent HIV-1 “*Traitor Viruses*” encoding a genome-wide sgRNA library to identify cellular constraints on viral fitness at endogenous levels. Our findings indicate that after proviral integration pandemic HIV-1 group M strains are constrained by host-dependency and cell-state regulators rather than classical antiviral effectors. These factors control diverse cellular processes that determine permissiveness to viral replication, including DNA metabolism, chromatin regulation, transcription, signaling, proliferation, and survival. Among these, factors involved in DNA damage responses and repair, as well as ubiquitination and transcriptional regulation, were validated as inhibitors of productive HIV-1 infection in primary CD4⁺ T cells. Thus, replication-competent virus-guided screens reveal cellular constraints on viral fitness that could be exploited for therapeutic or curative interventions.

We typically observed two- to fivefold increases in viral replication. This is smaller than effects usually obtained in overexpression systems, but was measured at endogenous expression levels and in direct competition. Expressed as a daily rate, the top enriched sgRNAs conferred a growth advantage of ∼0.16 day⁻¹, shifting population composition roughly 7-fold over 12 days and about 25-fold over 20 days. The competition assays show this directly: viruses carrying targeting sgRNAs progressively outgrew otherwise isogenic controls, in the presence and absence of exogenous IFN-β (Figure 3B). The consequences of such differences at the population level are illustrated by SARS-CoV-2 lineage B.1.1.7, which spread with a growth-rate advantage of 0.104 day⁻¹ (95% CI 0.100 to 0.108): first detected in September 2020, it accounted for ∼95% of infections in England by March 2021^62^. While viral replication in cell culture and between-host transmission cannot be directly compared, this illustrates that advantages of the magnitude we observed are decisive in competition.

At first glance, the lack of well-established HIV-1 restriction factors among the top hits may seem surprising. However, there are several plausible explanations for this. First, the TV screen only detects factors acting after proviral integration, since sgRNAs are expressed from the integrated provirus. Factors acting at entry, uncoating or reverse transcription such as TRIM5α, SAMHD1 and MX2 are therefore invisible. Second, some factors are poorly expressed; SERINC5, for example, was about 50-fold lower in CEM-M7 than in primary CD4⁺ T cells. Third, this is consistent with the extensive adaptation of pandemic HIV-1 to humans. To our knowledge, none of the major HIV-1 restriction factors was discovered through its ability to inhibit wild-type HIV-1 at endogenous levels. Instead, they were identified by overexpression^63^, deletion of accessory genes^64–67^, restriction of non-adapted SIVs^68–70^, or CRISPRa^71^. Accordingly, SERINC5 scored only in the absence of Nef in our previous targeted screen^26^. Thus, previous approaches revealed antiviral activities that wild-type HIV-1 can largely evade or counteract^72,73^. In contrast, the present screen identifies cellular factors and mechanisms that still restrict replication-competent pandemic HIV-1 group M at endogenous levels.

Our findings agree with previous evidence that host-dependency and cell-state regulators impose constraints on HIV-1 that are more difficult to escape because they are intrinsically linked to cellular functions the virus must exploit^6,74^. In addition, it is conceivable that the most effective innate defense factors against HIV-1 will act early before proviral integration makes infection irreversible^10^. Some of the major factors acting after integration, APOBEC3 proteins, BST-2 and SERINC5, are neutralized by dedicated antagonists: Vif, Vpu and Nef. What remains are cellular features governing viral replication fitness. Our post-integration screen explores this remaining adaptive space by allowing HIV-1 to benefit from the loss of individual cellular constraints without requiring the virus itself to evolve the corresponding countermeasure. The predominance of host-dependency and cell-state regulators suggests that HIV-1 fitness is strongly shaped by its ability to function within the physiological constraints of its host cells.

Among the numerous hits, we prioritized factors involved in DNA metabolism and chromatin regulation. DNA-binding transcription factors, their binding partners, and DNA repair and metabolism genes formed almost non-overlapping sets (Figure 2G), indicating that distinct annotation groups converge on a similar outcome. Disrupting *RMI2, NTHL1, DNASE1L2, GNB1L, MPND, POLE4* or *TRIM9* increased integrated HIV-1 DNA 3- to 6-fold during spreading infection. However, this effect was abolished when secondary infection was blocked, whereas enhanced LTR activity persisted for most of these genes (Figures 5A-D). These factors thus restrict proviral transcription rather than integration. All seven increased productive HIV-1 infection at endogenous levels in primary CD4⁺ T cells (Figures 4C–4G and 5E).

Diverse mechanisms may contribute to the observed effects on HIV-1 fitness. GNB1L, MPND, NTHL1 and TRIM9 also suppressed LTR activity when overexpressed, whereas RMI2 and POLE4 did not (Figure S6C). The latter is consistent with mechanisms requiring an integrated, chromatinized template: POLE3–POLE4 is a histone H3–H4 chaperone at the replication fork^50,75^ and the BLM–TOP3A–RMI1–RMI2 complex controls DNA topology^43^. GNB1L and MPND may act through ATM-dependent, ubiquitin-mediated silencing of chromatin in cis to DNA damage^76^, NTHL1 through excision of oxidized pyrimidines from the GC-rich LTR^44^, and TRIM9 by restraining NF-κB^52^. GNB1L is required for ATM and ATR biogenesis, and both kinases have documented roles at post-integration steps, including Rev-dependent export of unspliced HIV-1 RNA and LTR transcription^77,78^. The direction of the phenotype reported here is opposite to that expected if GNB1L acted solely by supporting ATM, so the relevant step remains to be defined. MPND is barely detectable in resting CD4⁺ T cells but induced upon activation (Figure S5A), so some constraints may be imposed only once the cell becomes permissive. DNASE1L2 reduced several promoter constructs when overexpressed and probably degrades transfected DNA. In this case, the knockout data are more informative and suggest that DNASE1L2 restricts HIV-1 in primary T cells. However, the underlying mechanisms remain to be determined.

ZNF628 (ZEC) provides a more defined example of transcriptional restriction. Zinc-finger proteins (ZNFs) constitute a large and diverse family of transcriptional regulators, and several divergent C2H2 ZNFs emerged as hits in our screen. KRAB-containing ZNFs are well known for silencing endogenous retroviruses and other transposable elements through recruitment of repressive chromatin machinery. Intriguingly, the strongest ZNF hit, ZNF628, lacks a KRAB domain and has not previously been implicated in antiviral defense. Loss- and gain-of-function analyses demonstrate that ZNF628 suppresses viral transcription and replication across diverse

HIV-1 strains. ZNF628 did not broadly suppress transcription but preferentially inhibited the HIV-1 LTR and selected immune-responsive promoters. ZNF628 therefore represents a previously unrecognized, constitutively expressed and selective repressor of HIV-1 transcription. Altogether, several functionally unrelated classes of hits converge on the control of proviral transcription, identifying the HIV-1 LTR as a recurrent point of cellular restriction. This repeated and mechanistically independent targeting of LTR-driven transcription highlights proviral gene expression as a central cellular checkpoint on HIV-1 replication, with implications for the establishment and reversal of latency.

In summary, our findings challenge the prevailing view that dedicated antiviral factors constitute the major remaining constraints on pandemic HIV-1. Rather than dedicated, IFN-inducible antiviral effectors, host-dependency and cell-state regulators emerge as the predominant endogenous constraints on wild-type HIV-1 at least after proviral integration. This is consistent with the extensive adaptation of pandemic HIV-1 to human antiviral defenses and with the positive association between IFN responses and viral loads in infected individuals^79,80^. By providing HIV-1 with the means to eliminate remaining cellular barriers, TV screening also probes its potential adaptive space and may reveal constraints that future viral evolution could overcome. Conversely, mechanisms that remain restrictive despite extensive adaptation may represent particularly durable antiviral vulnerabilities that could be exploited to strengthen control of HIV-1.

## LIMITATIONS OF THE STUDY

The present screen has some limitations. Genome-wide selection was performed with CXCR4-tropic HIV-1 NL4-3 in a transformed T-cell line, and restriction landscapes may differ among viral strains, cellular states and tissues. However, all eleven candidates selected for functional follow-up were confirmed using CCR5-tropic HIV-1 in primary CD4⁺ T cells. By design, and complementary to previous screens, the TV approach specifically detects factors acting after proviral integration. Enrichment not only reflects viral fitness but also sgRNA activity: guides with higher G+C content are more efficient. In addition, guides targeting repeat-rich paralogous clusters, such as keratin-associated genes, may be enriched through multi-site cutting or cis-acting effects on regulatory elements independently of gene function. Classification of hits as restriction, host-dependency or cell-state regulators is annotation-based and provisional. Only a subset of the numerous candidates has been further characterized, and analyses of HIV-1 TV constructs in further Cas9-expressing cell types, ex vivo systems, organoids or animal models offer many avenues for dissecting these virus-host interactions.

## Supporting information

Eight supplemeantal Figures

## Acknowledgements

We thank Dré van der Merwe, Johannes Lang, Magdalena Weiß, Regina Burger, Kerstin Regensburger, Jana-Romana Fischer, Birgit Ott, Daniela Krnavek and Martha Meyer for technical assistance. We dedicate this work to the memory of Helmut Blum, whose critical contributions to the deep sequencing analysis were invaluable. This study was supported by the DFG (VO2829/2-1 and KI 548/21-1) and an ERC Advanced grant (Traitor-Viruses) to F.K.

## Author contributions

M.V. and A.C.B. performed most experiments with support from G.G., A.L., C.P.B., Q.X., C.P., S.N., D.C., A.D. and Ma.B. F.K., C. v. L. and K.M.J.S. conceived the study and planned experiments. S.K. and A.G. performed the deep-sequencing analyses and G.G. performed most bioinformatic analyses. G.P. and Mo.B. generated and provided the dual-color HIV-1 construct and D.K. the EF-1 promoter construct. F.K. wrote the initial draft of the manuscript. All authors reviewed and approved the manuscript.

## SUPPLEMENTAL FIGURES

**Figure S1. Integrity, representation, and reproducibility of the HIV-1 TV library, related to Figure 1. (A)** Schematic of the HIV-1 NL4-3 proviral construct carrying an sgRNA cassette in place of *nef* and BamHI/NotI restriction analysis of eight independent plasmid preparations (expected fragment: 1,722 bp). M, size marker. (B) Number of genes represented by 1–4 sgRNAs in the proviral plasmid library and HEK293T-derived virus stock. (C) Distributions of sgRNA read counts in the plasmid library and virus stock. (D) Library diversity across the passage. Gini coefficient, effective diversity (exponential Shannon index, as a percentage of the 77,441 library sgRNAs), share of reads in the top 1% of sgRNAs, and proportion of sgRNAs with zero reads, for the proviral input and at 5, 10, 15 and 20 dpi without and with IFN-β. Because raw sequencing depth differed between samples (1.2 × 10⁶ to 5.0 × 10⁷ reads), all samples were randomly subsampled to 1.21 × 10⁶ reads before calculation. Lines connect means of three independent infections; small symbols are individual infections. Dashed line, diversity corresponding to one sgRNA per screened gene (19,113 of 77,441). (E) Left: gene-level log₂ fold-changes at 20 dpi in untreated CEM-M7-Cas9 cells for core-essential genes (*n* = 661; median = −0.37, *p =* 0.053), established HIV-1 dependency factors (*n* = 112; median = −0.52, *p =* 0.049), and remaining genes (*n* = 18,353; median = −0.23; one-sided Mann–Whitney *U* test; 13 nucleoporins overlap between sets; clipped to −4 to 2.5). Right: log₂ fold-changes for representative dependency factors relative to the background median (dashed line). (F) Inter-replicate standard deviation across infections 1 and 3 for sgRNAs classified in infection 2 as enriched (LFC ≥ 1, *n* = 27,608; median SD = 0.49) or depleted (LFC ≤ −1, *n* = 28,743; median SD = 1.78; *p <* 10⁻³⁰⁰, one-sided Mann–Whitney *U* test; clipped to 0 to 6). (G) Correlation of gene-level mean sgRNA log₂ fold-changes between independent infections at 20 dpi without (left) or with (right) IFN-β.

**Figure S2.** Basal gene expression and transcriptional responses to IFN-β and HIV-1 in CEM-M7 and primary CD4⁺ T cells, related to Figure 1. (A) Heatmap of ISG and restriction factor expression in CEM-M7-Cas9 cells (untreated, IFN-β-treated, or HIV-1-infected) and primary CD4⁺ T cells (± IFN-β), with canonical strongly inducible ISGs shown in the lower block. (B) Correlation of mean variance-stabilized gene expression between CEM-M7 and primary CD4⁺ T cells (Pearson’s *R* and *p value* shown; dashed line, identity). (C) Comparison of IFN-β-induced log₂ fold-changes between CEM-M7 and primary CD4⁺ T cells, highlighting genes induced only in CD4⁺ T cells (n = 220), in both cell types (n = 68), or only in CEM-M7 (n = 7). (D) Volcano plot of differential expression between uninfected and HIV-1 NL4-3-infected CEM-M7 cells (DESeq2; adjusted *p <* 0.05 and |LFC| > 1: 1,538 upregulated, 775 downregulated). (E) Selected genes co-induced by HIV-1 infection and IFN-β in CEM-M7 cells (dot size, LFC; color, −log₁₀ adjusted *p value*). (F) Comparison of gene induction (LFC) by HIV-1 infection versus IFN-β treatment in CEM-M7 cells, highlighting IFN-β-induced (*n* = 29, red) and HIV-1-induced (*n* = 11, black circles) genes.

**Figure S3. Cell-state category representation and representative candidate profiles, related to Figure 2. (A)** Observed-to-expected ratios (with exact Poisson 95% CIs) for eight GO terms covering T-cell proliferation, activation, cell cycle, and apoptosis among enriched and depleted hits at stringent (|LFC| > 2, left) or relaxed (|LFC| > 1, right; *n* = 4,564 enriched, *n* = 6,669 depleted) thresholds. **(B)** Gene-level log₂ fold-changes (± IFN-β) and brief functional annotations for selected candidates grouped across representative cellular pathways.

**Figure S4. Working model and validation of candidate restriction factors in CEM-M7-Cas9 cells, related to Figure 3. (A)** Working model proposing that loss of DNA-repair/metabolism factors yields a permissive proviral chromatin template that increases activating transcription-factor recruitment at the HIV-1 LTR. Top hits per module are listed with paired LFCs (untreated/ + IFN-β); validated candidates are in bold. **(B)** Time-course enrichment (fold over input) of four individual sgRNAs (1–4) and an NT control for each candidate in untreated (top) and IFN-β-treated (bottom) CEM-M7-Cas9 cells. **(C)** Ranked within-gene-centered enrichment slope across validated guides, annotated by G+C content. (**D**) Infectious virus yields in NL4-3 infected CEM-M7-Cas9 cells transiently transfected with expression constructs for the indicated proteins or an empty control vector (CTRL=100%; N=3, two-tailed Welch’s t-test, *p < 0.05) **(E)** Transcript abundance (TPM) of candidate genes in CEM-M7-Cas9 cells (untreated, + IFN-β, or HIV-1-infected) and primary CD4⁺ T cells (± IFN-β). **(F)** Immunoblot of endogenous candidate proteins and Cas9 in CEM-M7-Cas9 versus parental CEM-M7 cells, with GAPDH loading control. **(G)** Knockout validation in CEM-M7-Cas9 cells infected with HIV-1 TVs (50 ng p24) at 5 dpi, showing target protein levels normalized to GAPDH (% below lanes).

**Figure S5. Expression of candidate factors and Cas9 in primary CD4⁺ T cells, related to Figure 4. (A)** Immunoblot of candidate proteins in unstimulated primary CD4⁺ T cells or cells activated for 3 days with PHA or CD3/CD28 beads (GAPDH and β-actin loading controls). **(B)** Immunoblot of candidate proteins in activated primary CD4⁺ T cells treated for 3 days with IFN-α, IFN-β, IFN-γ, or left untreated (NT). **(C)** Cas9 immunoblots of input lysates (top) and anti-Cas9 immunoprecipitates (IP, bottom) from activated primary CD4⁺ T cells 2 days after Cas9 lentiviral transduction (Cas9⁺) versus Mock, with GAPDH controls. **(D)** Infectious virus yields (top) and p24 levels (bottom) in Cas9⁻ activated primary CD4⁺ T cells infected with R5-HIV-1 TV constructs (mean ± SEM, *n* = 6 donors).

**Figure S6. Effects of candidate factors on HIV-1 reporter expression, LTR activity, and viral RNA abundance, related to Figure 5. (A)** Percentage of GFP⁺ cells (left) and GFP mean fluorescence intensity (MFI, right) in CEM-M7-Cas9 cells infected with the indicated HIV-1 TVs relative to NT controls (dotted lines; mean ± SEM, *n* = 4–5; unpaired *t*-test, *p < 0.05, **p < 0.01). (B) Relative HIV-1 RNA abundance (long LTR and poly(A) transcripts) in CEM-M7-Cas9 cells infected with the indicated HIV-1 TVs, normalized to NT controls (mean ± SEM; two-tailed Welch’s t-test, *p < 0.05, **p < 0.01). (C) Effect of candidate overexpression on HIV-1 LTR-driven transcription. HEK293T cells were cotransfected with expression vectors for the indicated candidates or an empty-vector control (CTRL), an HIV-1 LTR firefly luciferase reporter and, where indicated, a Tat expression vector. Cells were treated with DMSO or trichostatin A and luciferase activity was measured 2 dpi. Left, basal LTR activity; right, LTR activity in the presence of Tat. **(D)** HEK293T cells were cotransfected with the same expression vectors and firefly luciferase reporters under the control of the GAS, ISRE or NF-κB promoter. NF-κB cultures were left untreated or stimulated with TNF-α. Activities are expressed relative to CTRL (100%). **(E)** Release of TRIM9 and NTHL1 into the culture supernatant. HEK293T cells were cotransfected with the HIV-1 NL4-3 proviral construct or a control plasmid (CTRL) and increasing amounts of TRIM9 (left) or NTHL1 (right) expression vector. Supernatants were analysed by immunoblot for the indicated proteins. *p < 0.05, **p < 0.01, ***p < 0.001, ****p < 0.0001 versus CTRL within each treatment group.

**Figure S7. Expression and functional characterization of ZNF628 and other zinc-finger proteins, related to Figure 6. (A)** MAGeCK gene rankings (−log₁₀ MAGeCK score) over days post-infection, highlighting selected ZNFs and ZAP. **(B)** Transcript abundance (TPM) of the indicated *ZNF* genes in untreated and IFN-β-treated CEM-M7-Cas9 cells (*n* = 3) and primary CD4⁺ T cells (*n* = 4 donors). **(C)** Immunoblot of endogenous ZNF628 in CEM-M7-Cas9 cells and primary CD4⁺ T cells (*n* = 3 donors) treated with IFN-α, IFN-β, or IFN-γ (β-actin loading control). **(D)** p24 antigen and infectious virus in the supernatant of CEM-M7-Cas9 cells infected with R5-HIV-1 TV constructs containing *ZNF628* or NT gRNA. **(E)** Infectious virus yields in parental Cas9⁻ CEM-M7 cells infected with ZNF-targeting or NT HIV-1 TVs (two-way ANOVA, *p < 0.05). **(F)** Infectious virus yields (top) and supernatant p24 levels (bottom) in Cas9⁻ primary CD4⁺ T cells infected with R5-HIV-1 TV constructs (*n* = 4 donors). **(G)** Immunoblot of HIV-1 Env, Gag p55, and p24 in supernatants (SN) and lysates of HEK293T cells cotransfected with HIV-1 NL4-3 or CH077 and increasing ZNF628 plasmid doses (β-actin loading control). **(H)** Cell viability (ATP-based metabolic activity) in HEK293T cells transfected with increasing ZNF628 plasmid doses, normalized to vector control (100%).

**Figure S8. Validation of ZNF628 editing and effects on HIV-1 reporter expression and promoter activity, related to Figure 7. (A)** Representative TIDE decomposition of ZNF628 indel frequencies 4 days after Cas9 RNP nucleofection. **(B)** Representative flow-cytometry plots of activated primary CD4⁺ T cells nucleofected with ZNF628-targeting or NT Cas9 RNPs and infected with the dual-color HORCG reporter at 3 dpi, distinguishing latent (GFP⁺RFP⁻) and productive (GFP⁺RFP⁺) infection.

## SUPPLEMENTAL INFORMATION

**Table S1.** Genome-wide HIV-1 TV CRISPR screen in untreated CEM-M7-Cas9 cells at 20 dpi, related to Figure 1.

**Table S2.** Genome-wide HIV-1 TV CRISPR screen in IFN-β-treated CEM-M7-Cas9 cells at 20 dpi, related to Figure 1.

**Table S3.** Genome-wide HIV-1 TV CRISPR screen at 5, 10 and 15 dpi with and without IFN-β, related to Figure 1.

**Table S4.** Genes enriched more than 8-fold under both conditions at 20 dpi, related to Figure 1.

**Table S5.** Genes changing the sign of their gene-level log₂ fold change between conditions, related to Figure S2.

**Table S6.** Genes induced by IFN-β in CEM-M7 cells and primary CD4⁺ T cells, and their response to HIV-1 infection, related to Figure S2.

**Table S7.** Functional classification of the 200 highest-ranked genes per condition, related to Figure 2.

**Table S8.** Gene Ontology over-representation analysis of enriched hits, related to Figure 2.

**Table S9.** Position of transcription-regulatory GO categories in the ranked screen, related to Figure 2.

**Table S10.** MAGeCK rankings for selected DNA metabolism and repair genes, related to Figures 2 and 3.

**Table S11.** Zinc-finger candidate genes: rankings and protein annotation, related to Figure 6.

## STAR METHODS RESOURCE AVAILABILITY

### Lead contact

Further information and requests for resources and reagents should be directed to and will be fulfilled by the lead contact, Frank Kirchhoff.

### Materials availability

All unique reagents generated in this study are listed in the Key Resources Table and available from the lead contact.

### Data and code availability

Raw and processed next-generation sequencing and RNA-seq data have been deposited at NCBI’s Gene Expression Omnibus (GEO) under accession number GSE319058 and are publicly available as of the date of publication.

This paper does not report original standalone software code; all bioinformatic analyses were performed using standard packages (MAGeCK v0.5.9.2, clusterProfiler v4.18.4, Cytoscape v3.10.4, R v4.1.1, and ggplot2 v3.3.5) as detailed in the Method Details. Any additional information required to reanalyze the data reported in this paper is available from the lead contact upon request.

## EXPERIMENTAL MODEL AND STUDY PARTICIPANT DETAILS

### Human primary cells

Peripheral blood mononuclear cells (PBMCs) were isolated from anonymized healthy adult human blood donors at the Ulm University Medical Center. Because donors were fully anonymized prior to sample receipt, information regarding donor sex and exact age is unavailable. The use of human PBMCs was approved by the Ethics Committee of the Ulm University Medical Center, and all donors provided written informed consent. Primary CD4⁺ T cells were negatively isolated using the RosetteSep Human CD4⁺ T Cell Enrichment Cocktail and cultured at 37°C in 5% CO₂ in RPMI-1640 supplemented with 10% heat-inactivated FCS, 2 mM L-glutamine, 100 µg/mL streptomycin, 100 U/mL penicillin, and 10 ng/mL IL-2.

### Cell lines

HEK293T (human embryonic kidney; female; ATCC), TZM-bl (HeLa-derived reporter line from a 30-year-old female; NIH AIDS Reagent Program), ZAP-KO HEK293T (Takata et al., 2017) and J-Lat 10.6 (Jurkat-derived; male) cells were maintained at 37°C in 5% CO₂ in DMEM supplemented with 10% heat-inactivated FCS, 2 mM L-glutamine, 100 µg/mL streptomycin, and 100 U/mL penicillin. CEM-M7 (human T-lymphoblastoid; female), as well as their Cas9-expressing derivatives, were cultured in supplemented RPMI-1640. ZAP-KO HEK293T cells have been previously described.^81^ Cell lines were authenticated by the suppliers and routinely monitored for mycoplasma contamination.

## METHOD DETAILS

### Generation of the genome-wide HIV-1 sgRNA library

The well-validated, genome-wide human Brunello knockout library, containing four optimized sgRNAs per gene^29^, was inserted by customized DNA synthesis (Twist Bioscience) into a derivative of the HIV-1 NL4-3 molecular clone engineered for improved genetic stability and sgRNA expression, as described previously^26^. To generate sufficient plasmid DNA while maintaining library complexity, the synthesized library was amplified by bacterial electroporation. A total of ten independent electroporations were performed, and each transformation was plated onto three 15-cm LB agar plates. Following bacterial growth, colonies from all plates were harvested by scraping and pooled for plasmid maxi preparation. Library representation was assessed by estimating the total number of transformants. Briefly, an aliquot of the pooled bacterial suspension was serially diluted and plated on LB agar plates. Colony counts were used together with the dilution factor and total suspension volume to calculate the total number of transformants. Approximately 1×10^9^ bacterial colonies were obtained, corresponding to an average representation of ∼1×10^4^ colonies per sgRNA, thereby ensuring robust preservation of library complexity during plasmid amplification.

### Library integrity, sgRNA representation and passaging

Eight independent maxi preparations of the HIV-1 NL4-3 sgRNA library plasmid were digested with *BamHI* and *NotI* and resolved on an agarose gel to confirm release of the expected 1,722 bp sgRNA-cassette fragment. Representation of the library in the proviral plasmid pool and in the HEK293T-derived virus stock was determined from the sgRNA read counts obtained as described under Next-generation sequencing, and is reported as the number of genes covered by one to four sgRNAs and as the distribution of normalized read counts. CEM-M7-Cas9 cultures were maintained at ∼2 × 10⁸ cells per condition to minimize population bottlenecks and superinfection. Every 2–3 days, the proportion of GFP+ cells was determined by FACS. Subsequently, uninfected cells were added to reset the frequency of infected cells to 1%, as previously described^26^.

### Activation of primary CD4⁺ T cells

Isolated primary CD4⁺ T cells were activated for 3 days with Dynabeads Human Activator CD3/CD28 (Gibco #11132D), or with phytohaemagglutinin (PHA), in RPMI-1640 supplemented with 10% heat-inactivated FCS, 2 mM L-glutamine, 100 µg/ml streptomycin, 100 U/ml penicillin and 10 ng/ml IL-2 (Miltenyi Biotec #130-097-745). Beads were removed before transduction or infection. Unstimulated control cells were cultured in parallel in the same medium.

### Stimulation with type I and II interferons

One million CEM-M7 cells were seeded in 1 ml RPMI 1640 in 12-well plates. Cells were stimulated with IFN-α (500 U/ml, R&D systems 11100-1), IFN-β (500 U/ml, R&D systems 8499-IF-010) or IFN-γ (200 U/ml, R&D systems 285-IF-100). 24 h post-stimulation whole cell lysates were generated.

### Interferon treatment of primary CD4⁺ T cells

Activated primary CD4⁺ T cells were treated for 1 day with IFN-α (500 U/ml, R&D Systems #11100-1), IFN-β ([500 U/ml], R&D Systems #8499-IF-010) or IFN-γ (200 U/ml, R&D Systems #285-IF-100), or left untreated, before harvesting for immunoblotting or RNA isolation.

### Generation of cell lines constitutively expressing Cas9

To generate lentiviral backbones constitutively expressing Cas9, the ORF of Cas9 (humanized *S. pyogenes* Cas9 sequence) was fused to a nuclear localization signal and cloned behind a CMV promoter flanked by 3’LTR and 5’LTR sequences derived from HIV-1. Third generation lentiviral particles were produced by complementing the backbone in HEK293T cells with VSV-G, HIV-1 Gag/Pol and HIV-1 Rev expression vectors. CD4⁺ T-cell lines (CEM-M7 and SupT1 CCR5 high) were transduced with the lentiviruses using spinoculation. 72h post transduction the cells were selected using 10µg/ml of Blasticidin. After the cells recovered for one-week, single cells were sorted in 96 well plates. Three weeks post-sorting, single clone colonies were harvested and screened for Cas9 expression via Western blot analysis.

### Production of viral stocks

To generate virus stocks, HEK293T cells were seeded into 6 well plates, 1M cells per well. Next day 5 µg of proviral vector was mixed with 13 µl TransIT-LT1 and 250 µl Opti-MEM, incubated for 20 min. Afterward mix was dropped onto the seeded cells. 24 h later medium was changed and virus stocks were harvested the day after.

### Flow Cytometry

To monitor infection during the replication kinetic, flow cytometry was used to quantify the infected cells. For CEM-M7 Cas9 kinetics, ∼400,000 cells were harvested, washed once with PBS and stained for 15min at RT in the dark with eBioscience Fixable viability dye 780 (ThermoFisher Scientific, 1:1000 in PBS). Cells were washed twice with PBS and fixed in 2% PFA for 30 min at 4°C. Cells were acquired with BD FACSCanto II Flow Cytometer (BD Biosciences). Infected cells were identified as GFP+ events after gating on single, viable lymphocytes, with gates set on mock-infected controls; where indicated, the GFP mean fluorescence intensity (MFI) was determined within the GFP+ gate. For the dual-color HORCG reporter, latently and productively infected cells were defined as GFP+RFP- and GFP+RFP+ populations, respectively.

### Viral infectivity

To determine infectious virus yield, 10,000 TZM-bl reporter cells/well were seeded in 96-well plates and infected with cell culture supernatants in triplicates on the following day. Three days post-infection, cells were lysed and *β-galactosidase* reporter gene expression was determined using the X-GalScreen Kit (Applied Biosystems #T1027) according to the manufacturer’s instructions with an Orion microplate luminometer (Berthold).

### p24 antigen ELISA

HIV-1 p24 amounts in cell culture supernatants were determined using an in-house ELISA. Briefly, 96-well MaxiSorp microplates (Sigma) were coated with 0.5 mg/ml anti-HIV-1 p24 (EXBIO #11-CM006-BULK) and incubated in a wet chamber at RT overnight. The plates were then washed 3 times with PBS-T (PBS and 0.05% Tween 20) and incubated with blocking solution (PBS and 10% (v/v) FCS) for 2 hours at 37°C. After washing, the plates were loaded with 100 μL serial dilution of HIV-1 p24 protein (Abcam #ab43037) as standard and dilutions of virus supernatants lysed with 1% (v/v) Triton X-100 and incubated overnight in a wet chamber at RT. After washing unbound capsid, 100 μl/well polyclonal rabbit antiserum against p24 antigen (Eurogentec, 1:1,000 in PBS-T with 10% (v/v) FCS) was added for 1 hour at 37°C. After washing, 100 μL of goat anti-rabbit HRP-coupled antibody (Dianova #111-035-008, 1:2,000) was loaded on the plates and incubated for one hour at 37°C. Finally, the plates were washed and 100 μL SureBlue TMB 1-Component Microwell Peroxidase Substrate (Medac #52-00-04) was added. After 20 min shaking at 450 rpm and RT, the reaction was stopped with 0.5 M H_2_SO_4_ (100 μl/well). The OD was determined by comparing with a standard curve and measured at 450 nm and 650 nm with the Thermo Max microplate reader (Molecular devices).

### Viral RNA preparation for sequencing

Viral RNA levels were determined in supernatants collected from HIV-1 infected cells at 5, 10, 15 and 20 days post-infection. Total RNA was isolated using the Viral RNA Mini Kit (Qiagen) according to the manufacturer’s instructions. cDNA reactions were performed according to the manufacturer’s instructions of the PrimeScript™ RT Reagent Kit (Takara) using primers specifically targeting the U6 and scaffold region (forward primer 5’-CCGACTCGGTGCCACTTTTT-3’, reverse primer 5’-CGTGACGTAGAAAGTAATAATTTCTTGGG-3’). cDNA reactions were purified using the Monarch PCR Purification Kit (NEB #T1030L) and eluted in 10µl elution buffer. The sgRNA cassette was amplified using the NEBNext® High-Fidelity 2X PCR Master Mix (NEB) and primers including Illumina adaptors and 8nt barcodes to allow Next Generation Sequencing analysis. PCR reactions were purified using the Monarch PCR Purification Kit (NEB # T1030L) and eluted in 10µl elution buffer.

### Next-generation sequencing

NGS was performed using the Illumina NextSeq2000 platform with 60 base-pair paired-end runs. Raw reads were demultiplexed, trimmed, groomed according to quality and aligned to the custom library sequences using the MAGeCK algorithm suite on the Galaxy platform. Individual read counts were determined and median-normalized to normalize for the effect of library sizes and read count distributions. Individual sgRNAs targeting the same gene are summarized, and a variance model calculated using a negative binomial model to statistically assess the difference between control (input) and the conditions (different days). Targets are ranked by MAGeCK according to their *p*-value via a modified robust ranking aggregation (RRA) algorithm (α-RRA) to identify enriched genes. Overrepresented sgRNA sequences compared to the input control represent viruses that have an sgRNA targeting a gene that restricts viral replication. Volcano plots were generated using R version 4.1.1 and ggplot2 version 3.3.5.

### Gene set enrichment and pathway analyses

Overrepresentation analyses (ORA) and gene set enrichment analyses (GSEA) of Gene Ontology (GO) cellular components, molecular functions, and biological processes were performed using clusterProfiler v4.18.4. ORA was conducted with the enrichGO function on significantly enriched hits, defined as genes with log2 fold change > 1 and p-value < 0.05 from the MAGeCK test at 20 days post-infection. p-values for ORA were adjusted using the Benjamini–Hochberg method, gene set size thresholds were set to 50-1000 genes, input genes were provided as gene symbols, and all genes targeted in the screen were used as the background universe. GSEA was performed using the gseGO function, with all screened genes ranked according to their MAGeCK scores at 20 days post-infection, and using the same GO categories, p-value adjustment method, and gene set size thresholds as in the ORA. A network map of GO biological processes involved in DNA metabolism and the DNA damage response was generated using Cytoscape v3.10.4. Gene sets were obtained from MSigDB, and genes with log2 fold change > 1 and p-value < 0.05 from the MAGeCK test at 20 days post-infection were included in the network. As internal controls, sgRNAs targeting core-essential genes (ribosomal, proteasomal, spliceosomal, polymerase and DNA-replication/cell-cycle families) and curated HIV-1 dependency factors were assessed for depletion using gene-level signed log2 fold-changes and MAGeCK negative-selection statistics (score, FDR and rank) at 20 days post-infection; their fold-change distributions were compared with all other genes by a one-sided Mann-Whitney U test. To reduce false positives arising from non-specific sgRNAs, candidate hits were additionally filtered for guide specificity: for each gene the four Brunello protospacers were screened against all other library target sequences by a mismatch-tolerant search (up to three mismatches, weighted for the PAM-proximal seed), and genes for which at least two of the four guides also targeted a paralogous gene (for example KRTAP5-10, LILRA1 and FAHD2B) were considered likely off-target artifacts and excluded from downstream analyses.

### Rank-position analysis of GO categories

Gene-level log₂FC values from the MAGeCK gene summary of the X4 GWL 20 dpi untreated screen were used to rank all genes in descending order, after removal of the Non-Targeting control pseudo-gene and 331 genes failing paralog-specificity filtering (*n* = 18,781). GO molecular function gene sets were taken from org.Hs.eg.db 3.18.0 (org.Hs.egGO2ALLEGS, ancestor-propagated) with GO.db 3.18.0 under R 4.3.3, mapped to gene symbols and restricted to genes present in the ranked list. The ranked list was divided into ten equal bins; for each bin and category, membership was compared with the expectation *n*·*K*/*N* by the hypergeometric test (one-sided in the observed direction, reported two-sided), with exact Clopper-Pearson 95% confidence intervals. Distributions of gene-level log₂FC were compared by two-sided Mann-Whitney test. *p values* are nominal over the four overlapping categories shown; five of the 40 bins also pass Bonferroni correction (0.05/40).

### Candidate thresholds and statistical considerations

Candidate restriction hits were defined as genes reaching MAGeCK positive-selection p < 0.05 with a gene-level log₂ fold change > 1 supported by at least two independent sgRNAs and not excluded by the guide-specificity filter. For the functional-category analysis, the 200 highest-ranked genes with positive log₂ fold changes were used as a display set. Candidates were not selected by false-discovery rate. With four sgRNAs per gene, and given the variation in guide cutting efficiency (only 666 of 19,113 genes had all four guides scoring in the positive direction, and 2,844 had three), the gene-level p value attainable by any single gene is bounded; the smallest value across the day-20 screen was 7.8 × 10⁻⁷, with 7 genes below 10⁻⁴. Benjamini-Hochberg correction across 19,113 genes therefore retained one gene (ZBED3) at FDR < 0.1 without IFN-β and two (ZBED3 and CXCL1) with IFN-β, none of which was among the eleven factors subsequently confirmed in primary CD4⁺ T cells. The α-RRA gene statistic moreover scores the rank of a gene’s four guides within a single sgRNA list and does not incorporate agreement between independent infections or conditions, which was high in these screens (Figures 1F, 1G, S1F, and S1G). Candidates were therefore ranked by effect size together with concordance among independent sgRNAs.

### Candidate selection and functional annotation

For each condition, genes in the MAGeCK day-20 gene summary were ordered by positive-selection rank and the 200 highest-ranked with a positive gene-level log₂ fold change were taken as candidate hits. The non-targeting control pseudo-gene (1,000 sgRNAs) was excluded, leaving 19,112 genes; it ranked 11,888 (untreated) and 12,002 (IFN-β) and so fell well outside both sets. Gene Ontology Biological Process annotations were taken from the UniProt-GOA human GAF (generated 2026-12-02, GO release 2026-11-30) with the ontology from go-basic.obo (data-version releases/2026-07-26). Only aspect P was used and annotations carrying a NOT qualifier were discarded, giving 180,513 annotation lines; 11 GO identifiers present in the GAF were absent from this ontology release and were dropped. Each gene was expanded to its full ancestor set, raising the mean from 6.9 direct to 50.3 propagated terms per gene, so that annotation to any descendant of a category root counts for that category. Categories were defined by explicit GO identifiers rather than by keyword matching on term labels: antiviral and innate immune defense (GO:0051607, GO:0045087, GO:0035455, GO:0035456); gene expression and genome maintenance (GO:0006260, GO:0006281, GO:0006325, GO:0006351, GO:0006355, GO:0006396, GO:0006405, GO:0006412); protein and membrane homeostasis (GO:0016192, GO:0006629, GO:0006457, GO:0030163, GO:0006914); cell fate, proliferation and adhesion (GO:0007049, GO:0008219, GO:0030154, GO:0001775, GO:0008283, GO:0007155, GO:0016477). No root term is an ancestor or descendant of a root in another category, so the categories do not nest; they are not mutually exclusive and a gene reaching roots of two categories is reported in both. Broader roots such as signal transduction (GO:0007165) or metabolic process (GO:0008152) were not used because each nests across categories. Screen symbols were matched to GOA symbols directly (15,820) or through the GAF synonym field (976); 14 ambiguous synonyms and 2,302 genes without biological-process annotation were left unassigned. The grouping of GO roots into these four processes is specific to this study and is not a standard GO slim.

### RNA sequencing and differential expression analysis

Total RNA was isolated from CEM-M7-Cas9 cells that were left untreated, treated with IFN-β or infected with HIV-1 NL4-3 (n = 3), and from activated primary CD4⁺ T cells cultured with or without IFN-β (n = 4 donors), using the RNeasy Plus Mini Kit (Qiagen #74134) according to the manufacturer’s instructions. For each sample, 1000 ng of total RNA was used to prepare stranded RNA sequencing libraries with the sparQ RNA-Seq HMR Kit, in combination with sparQ PureMag Beads and sparQ UDI Adapters (QuantaBio), according to the manufacturer’s instructions. Libraries were sequenced on an Illumina NextSeq 2000 platform using a 2 x 60 bp paired-end configuration. Raw sequencing data were processed using the Galaxy platform. Reads were aligned to the human reference genome (GRCh38) using STAR (v2.7.11b) with the GENCODE v49 gene annotation. Gene-level read counts were obtained using featureCounts (v2.0.3). Alignment and read assignment statistics were assessed using SAMtools (v1.13) and featureCounts, respectively. Downstream analyses were performed using DESeq2 (v1.52.0), including size factor estimation for library normalization and differential expression analysis using paired experimental designs to account for variability between biological replicates or donors. Genes were considered differentially expressed at a Benjamini-Hochberg-adj. p<0.05 and log2 fold change >1. Variance-stabilizing transformation (DESeq2 vst) was applied before correlation analyses and heatmap visualization, and relative transcript abundance was reported as transcripts per million (TPM).

### Replication of HIV-1 NL4-3 sgRNA constructs

CEM-M7-Cas9⁺ or Cas9⁻ cells were infected with 1ng of p24 of NL4-3 HIV-1 sgRNA viruses targeting *RMI2, NTHL1, DNASE1L2, GNB1L, MPND, POLE4, TRIM9, ZNF628, ZNF580, ZNF446, ZNF837, ZNF563, ZNF426* or containing a non-targeting sequence (NT). Infectious virus yield and ELISA p24 was performed on the supernatants taken on the indicated days post-infection.

### Competition in CEM-M7 cells and sgRNA-specific SYBR Green qPCR

CEM-M7-Cas9⁺ cells were infected with 1 ng of p24 of a mix of NL4-3 HIV-1 sgRNA viruses targeting TRIM9, POLE4, NTHL1, DNASE1L2, GNB1L, MPND, RMI2 or containing the non-targeting (NT) control sequence. Throughout the 15 days, uninfected CEM-M7-Cas9⁺ cells were added to the culture in order to keep infection levels at 2%. On days 2, 4, 7, 9 and 11 (untreated cultures) or 4, 7, 10 and 15 (IFN-β-treated cultures) post-infection, supernatants were taken, RNA was isolated and cDNA was synthesized. To determine the enrichment of each sgRNA virus relative to the NT control over the time course, SYBR Green qRT-PCR was performed following the manufacturer’s protocol (Applied Biosystems #A25741) with a forward primer binding to the U6 region and reverse primers binding specifically within each gRNA sequence or the NT sequence. Samples were normalized to the input mix of viruses and NT at day 4 was set to 1.

### Quantification of integrated proviral HIV-1 DNA

CEM-M7-Cas9 or parental CEM-M7 cells were infected with the indicated HIV-1 TV constructs. Where indicated, the integrase inhibitor raltegravir (200 nM) was added before and after infection to define the background of unintegrated viral DNA, and protease inhibitors (lopinavir, 2 µM; saquinavir, 5 µM) were included to allow only one round of infection. At 3 and 5 days-post-infection, genomic DNA was isolated using QIAamp DNA mini Kit (Qiagen, #51306) and integrated proviral DNA was quantified by Alu-Gag PCR following with LTR nested qPCR as described^82^ using the primers and probes listed in the Key Resources Table. Signals were normalized to Actin gene and are expressed relative to non-targeting (NT) controls, set to 100%. Mock-infected and raltegravir-treated samples served as background controls. Relative sgRNA abundance in the same samples was determined as described under Competition in CEM-M7 cells and sgRNA-specific SYBR Green qPCR.

### Supernatants and whole cell lysates

To determine expression of cellular and viral proteins, cells were washed in PBS and subsequently lysed in Western blot lysis buffer (150 mM NaCl, 50 mM HEPES, 5mM EDTA, 0.1% NP40, 500 μM Na_3_VO_4_, 500 μM NaF, pH 7.5) or immunoprecipitation assay (RIPA) buffer (50 mM Tris-HCl; pH 7.4, 150 mM NaCl, 1% (v/v) NP-40, 0.5% (w/v) deoxycholic acid (DOC), 0.1% (w/v) SDS) supplemented with protease inhibitor (Roche, 1:500). After 5 min of incubation on ice, samples were centrifuged (4°C, 20 min, 14,000 rpm) to remove cell debris. The supernatant was transferred to a fresh tube, the protein concentration was measured with Pierce BCA Protein Assay Kit (Thermofisher) and adjusted using Western blot lysis buffer. Supernatants were centrifuged on top of a 20% sucrose layer at 21,000 g for 2 h. The viral pellet was then lysed in Western blot lysis buffer with 4x Protein Sample Loading Buffer (LICOR) supplemented with 10% β-mercaptoethanol (Sigma Aldrich) and heated at 95°C for 5 min.

### SDS-PAGE and Immunoblotting

Western blotting was performed as previously described^83^. In brief, whole cell lysates were mixed with 4x Protein Sample Loading Buffer (LI-COR, at a final dilution of 1x) supplemented with 4% β-mercaptoethanol (Sigma Aldrich), heated at 95°C for 5 min, separated on NuPAGE 4–12% Bis-Tris Gels (Invitrogen) for 90 minutes at 100 V and blotted onto Immobilon-FL PVDF membranes (Merck Millipore). The transfer was performed at a constant voltage of 100 V for 60 minutes using wet transfer system. For larger proteins (Cas9), transfer was performed at a constant Amperage 0.4 A for 2 hours using a wet transfer system. After the transfer, the membrane was blocked in 1 % Casein in PBS (Thermo Scientific). Proteins were stained using primary antibodies against GNB1L (Novus Biologicals, #NBP3-04678, 1:500), MPND (Proteintech, #24420-1-AP, 1:500), NTHL1 (Abcam, # ab191413, 1:500), POLE4 (GeneTex, #GTX64960, 1:200), RMI2 (Novus Biologicals, #NBP1-89962, 1:500), TRIM9 (Proteintech,# 10786-1-AP, 1:100), ZNF628 (Invitrogen, #PA5-69718), Cas9 (Proteintech, #26758-1-AP, 1:100), GAPDH (BioLegend #607902, 1:1000), β-actin (Proteintech, #66009-1-Ig), HIV-1 p24 (Abcam #6604667, 1:1000), HIV-1 Env (NIH AIDS Reagents program #ARP-12559, 1:1000) and Infrared Dye labelled secondary antibodies (IRDye® 680RD Goat anti-Rabbit IgG (H + L), LI-COR #926-68071, 1:10,000; IRDye® 800CW Goat anti-Mouse IgG (H + L), LI-COR #926-32210, 1:10,000; IRDye® 800CW Goat anti-Rabbit IgG (H + L), LI-COR #926-32211, 1:10,000; IRDye 800CW Goat anti-Rat IgG (H + L), LI-COR #925-32219, 1:10,000; IRDye 680RD Goat anti-Rat IgG (H + L), LI-COR #926-68071, 1:10,000). Band intensities were quantified using Image Studio (LI-COR).

### VSV-G-Cas9-pseudo-typed particles

To generate VSV-G-pseudo-typed Cas9, HEK293T cells were transiently transfected using the calcium-phosphate precipitation method as previously described54. Briefly 5µg of pBOB-Cas9 and 1µg of expression plasmids for VSV-G was mixed with 13 μl 2 M CaCl2 and filled up with water to 100 μl. Afterwards, 100 μl of 2 x HBS was added dropwise to this mixture, which was mixed by pipetting and added dropwise to the cells seeded in 6 well plates. Medium was refreshed the day later and viral particles were harvested 2d post transfection.

### Transduction and infection of primary CD4⁺ T cells

CD4⁺ T cells were transduced with VSV-Cas9 lentivirus or left untreated. Cells were cultivated for 2 d and subsequently infected with HIV-NL4-3 constructs encoding targeting or non-targeting sgRNAs. Cell culture supernatants were collected for measurements of infectious virus and p24 antigen production at various time points post-infection.

### Immunoprecipitation of Cas9

Activated primary CD4⁺ T cells were lysed in Transmembrane lysis Buffer 2 days after Cas9 lentiviral transduction, or left untransduced (Mock). Lysates were cleared by centrifugation and incubated with Pierce Protein A/G Magnetic beads (Thermo Scientific, #88802) for 4h at 4°C. Beforehand, beads were pre-incubated overnight with Cas9 antibody (Proteintech #26758-1-AP, 2 µg of antibody per 500 ug protein lysate). Afterwards beads-antibody-Cas9 complexes were washed 10 times with transmembrane lysis buffer and bound proteins were eluted in 4x Protein Sample Loading Buffer (LI-COR #928-40004) supplemented with β-mercaptoethanol, heated at 95°C for 5 min and analysed by immunoblotting alongside the corresponding input lysates.

### Quantification of Cas9 mRNA in primary CD4⁺ T cells

Two days after transduction with the Cas9 lentivirus at the indicated vector doses, total RNA was isolated from primary CD4⁺ T cells using the RNeasy Plus Mini Kit (Qiagen #74134). Cas9 transcript levels were determined by RT-qPCR and TaqMan Fast Virus 1-Step Master Mix (Thermo Fisher #4444434), normalized to GAPDH (Thermo Fisher #4310884E) and expressed relative to CEM-M7-Cas9 cells, set to 100%.

### Over expression of hit factors in HEK293T cells

HEK293T or HEK293T ZAP KO cells (in Figure 5F) were seeded at 135,000 cells per 24 well in 500 µl of DMEM medium. The following day, cells were transfected with TransIT-LT1 LT1 (Mirus, #MIR2304) according to the manufacturer’s protocol, with increasing amounts of expression plasmids (0.04, 0.2 and 1 µg) or an empty control vector together with 0.5 µg of proviral construct. Cells and culture supernatants were collected one day later for immunoblotting and β-galactosidase assays.

### Overexpression of hit factors in CEM-M7 Cas9 Cells

CEM-M7-Cas9 cells were electroporated with 2 µg of expression plasmids per 5M cells using Mirus electroporation solution (Ingenio electroporation solution, MIR50114) and Lonza 2b electroporating machine, program O17. Cells were resuspended in fresh medium and cultivated for an additional 2d. Afterwards cells were counted and 1M cells per condition were infected by spinoculation with HIV-1 NL4-3 (5ul). Infected cells were washed and cultivated for an additional 3d when supernatants were harvested for TZM-bl infection assay.

### Generation of a replication-competent dual-color HIV-1 construct

The pBR-NL4-3-Nefopt-RFP-cmv-GFP construct (HORCG), an HIV-1 vector expressing RFP under the control of the LTR and GFP under the CMV promoter, was generated based on pBR-NL4-3-Nef-IRES-eGFP^84^. First, DNA fragment 1, containing the CMV promoter with MluI and EcoRI restriction sites at both ends (see below), was cloned into the MluI–NcoI site of pBR-NL4-3-Nef-IRES-eGFP together with DNA fragment 2, a spacer sequence (see below) carrying EcoRI and NcoI restriction sites at both ends, to generate pBR-NL4-3-Nef-cmv-GFP. Second, the synthesized DNA fragment 3, containing HIV-Nefopt (see below), was cloned into the BlpI–MluI site of pBR-NL4-3-Nef-cmv-GFP to produce pBR-NL4-3-Nefopt-cmv-GFP. Finally, synthesized DNA fragments 4 and 5, containing the RFP gene (see below), were cloned into the XhoI–MluI site of pBR-NL4-3-Nefopt-cmv-GFP, resulting in the final construct pBR-NL4-3-Nefopt-RFP-cmv-GFP.

### DNA fragment 1 containing the cmv promoter

ACGCGTATTGCATTACTAGTTATTAATAGTAATCAATTACGGGGTCATTAGTTCATAGCCCATATATGGAGTTCCGCGTTACATAACTTACGGTAAATGGCCCGCCTGGCTGACCGCCCAACGACCCCCGCCCATTGACGTCAATAATGACGTATGTTCCCATAGTAACGCCAATAGGGACTTTCCATTGACGTCAATGGGTGGAGTATTTACGGTAAACTGCCCACTTGGCAGTACATCAAGTGTATCATATGCCAAGTCCGCCCCCTATTGACGTCAATGACGGTAAATGGCCCGCCTGGCATTATGCCCAGTACATGACCTTACGGGACTTTCCTACTTGGCAGTACATCTACGTATTAGTCATCGCTATTACCATGGTGATGCGGTTTTGGCAGTACACCAATGGGCGTGGATAGCGGTTTGACTCACGGGGATTTCCAAGTCTCCACCCCATTGACGTCAATGGGAGTTTGTTTTGGCACCAAAATCAACGGGACTTTCCAAAATGTCGTAATAACCCCGCCCCGTTGACGCAAATGGGCGGTAGGCGTGTACGGTGGGAGGTCTATATAAGCAGAGCTCGTTTAGTGAACCGTCAGAATTGTTTTTATTTTTAATTTTCTTTCAAATACTTCCATCGAATTC

### DNA fragment 2 containing spacer

AATTCGTACGCCTTACGCCGCCACCATG

### DNA fragment 3 containing HIVNefopt

GCTGAGCCAGCAGCAGATGGGGTGGGAGCAGTATCTCGAGACCTAGAAAAACATGGAGCAATCACAAGTAGCAATACAGCAGCTAACAATGCTGCTTGTGCCTGGCTAGAAGCACAAGAGGAGGAAGAGGTGGGTTTTCCAGTCACACCTCAGGTACCTTTAAGACCAATGACTTACAAGGCAGCTGTAGATCTGAGCCATTTCCTGAAGGAGAAGGGAGGCCTTGAGGGCCTGATTCACAGCCAGCGGCGCCAAGACATCCTTGACTTGTGGATTTACCATACACAGGGGTACTTCCCCGACTGGCAGAACTATACACCAGGACCCGGAGTGAGATACCCCCTGACCTTCGGATGGTGTTACAAACTGGTTCCAGTGGAGCCTGATAAGGTCGAAGAGGCAAACAAAGGCGAGAATACATCTTTGCTGCATCCTGTGTCACTGCACGGGATGGACGACCCTGAGCGGGAGGTGCTTGAGTGGAGGTTCGACTCTCGACTGGCCTTTCACCACGTAGCAAGGGAGCTGCACCCTGAGTATTTTAAAAATTGTTGAACGCGT

### DNA fragment 4 containing RFP gene

CTCGAGACCTAGAAAAACATGGAGCAATCACAAGTAGCAATACAGCAGCTAACAATGCTGCTTGTGCCTGGCTAGAA GCACAAGAGGAGGAAGAGGTGGGTTTTCCAGTCACACCTCAGGTACCTTTAAGACCAATGACTTACAAGGCAGCTGT AGATCTGAGCCATTTCCTGAAGGAGAAGGGAGGCCTTGAGGGCCTGATTCACAGCCAGCGGCGCCAAGACATCCTTG ACTTGTGGATTTACCATACACAGGGGTACTTCCCCGACTGGCAGAACTATACACCAGGACCCGGAGTGAGATACCCC CTGACCTTCGGATGGTGTTACAAACTGGTTCCAGTGGAGCCTGATAAGGTCGAAGAGGCAAACAAAGGCGAGAATAC ATCTTTGCTGCATCCTGTGTCACTGCACGGGATGGACGACCCTGAGCGGGAGGTGCTTGAGTGGAGGTTCGACTCTC GACTGGCCTTTCACCACGTAGCAAGGGAGCTGCACCCTGAGTATTTTAAAAATTGTAGCGAGCTGATCAAGGAGAAC ATGC

### DNA fragment 5 containing RFP gene

ACATGCACATGAAGCTGTACATGGAGGGCACCGTGAACAACCACCACTTCAAGTGCACATCCGAGGGCGAAGGCAAGCCCTACGAGGGCACCCAGACCATGAAGATCAAGGTGGTCGAGGGCGGCCCTCTCCCCTTCGCCTTCGACATCCTGGCTACCAGCTTCATGTACGGCAGCAAAGCCTTCATCAACCACACCCAGGGCATCCCCGACTTCTTTAAGCAGTCCTTCCCTGAGGGCTTCACATGGGAGAGAATCACCACATACGAAGACGGGGGCGTGCTGACCGCTACCCAGGACACCAGCTTCCAGAACGGCTGCATCATCTACAACGTCAAGATCAACGGGGTGAACTTCCCATCCAACGGCCCTGTGATGCAGAAGAAAACACGCGGCTGGGAGGCCAACACCGAGATGCTGTACCCCGCTGACGGCGGCCTGAGAGGCCACAGCCAGATGGCCCTGAAGCTCGTGGGCGGGGGCTACCTGCACTGCTCCTTCAAGACCACATACAGATCCAAGAAACCCGCTAAGAACCTCAAGATGCCCGGCTTCCACTTCGTGGACCACAGACTGGAAAGAATCAAGGAGGCCGACAAAGAGACCTACGTCGAGCAGCACGAGATGGCTGTGGCCAAGTACTGCGACCTCCCTAGCAAACTGGGGCACAGATAACGCGT

### Cas9-sgRNA ribonucleoprotein electroporation

1 × 10^6^ primary CD4 + T cells (stimulated) or 1 × 10^6^ CEM-M7-Cas9 cells were transfected with the HiFi Cas9 Nuclease V3 (IDT)/gRNA complex (80 pmol/300 pmol) (Lonza) using a target-specific sgRNAs or NT control using the Amaxa 4D-Nucleofector Human Activated T Cell P3 Lonza Kit (Lonza #V4XP-3032), pulse code EO115. 1 x 10^6^ J-Lat 10.6 cells were transfected with the HiFi Cas9 Nuclease V3 (IDT)/gRNA complex (80pmol/300pmol) (Lonza) using specific sgRNAs or NT control, using the Amaxa SE Cell Line 4D-Nucleofector® X Kit (Lonza, Cat#V4XC-1032), pulse code CL-120.

### Determination of editing efficiency by TIDE

Four days after RNP electroporation, genomic DNA was extracted using the QIAamp DNA Mini Kit (Qiagen, Cat#51306) according to the manufacturer’s instructions. The region flanking each target site was amplified with specific forward and reverse primers (Biomers). PCR products were purified using the Monarch® Spin PCR & DNA Cleanup Kit (NEB, Cat# T1130L). Editing efficiencies were quantified through the Tracking of Indels by DEcomposition software (https://apps.datacurators.nl/tide/) from Sanger sequencing chromatograms by comparing the NT control and the KO samples around the CRISPR/Cas9 cut site. As previously reported^85^, TIDE first aligns the sgRNA sequence to the NT control sequence to determine the position of the expected Cas9 break site. Next, the signal intensities (A/T/C/G peak heights) from the KO sample are compared to the NT control sample, and any mixed/shifted peaks downstream of the cut site in the decomposition window are interpreted as aberrant nucleotides or indels. Subsequently, the TIDE software decomposes the composite sequence trace into its individual components and models the KO sequence as a mixture of control sequence and sequences with different indel sizes (−1 bp, −2 bp, +1 bp, etc.), and estimates the relative abundance of each indel (insertion and deletion) size in the total sequencing signal. The software provides the R2 value as a goodness-of-fit measure of the combination of the indels model, and calculates the statistical significance (p value) of detection for each indel by a two-tailed t-test of the variance–covariance matrix of the standard errors. The total KO efficiency is then calculated as the sum of the frequencies of all the significant indels in the decomposition.

### HIV-1 reactivation in J-Lat 10.6 cells

J-Lat 10.6 cells (NIH AIDS Reagent Program #ARP-9849), which carry a transcriptionally silent HIV-1 provirus encoding GFP, were electroporated with ZNF628-targeting or non-targeting Cas9 RNPs as described above. Four days after electroporation, cells were reactivated with 1ng/ml TNF-α (Sigma-Aldrich #H8916) or left untreated. At 24 and 48 h post reactivation the frequency of GFP+ cells was determined by flow cytometry.

### qRT-PCR

Viral transcript levels were determined in HEK293T cells cotransfected with proviral constructs of NL4-3 or CH077 and increasing doses of expression construct for ZNF628. 40 h post-transfection cells were washed with PBS and lysed in RLT Plus buffer containing 1% β-mercaptoethanol. Total RNA was isolated using the RNeasy Plus Mini Kit (QIAGEN) according to the manufacturer’s instructions. Residual genomic DNA was removed from the RNA preparations using the DNA-free™ DNA Removal Kit (ThermoFisher). qRT-PCR was performed according to the manufacturer’s instructions using TaqMan Fast Virus 1-Step Master Mix (Thermo Fisher, Cat# 4444434) and an OneStepPlus Real-Time PCR System (96-well format, fast mode). Viral primers and probes were designed to measure R-U5/Gag mRNA as indicator of proximal elongation, Nef mRNA as indicator of transcription that has proceeded almost to the 3’LTR and U3-polyA mRNA as indicator for completed transcription. GAPDH primer probe (ThermoFisher Scientific, 4310859) was used as an internal control for normalization.

### Quantification of HIV-1 transcripts in infected cells

At 5 days post-infection, total RNA was isolated from CEM-M7-Cas9 cells infected with the indicated HIV-1 TV constructs using the RNeasy Plus Mini Kit (Qiagen #74134). Long LTR and U3-poly(A) HIV-1 transcripts were quantified by RT-qPCR using the primer and probe sets listed in the Key Resources Table and TaqMan Fast Virus 1-Step Master Mix (Thermo Fisher #4444434), normalized to GAPDH and expressed relative to non-targeting (NT) controls.

### Generation of mutant ZNF628 expression constructs

Mutant ZNF628 expression constructs were generated using the Q5 Site-Directed Mutagenesis Kit (NEB, E0554S) according to the manufacturer’s instructions. From the ZNF628 WT expression construct, either zinc fingers 1-7, zinc fingers 8-16 or both were deleted using primers flanking the region to be deleted. All constructs were sequenced to verify their integrity. Protein expression of the generated constructs upon transfection was verified by western blot.

### Promoter Activity

To determine the effect of ZNF628 and other factors on the activity of different promoters, 40,000 HEK293T cells/well were seeded in poly-L-lysine-coated 96-well plates and transfected in triplicates using the calcium-phosphate transfection method. Cells were cotransfected with firefly luciferase reporter constructs and expression constructs for candidate factors or a vector control. In some cases, expression constructs for HIV-1 NL4-3 Tat were cotransfected to activate the LTR promoter. 24h after transfection, NF-κB and IFN-β promoter constructs were stimulated with 25ng/ml TNF-α and ISRE promoter was stimulated with 500 U/ml IFNα for 24h and the GAS promoter with 400U/ml IFNγ for 48h. After stimulation, cells were lysed and firefly luciferase activity was determined using the Luciferase Assay Kit (Promega) according to the manufacturer’s instructions with an Orion microplate luminometer (Berthold). Cell viability of the transfected cells was measured using the CellTiter-Glo Luminescent Cell Viability Assay and an Orion II microplate Luminometer (Berthold).

### Sp1-dependent reporter assay

HEK293T cells were seeded and transfected as described under Promoter Activity, and cotransfected with an Sp1-responsive firefly luciferase reporter (LR-2007-SO, Signosis) together with expression constructs for wild-type or mutant ZNF628 or a vector control. At 42 h post-transfection, cells were lysed and firefly luciferase activity was measured as described above. Values are reported as relative light units, with mock-transfected cells defining the background signal.

### Viral Promoter Activity

To determine the effect of ZNF628 on the activity of different viral promoters, 40,000 HEK293T cells/well were seeded in poly-L-lysine-coated 96-well plates and transfected in triplicates using the calcium-phosphate transfection method. Cells were cotransfected with firefly luciferase reporter constructs under the control of the HIV-1 LTR, the HSV TK promoter or the CMV IE promoter, and expression constructs for ZNF628 or a vector control. In some cases, expression constructs for HIV-1 NL4-3 Tat were cotransfected to activate the LTR promoter. 40 h post-transfection, cells were lysed and firefly luciferase activity was determined using the Luciferase Assay Kit (Promega) according to the manufacturer’s instructions with an Orion microplate luminometer (Berthold).

### Chromatin Immunoprecipitation

Association of ZNF628 with HIV-1 proviral DNA was examined by chromatin immunoprecipitation using the SimpleChIP Plus Enzymatic Chromatin IP Kit (Agarose Beads; 9004, Cell Signaling) according to the manufacturer’s instructions. Chromatin was prepared from HEK293T cells cotransfected with NL4-3 and ZNF628 or a vector control. Therefore, cells were cross-linked with 1% formaldehyde followed by quenching with glycine. Chromatin was then digested with Micrococcal Nuclease followed by sonication to generate DNA fragments. ZNF628-bound chromatin was enriched with a rabbit polyclonal ZNF628 antibody (PA5-60716, Invitrogen). Normal Rabbit IgG (2729, Cell Signaling) was used as a negative control. Purified DNA was quantified by quantitative polymerase chain reaction (PowerUp SYBR Green Master Mix, A25741, Applied Biosystems) using primers targeting either the LTR, Gag, *Env* or *Pol* region.

### Use of AI

ChatGPT was used for spelling and minor language editing. Claude (Anthropic) was used for data extraction from MAGeCK output files, quantification of immunoblot band intensities, and derivation of selection coefficients and related calculations, as well as for consistency checks of the Key Resources Table, figure legends and Methods. All AI-assisted analyses were verified against the primary data by the authors, who take full responsibility for the content of this manuscript.

## QUANTIFICATION AND STATISTICAL ANALYSIS

### Statistics

Statistical analyses were performed using GraphPad Prism 11.0 (GraphPad Software). p-values were determined using a two-tailed Student’s t test with Welch’s correction or two-way ANOVA with Šídák’s multiple comparisons test. Unless otherwise stated, data are shown as the mean of at least three independent experiments ± SEM. Significant differences are indicated as: *, p < 0.05; **, p < 0.01; ***, p < 0.001; ****, p < 0.0001. Statistical parameters are specified in the figure legends. Correlations between phenotypes were assessed by simple linear regression. Observed-to-expected ratios for Gene Ontology categories are given with exact Poisson 95% confidence intervals.

## KEY RESOURCES TABLE

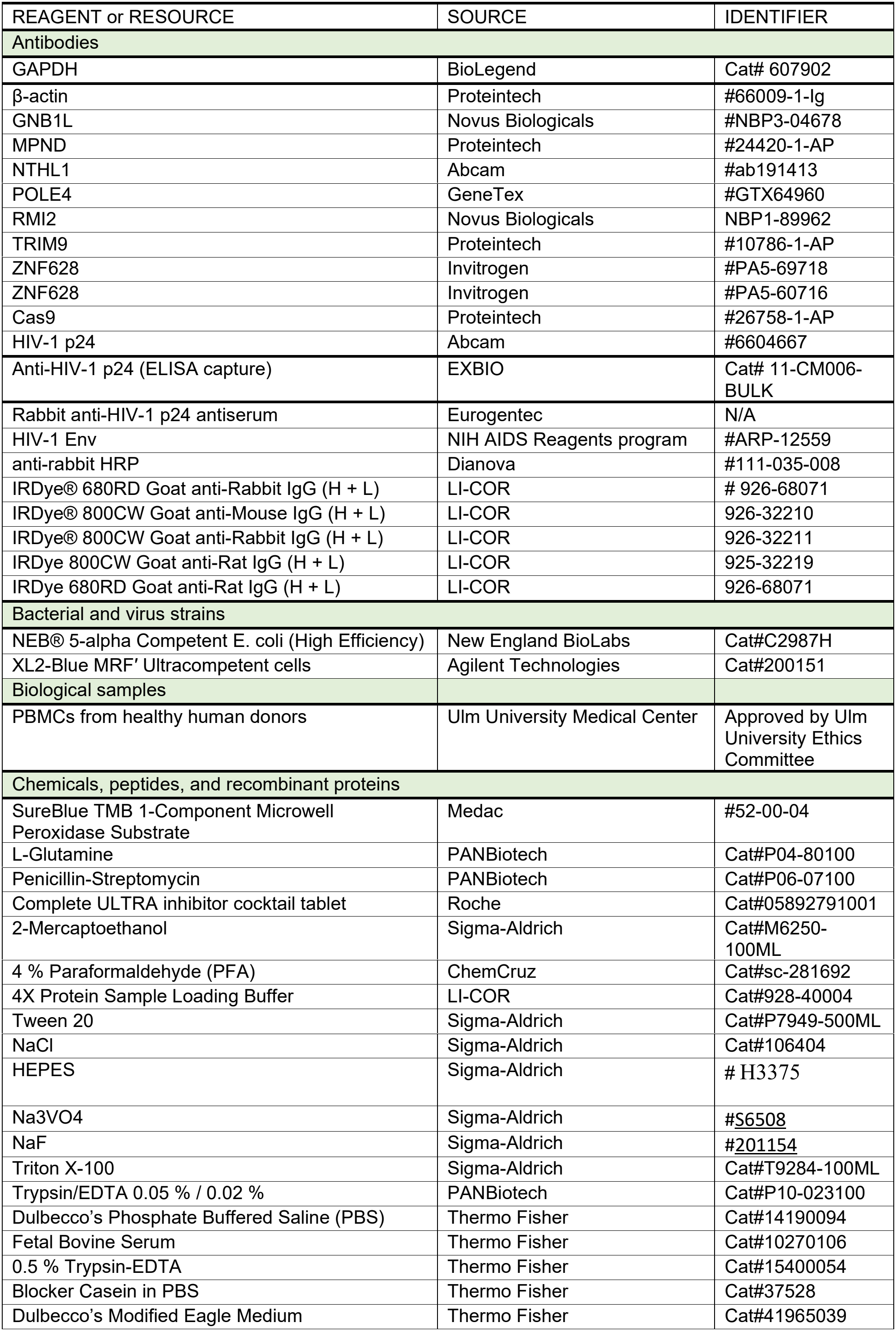
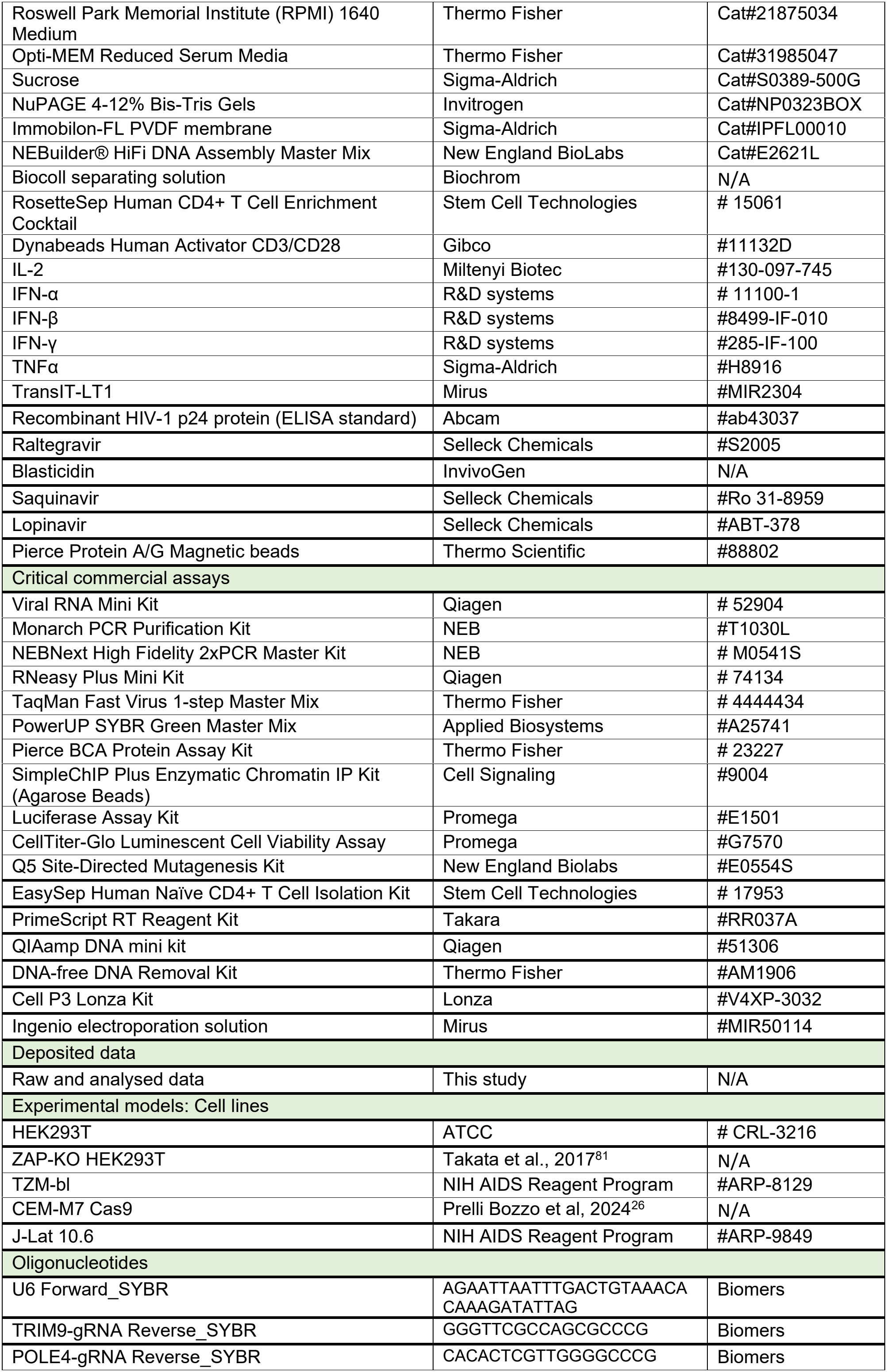
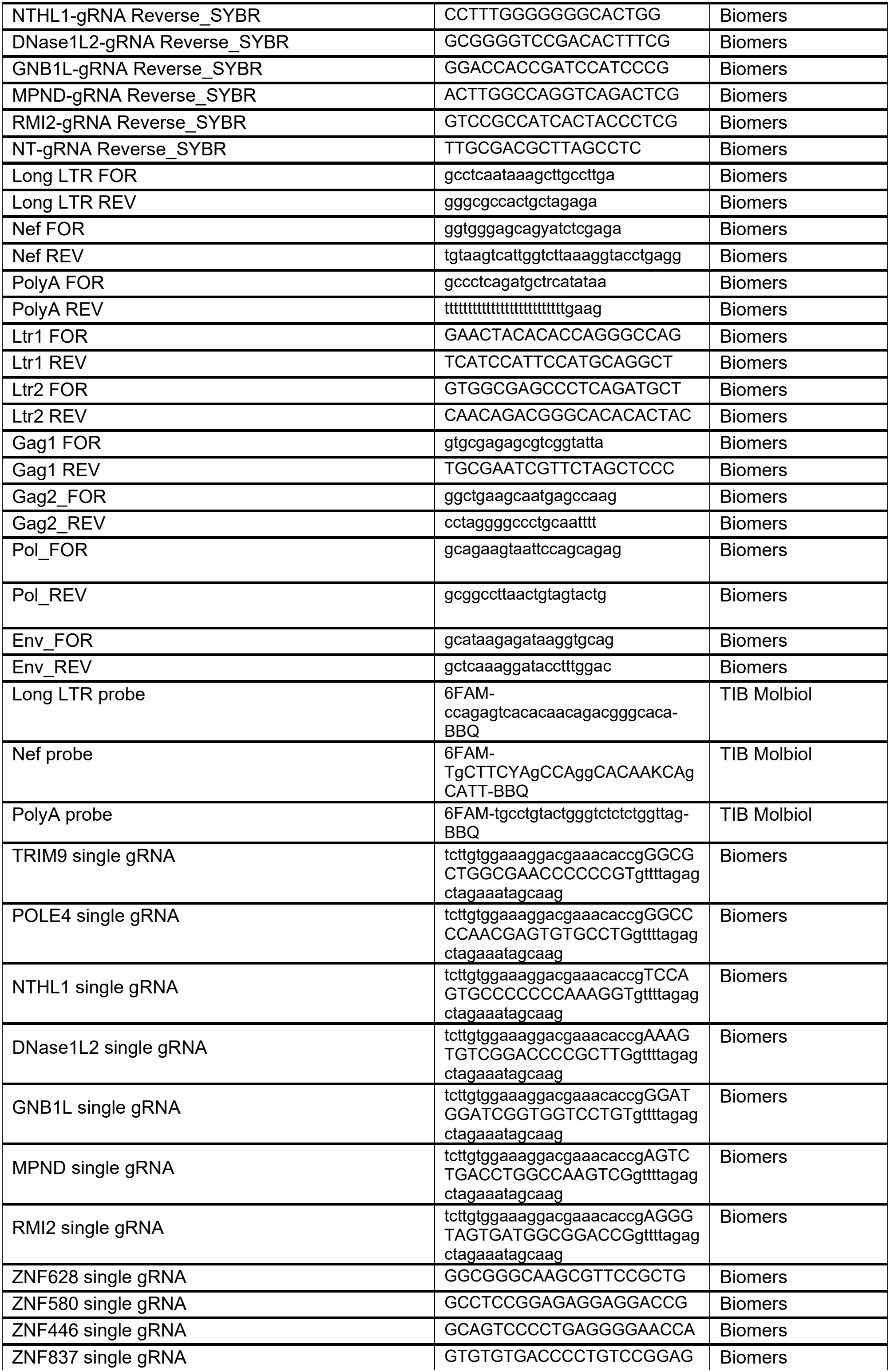
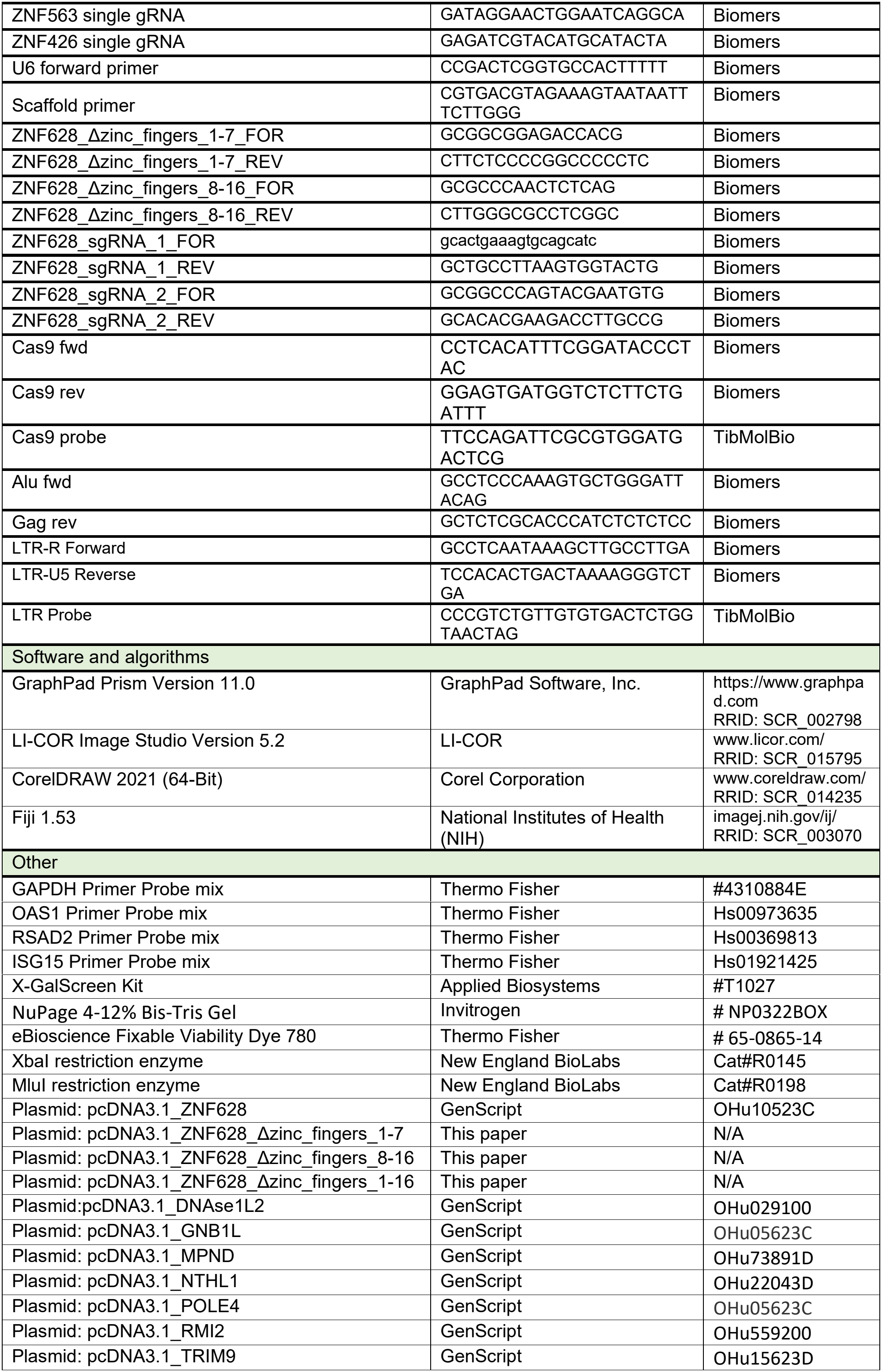
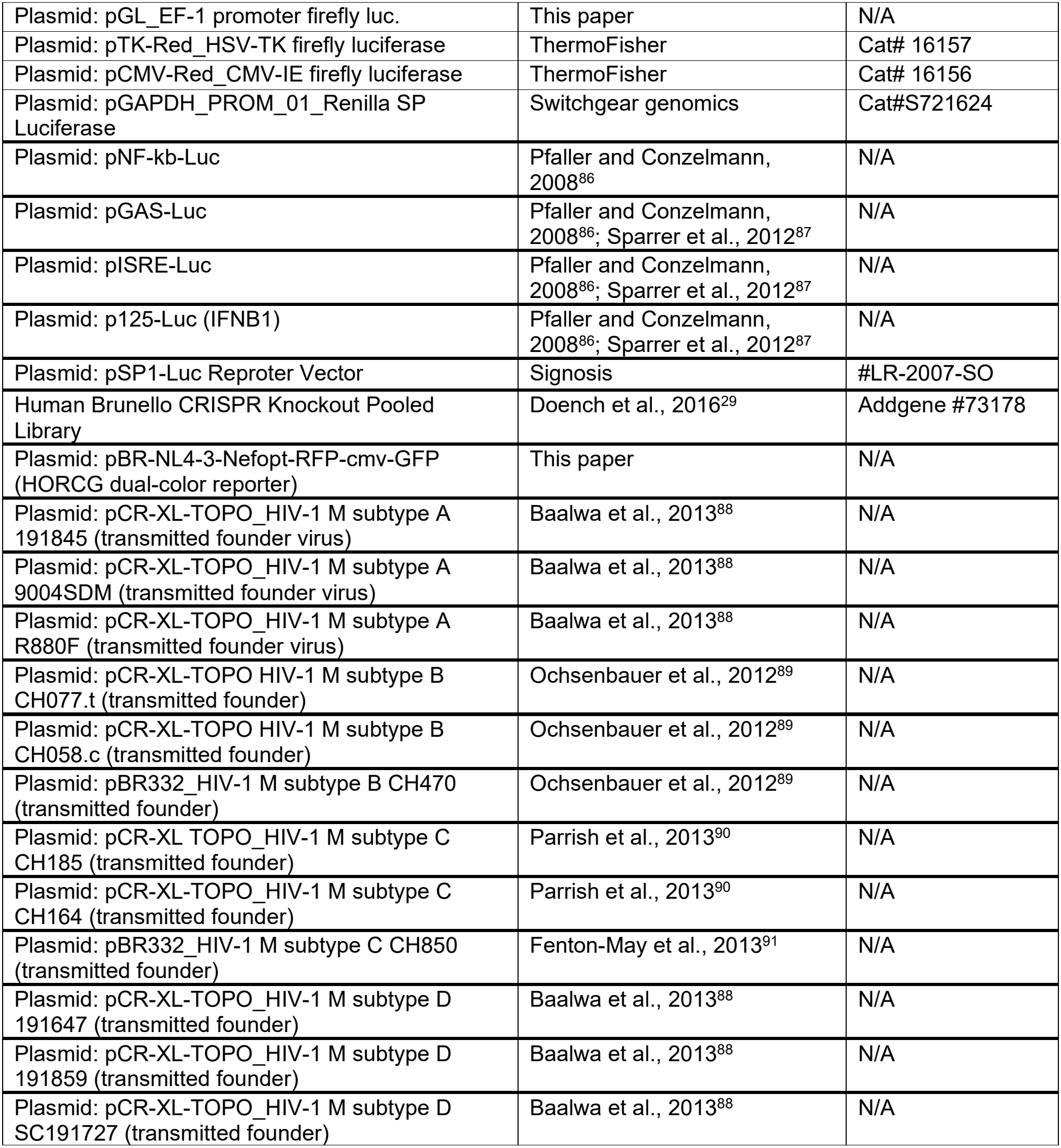

## References

1. Crespo-Bellido, A., and Duffy, S. (2023). The how of counter-defense: viral evolution to combat host immunity. Current Opinion in Microbiology 74, 102320. 10.1016/j.mib.2023.102320.

2. Naseri, M., Hiemisch, A., Dietz, A., Oswald, M., and Koenig, R. (2026). A pan-viral map of host dependency factors from multi-omics integration and machine learning across influenza A, SARS-CoV-2, Zika, and dengue viruses. J Transl Med 24, 685. 10.1186/s12967-026-08197-9.

3. Chen, N., Jin, J., Zhang, B., Meng, Q., Lu, Y., Liang, B., Deng, L., Qiao, B., and Zheng, L. (2024). Viral strategies to antagonize the host antiviral innate immunity: an indispensable research direction for emerging virus-host interactions. Emerg Microbes Infect 13, 2341144. 10.1080/22221751.2024.2341144.

4. Dai, X., Hakizimana, O., Zhang, X., Kaushik, A.C., and Zhang, J. (2020). Orchestrated efforts on host network hijacking: Processes governing virus replication. Virulence 11, 183–198. 10.1080/21505594.2020.1726594.

5. King, C.R., and Mehle, A. (2022). Retasking of canonical antiviral factors into proviral effectors. Current Opinion in Virology 56, 101271. 10.1016/j.coviro.2022.101271.

6. Duggal, N.K., and Emerman, M. (2012). Evolutionary conflicts between viruses and restriction factors shape immunity. Nature Reviews Immunology 12, 687–695. 10.1038/nri3295.

7. Liu, L., Oliveira, N.M., Cheney, K.M., Pade, C., Dreja, H., Bergin, A.-M.H., Borgdorff, V., Beach, D.H., Bishop, C.L., Dittmar, M.T., et al. (2011). A whole genome screen for HIV restriction factors. Retrovirology 8, 94. 10.1186/1742-4690-8-94.

8. Bergantz, L., Subra, F., Deprez, E., Delelis, O., and Richetta, C. (2019). Interplay between Intrinsic and Innate Immunity during HIV Infection. Cells 8, 922. 10.3390/cells8080922.

9. Yang, J., Qu, Y., Yuan, Z., Lun, Y., Kuang, J., Shao, T., Qi, Y., Li, Y., and Zhu, L. (2026). Targeting Host Dependency Factors: A Paradigm Shift in Antiviral Strategy Against RNA Viruses. International Journal of Molecular Sciences 27, 147. 10.3390/ijms27010147.

10. Kmiec, D., and Kirchhoff, F. (2024). Antiviral factors and their counteraction by HIV-1: many uncovered and more to be discovered. J Mol Cell Biol 16, mjae005. 10.1093/jmcb/mjae005.

11. Bushman, F.D., Malani, N., Fernandes, J., D’Orso, I., Cagney, G., Diamond, T.L., Zhou, H., Hazuda, D.J., Espeseth, A.S., König, R., et al. (2009). Host Cell Factors in HIV Replication: Meta-Analysis of Genome-Wide Studies. PLoS Pathogens 5, e1000437. 10.1371/journal.ppat.1000437.

12. Münk, C., Willemsen, A., and Bravo, I.G. (2012). An ancient history of gene duplications, fusions and losses in the evolution of APOBEC3 mutators in mammals. BMC Evolutionary Biology 12, 71. 10.1186/1471-2148-12-71.

13. Shah, P.S., Beesabathuni, N.S., Fishburn, A.T., Kenaston, M.W., Minami, S.A., Pham, O.H., and Tucker, I. (2022). Systems Biology of Virus-Host Protein Interactions: From Hypothesis Generation to Mechanisms of Replication and Pathogenesis. Annual Review of Virology 9, 397–415. 10.1146/annurev-virology-100520-011851.

14. Sauter, D., and Kirchhoff, F. (2019). Key Viral Adaptations Preceding the AIDS Pandemic. Cell Host & Microbe 25, 27–38. 10.1016/j.chom.2018.12.002.

15. Bulli, L., Apolonia, L., Kutzner, J., Pollpeter, D., Goujon, C., Herold, N., Schwarz, S.-M., Giernat, Y., Keppler, O.T., Malim, M.H., et al. (2016). Complex Interplay between HIV-1 Capsid and MX2-Independent Alpha Interferon-Induced Antiviral Factors. Journal of Virology 90, 7469–7480. 10.1128/jvi.00458-16.

16. Dragin, L., Nguyen, L.A., Lahouassa, H., Sourisce, A., Kim, B., Ramirez, B.C., and Margottin-Goguet, F. (2013). Interferon block to HIV-1 transduction in macrophages despite SAMHD1 degradation and high deoxynucleoside triphosphates supply. Retrovirology 10, 30. 10.1186/1742-4690-10-30.

17. Rihn, S.J., Foster, T.L., Busnadiego, I., Aziz, M.A., Hughes, J., Neil, S.J.D., and Wilson, S.J. (2017). The Envelope Gene of Transmitted HIV-1 Resists a Late Interferon Gamma-Induced Block. Journal of Virology 91,. 10.1128/jvi.02254-16.

18. Itell, H.L., Humes, D., and Overbaugh, J. (2023). Several cell-intrinsic effectors drive type I interferon-mediated restriction of HIV-1 in primary CD4+ T cells. Cell Reports 42, 112556. 10.1016/j.celrep.2023.112556.

19. Jones, C.E., Tan, W.S., Grey, F., and Hughes, D.J. (2021). Discovering antiviral restriction factors and pathways using genetic screens. J Gen Virol 102, 001603. 10.1099/jgv.0.001603.

20. Cisneros, W.J., Cornish, D., and Hultquist, J.F. (2022). Application of CRISPR-Cas9 Gene Editing for HIV Host Factor Discovery and Validation. Pathogens 11, 891. 10.3390/pathogens11080891.

21. Brezgin, S., Kostyusheva, A., Bayurova, E., Volchkova, E., Gegechkori, V., Gordeychuk, I., Glebe, D., Kostyushev, D., and Chulanov, V. (2021). Immunity and Viral Infections: Modulating Antiviral Response via CRISPR–Cas Systems. Viruses 13, 1373. 10.3390/v13071373.

22. Sanson, K.R., Hanna, R.E., Hegde, M., Donovan, K.F., Strand, C., Sullender, M.E., Vaimberg, E.W., Goodale, A., Root, D.E., Piccioni, F., et al. (2018). Optimized libraries for CRISPR-Cas9 genetic screens with multiple modalities. Nat Commun 9, 5416. 10.1038/s41467-018-07901-8.

23. Zhu, J., Davoli, T., Perriera, J.M., Chin, C.R., Gaiha, G.D., John, S.P., Sigiollot, F.D., Gao, G., Xu, Q., Qu, H., et al. (2014). Comprehensive Identification of Host Modulators of HIV-1 Replication using Multiple Orthologous RNAi Reagents. Cell Reports 9, 752–766. 10.1016/j.celrep.2014.09.031.

24. Perreira, J.M., Meraner, P., and Brass, A.L. (2016). Chapter One - Functional Genomic Strategies for Elucidating Human–Virus Interactions: Will CRISPR Knockout RNAi and Haploid Cells? In Advances in Virus Research, M. Kielian, K. Maramorosch, and T. C. Mettenleiter, eds. (Academic Press), pp. 1–51. 10.1016/bs.aivir.2015.11.001.

25. OhAinle, M., Helms, L., Vermeire, J., Roesch, F., Humes, D., Basom, R., Delrow, J.J., Overbaugh, J., and Emerman, M. (2018). A virus-packageable CRISPR screen identifies host factors mediating interferon inhibition of HIV. eLife 7. 10.7554/eLife.39823.

26. Prelli Bozzo, C., Laliberté, A., De Luna, A., Pastorio, C., Regensburger, K., Krebs, S., Graf, A., Blum, H., Volcic, M., Sparrer, K.M.J., et al. (2024). Replication competent HIV-guided CRISPR screen identifies antiviral factors including targets of the accessory protein Nef. Nat Commun 15, 3813. 10.1038/s41467-024-48228-x.

27. Pastorio, C., and Kirchhoff, F. (2026). The Traitor Virus approach: A virus-driven CRISPR platform for discovery of antiviral factors and mechanisms. Adv Virus Res 126, 87–123. 10.1016/bs.aivir.2026.09.002.

28. Xie, Q., Wang, Q., Noettger, S., Gosálbez, G., Betzler, A.C., Volcic, M., Kmiec, D., Krebs, S., Graf, A., Gülensoy, D., et al. (2026). Replication-competent SIVcpz CRISPR screen identifies barriers to successful cross-species transmission. J Virol, e0031426. 10.1128/jvi.00314-26.

29. Doench, J.G., Fusi, N., Sullender, M., Hegde, M., Vaimberg, E.W., Donovan, K.F., Smith, I., Tothova, Z., Wilen, C., Orchard, R., et al. (2016). Optimized sgRNA design to maximize activity and minimize off-target effects of CRISPR-Cas9. Nat Biotechnol 34, 184–191. 10.1038/nbt.3437.

30. Li, W., Xu, H., Xiao, T., Cong, L., Love, M.I., Zhang, F., Irizarry, R.A., Liu, J.S., Brown, M., and Liu, X.S. (2014). MAGeCK enables robust identification of essential genes from genome-scale CRISPR/Cas9 knockout screens. Genome Biol 15, 554. 10.1186/s13059-014-0554-4.

31. Chen, T., Li, M., Ding, Y., Zhang, L., Xi, Y., Pan, W., Tao, D., Wang, J., and Li, L. (2009). Identification of Zinc-finger BED Domain-containing 3 (Zbed3) as a Novel Axin-interacting Protein That Activates Wnt/β-Catenin Signaling*. Journal of Biological Chemistry 284, 6683–6689. 10.1074/jbc.M807753200.

32. Zhou, C., Gao, Y., Ding, P., Wu, T., and Ji, G. (2023). The role of CXCL family members in different diseases. Cell Death Discov. 9, 212. 10.1038/s41420-023-01524-9.

33. Dostert, C., Grusdat, M., Letellier, E., and Brenner, D. (2019). The TNF Family of Ligands and Receptors: Communication Modules in the Immune System and Beyond. Physiol Rev 99, 115–160. 10.1152/physrev.00045.2017.

34. Imai, K., Togami, H., and Okamoto, T. (2010). Involvement of histone H3 lysine 9 (H3K9) methyltransferase G9a in the maintenance of HIV-1 latency and its reactivation by BIX01294. J Biol Chem 285, 16538–16545. 10.1074/jbc.M110.103531.

35. Duverger, A., Wolschendorf, F., Zhang, M., Wagner, F., Hatcher, B., Jones, J., Cron, R.Q., van der Sluis, R.M., Jeeninga, R.E., Berkhout, B., et al. (2013). An AP-1 Binding Site in the Enhancer/Core Element of the HIV-1 Promoter Controls the Ability of HIV-1 To Establish Latent Infection. J Virol 87, 2264–2277. 10.1128/JVI.01594-12.

36. Laguette, N., Br??gnard, C., Hue, P., Basbous, J., Yatim, A., Larroque, M., Kirchhoff, F., Constantinou, A., Sobhian, B., and Benkirane, M. (2014). Premature activation of the slx4 complex by vpr promotes g2/m arrest and escape from innate immune sensing. Cell 156, 134–145. 10.1016/j.cell.2013.12.011.

37. Tolomeo, M., Tolomeo, F., and Cascio, A. (2025). The Complex Interactions Between HIV-1 and Human Host Cell Genome: From Molecular Mechanisms to Clinical Practice. Int J Mol Sci 26, 3184. 10.3390/ijms26073184.

38. Lu, Y., Storici, F., and Jeon, Y. (2025). The multiple layers of RNA response in double-strand break repair. Exp Mol Med 57, 2429–2439. 10.1038/s12276-025-01572-4.

39. van Sluis, M., Gonzalo-Hansen, C., Li, Q., Lans, H., Wang, D., and Marteijn, J.A. (2026). Mechanisms of transcription-coupled repair and DNA damage surveillance in health and disease. Nat Rev Mol Cell Biol 27, 234–251. 10.1038/s41580-025-00915-3.

40. Yang, S., Yuan, J., Sun, X., and Huan, C. (2026). Epigenetic regulation of HIV-1 transcription: insights into latency mechanisms and therapeutic strategies. Front Cell Infect Microbiol 16, 1926141. 10.3389/fcimb.2026.1926141.

41. Kawahara, T.L.A., Michishita, E., Adler, A.S., Damian, M., Berber, E., Lin, M., McCord, R.A., Ongaigui, K.C.L., Boxer, L.D., Chang, H.Y., et al. (2009). SIRT6 links histone H3 lysine 9 deacetylation to NF-kappaB-dependent gene expression and organismal life span. Cell 136, 62–74. 10.1016/j.cell.2008.10.052.

42. Grundy, G.J., Polo, L.M., Zeng, Z., Rulten, S.L., Hoch, N.C., Paomephan, P., Xu, Y., Sweet, S.M., Thorne, A.W., Oliver, A.W., et al. (2016). PARP3 is a sensor of nicked nucleosomes and monoribosylates histone H2B(Glu2). Nat Commun 7, 12404. 10.1038/ncomms12404.

43. Singh, T.R., Ali, A.M., Busygina, V., Raynard, S., Fan, Q., Du, C., Andreassen, P.R., Sung, P., and Meetei, A.R. (2008). BLAP18/RMI2, a novel OB-fold-containing protein, is an essential component of the Bloom helicase-double Holliday junction dissolvasome. Genes Dev 22, 2856–2868. 10.1101/gad.1725108.

44. Das, L., Quintana, V.G., and Sweasy, J.B. (2020). NTHL1 in genomic integrity, aging and cancer. DNA Repair 93, 102920. 10.1016/j.dnarep.2020.102920.

45. Jäger, K., Fischer, H., Tschachler, E., and Eckhart, L. (2007). Terminal differentiation of nail matrix keratinocytes involves up-regulation of DNase1L2 but is independent of caspase-14 expression. Differentiation 75, 939–946. 10.1111/j.1432-0436.2007.00183.x.

46. Huang, M., Yao, F., Nie, L., Wang, C., Su, D., Zhang, H., Li, S., Tang, M., Feng, X., Yu, B., et al. (2023). FACS-based genome-wide CRISPR screens define key regulators of DNA damage signaling pathways. Mol Cell 83, 2810–2828.e6. 10.1016/j.molcel.2023.07.004.

47. Kweon, S.-M., Chen, Y., Moon, E., Kvederaviciutė, K., Klimasauskas, S., and Feldman, D.E. (2019). An Adversarial DNA N6-Methyladenine-Sensor Network Preserves Polycomb Silencing. Mol Cell 74, 1138–1147.e6. 10.1016/j.molcel.2019.03.018.

48. Sobhian, B., Shao, G., Lilli, D.R., Culhane, A.C., Moreau, L.A., Xia, B., Livingston, D.M., and Greenberg, R.A. (2007). RAP80 targets BRCA1 to specific ubiquitin structures at DNA damage sites. Science 316, 1198–1202. 10.1126/science.1139516.

49. Bellelli, R., Borel, V., Logan, C., Svendsen, J., Cox, D.E., Nye, E., Metcalfe, K., O’Connell, S.M., Stamp, G., Flynn, H.R., et al. (2018). Polε Instability Drives Replication Stress, Abnormal Development, and Tumorigenesis. Mol Cell 70, 707–721.e7. 10.1016/j.molcel.2018.04.008.

50. Thenin-Houssier, S., Machida, S., Jahan, C., Bonnet-Madin, L., Abbou, S., Chen, H.-C., Tesfaye, R., Cuvier, O., and Benkirane, M. (2023). POLE3 is a repressor of unintegrated HIV-1 DNA required for efficient virus integration and escape from innate immune sensing. Sci Adv 9, eadh3642. 10.1126/sciadv.adh3642.

51. Yoder, K.E., Espeseth, A., Wang, X., Fang, Q., Russo, M.T., Lloyd, R.S., Hazuda, D., Sobol, R.W., and Fishel, R. (2011). The base excision repair pathway is required for efficient lentivirus integration. PLoS One 6, e17862. 10.1371/journal.pone.0017862.

52. Shi, M., Cho, H., Inn, K.-S., Yang, A., Zhao, Z., Liang, Q., Versteeg, G.A., Amini-Bavil-Olyaee, S., Wong, L.-Y., Zlokovic, B.V., et al. (2014). Negative regulation of NF-κB activity by brain-specific TRIpartite Motif protein 9. Nat Commun 5, 4820. 10.1038/ncomms5820.

53. Papkalla, A., Münch, J., Otto, C., and Kirchhoff, F. (2002). Nef enhances human immunodeficiency virus type 1 infectivity and replication independently of viral coreceptor tropism. Journal of virology 76, 8455–8459.

54. Albà, M.M. (2017). Zinc-finger domains in metazoans: evolution gone wild. Genome Biol 18, 168. 10.1186/s13059-017-1307-y.

55. Kamaliyan, Z., and Clarke, T.L. (2024). Zinc finger proteins: guardians of genome stability. Front. Cell Dev. Biol. 12. 10.3389/fcell.2024.1448789.

56. Chen, G.-Y., Muramatsu, H., Ichihara-Tanaka, K., and Muramatsu, T. (2004). ZEC, a zinc finger protein with novel binding specificity and transcription regulatory activity. Gene 340, 71–81. 10.1016/j.gene.2004.06.016.

57. Gustafson, E.A., Seymour, K.A., Sigrist, K., Rooij, D.G.D.E., and Freiman, R.N. (2020). ZFP628 Is a TAF4b-Interacting Transcription Factor Required for Mouse Spermiogenesis. Mol Cell Biol 40, e00228–19. 10.1128/MCB.00228-19.

58. Yan, J., Guo, W., Wang, L., Liu, W., and Yuan, P. (2027). ZNF580 is a novel intrinsic restriction factor that suppresses prototype foamy virus replication by selectively inhibiting Tas-dependent transcription. Virology 626, 111120. 10.1016/j.virol.2026.111120.

59. DangLi, R., HeKong, W., JiQin, L., MingHua, Z., and WenCheng, Z. (2012). ROS-induced ZNF580 expression: a key role for H2O2/NF-κB signaling pathway in vascular endothelial inflammation. Mol Cell Biochem 359, 183–191. 10.1007/s11010-011-1013-0.

60. Imbeault, M., Helleboid, P.-Y., and Trono, D. (2017). KRAB zinc-finger proteins contribute to the evolution of gene regulatory networks. Nature 543, 550–554. 10.1038/nature21683.

61. Tie, C.H., Fernandes, L., Conde, L., Robbez-Masson, L., Sumner, R.P., Peacock, T., Rodriguez-Plata, M.T., Mickute, G., Gifford, R., Towers, G.J., et al. (2018). KAP1 regulates endogenous retroviruses in adult human cells and contributes to innate immune control. EMBO Rep 19, EMBR201745000. 10.15252/embr.201745000.

62. Davies, N.G., Abbott, S., Barnard, R.C., Jarvis, C.I., Kucharski, A.J., Munday, J.D., Pearson, C.A.B., Russell, T.W., Tully, D.C., Washburne, A.D., et al. (2021). Estimated transmissibility and impact of SARS-CoV-2 lineage B.1.1.7 in England. Science 372, eabg3055. 10.1126/science.abg3055.

63. Sheehy, A.M., Gaddis, N.C., Choi, J.D., and Malim, M.H. (2002). Isolation of a human gene that inhibits HIV-1 infection and is suppressed by the viral Vif protein. Nature 418, 646–650. 10.1038/nature00939.

64. Neil, S.J.D., Zang, T., and Bieniasz, P.D. (2008). Tetherin inhibits retrovirus release and is antagonized by HIV-1 Vpu. Nature 451, 425–430. 10.1038/nature06553.

65. Rosa, A., Chande, A., Ziglio, S., De Sanctis, V., Bertorelli, R., Goh, S.L., McCauley, S.M., Nowosielska, A., Antonarakis, S.E., Luban, J., et al. (2015). HIV-1 Nef promotes infection by excluding SERINC5 from virion incorporation. Nature 526, 212–217. 10.1038/nature15399.

66. Usami, Y., Wu, Y., and Göttlinger, H.G. (2015). SERINC3 and SERINC5 restrict HIV-1 infectivity and are counteracted by Nef. Nature 526, 218–223. 10.1038/nature15400.

67. Van Damme, N., Goff, D., Katsura, C., Jorgenson, R.L., Mitchell, R., Johnson, M.C., Stephens, E.B., and Guatelli, J. (2008). The Interferon-Induced Protein BST-2 Restricts HIV-1 Release and Is Downregulated from the Cell Surface by the Viral Vpu Protein. Cell Host & Microbe 3, 245–252. 10.1016/j.chom.2008.03.001.

68. Hrecka, K., Hao, C., Gierszewska, M., Swanson, S.K., Kesik-Brodacka, M., Srivastava, S., Florens, L., Washburn, M.P., and Skowronski, J. (2011). Vpx relieves inhibition of HIV-1 infection of macrophages mediated by the SAMHD1 protein. Nature 474, 658–661. 10.1038/nature10195.

69. Laguette, N., Sobhian, B., Casartelli, N., Ringeard, M., Chable-Bessia, C., Ségéral, E., Yatim, A., Emiliani, S., Schwartz, O., and Benkirane, M. (2011). SAMHD1 is the dendritic- and myeloid-cell-specific HIV-1 restriction factor counteracted by Vpx. Nature 474, 654–657. 10.1038/nature10117.

70. Stremlau, M., Owens, C.M., Perron, M.J., Kiessling, M., Autissier, P., and Sodroski, J. (2004). The cytoplasmic body component TRIM5α restricts HIV-1 infection in Old World monkeys. Nature 427, 848–853. 10.1038/nature02343.

71. Rathore, U., Dugan, E., Thornton, H., Kumar, V.E., Dajani, R., Burdick, R.C., Young, J.M., Steinhart, Z., Lao, R., Delviks-Frankenberry, K.A., et al. (2026). Systematic discovery of pro- and anti-HIV host factors in primary human CD4+ T cells. Cell 189, 3651–3668.e31. 10.1016/j.cell.2026.03.046.

72. Malim, M.H., and Bieniasz, P.D. (2012). HIV Restriction Factors and Mechanisms of Evasion. Cold Spring Harbor Perspectives in Medicine 2, a006940–a006940. 10.1101/cshperspect.a006940.

73. Kirchhoff, F. (2010). Immune evasion and counteraction of restriction factors by HIV-1 and other primate lentiviruses. Cell Host Microbe 8, 55–67. 10.1016/j.chom.2010.06.004.

74. Sauter, D., and Kirchhoff, F. (2021). Evolutionary conflicts and adverse effects of antiviral factors. eLife 10, e65243. 10.7554/eLife.65243.

75. Bellelli, R., Belan, O., Pye, V.E., Clement, C., Maslen, S.L., Skehel, J.M., Cherepanov, P., Almouzni, G., and Boulton, S.J. (2018). POLE3-POLE4 Is a Histone H3-H4 Chaperone that Maintains Chromatin Integrity during DNA Replication. Mol Cell 72, 112–126.e5. 10.1016/j.molcel.2018.08.043.

76. Shanbhag, N.M., Rafalska-Metcalf, I.U., Balane-Bolivar, C., Janicki, S.M., and Greenberg, R.A. (2010). ATM-dependent chromatin changes silence transcription in cis to DNA double-strand breaks. Cell 141, 970–981. 10.1016/j.cell.2010.04.038.

77. Zhao, Y., Tabet, D., Rubio Contreras, D., Lao, L., Kousholt, A.N., Weile, J., Melo, H., Hoeg, L., Feng, S., Coté, A.G., et al. (2023). Genome-scale mapping of DNA damage suppressors through phenotypic CRISPR-Cas9 screens. Mol Cell 83, 2792–2809.e9. 10.1016/j.molcel.2023.06.025.

78. Ariumi, Y., Turelli, P., Masutani, M., and Trono, D. (2005). DNA damage sensors ATM, ATR, DNA-PKcs, and PARP-1 are dispensable for human immunodeficiency virus type 1 integration. J Virol 79, 2973–2978. 10.1128/JVI.79.5.2973-2978.2005.

79. Gondim, M.V.P., Sherrill-Mix, S., Bibollet-Ruche, F., Russell, R.M., Trimboli, S., Smith, A.G., Li, Y., Liu, W., Avitto, A.N., DeVoto, J.C., et al. (2021). Heightened resistance to host type 1 interferons characterizes HIV-1 at transmission and after antiretroviral therapy interruption. Sci Transl Med 13, eabd8179. 10.1126/scitranslmed.abd8179.

80. Hardy, G.A.D., Sieg, S., Rodriguez, B., Anthony, D., Asaad, R., Jiang, W., Mudd, J., Schacker, T., Funderburg, N.T., Pilch-Cooper, H.A., et al. (2013). Interferon-α Is the Primary Plasma Type-I IFN in HIV-1 Infection and Correlates with Immune Activation and Disease Markers. PLOS ONE 8, e56527. 10.1371/journal.pone.0056527.

81. Takata, M.A., Gonçalves-Carneiro, D., Zang, T.M., Soll, S.J., York, A., Blanco-Melo, D., and Bieniasz, P.D. (2017). CG dinucleotide suppression enables antiviral defence targeting non-self RNA. Nature 550, 124–127. 10.1038/nature24039.

82. König, R., Zhou, Y., Elleder, D., Diamond, T.L., Bonamy, G.M.C., Irelan, J.T., Chiang, C., Tu, B.P., De Jesus, P.D., Lilley, C.E., et al. (2008). Global Analysis of Host-Pathogen Interactions that Regulate Early-Stage HIV-1 Replication. Cell 135, 49–60. 10.1016/j.cell.2008.07.032.

83. Koepke, L., Winter, B., Grenzner, A., Regensburger, K., Engelhart, S., van der Merwe, J.A., Krebs, S., Blum, H., Kirchhoff, F., and Sparrer, K.M.J. (2020). An improved method for high-throughput quantification of autophagy in mammalian cells. Sci Rep 10, 12241. 10.1038/s41598-020-68607-w.

84. Munch, J., Rajan, D., Schindler, M., Specht, A., Rucker, E., Novembre, F.J., Nerrienet, E., Muller-Trutwin, M.C., Peeters, M., Hahn, B.H., et al. (2007). Nef-Mediated Enhancement of Virion Infectivity and Stimulation of Viral Replication Are Fundamental Properties of Primate Lentiviruses. Journal of Virology 81, 13852–13864. 10.1128/JVI.00904-07.

85. Brinkman, E.K., Chen, T., Amendola, M., and van Steensel, B. (2014). Easy quantitative assessment of genome editing by sequence trace decomposition. Nucleic Acids Res 42, e168. 10.1093/nar/gku936.

86. Pfaller, C.K., and Conzelmann, K.-K. (2008). Measles virus V protein is a decoy substrate for IkappaB kinase alpha and prevents Toll-like receptor 7/9-mediated interferon induction. J Virol 82, 12365–12373. 10.1128/JVI.01321-08.

87. Sparrer, K.M.J., Pfaller, C.K., and Conzelmann, K.-K. (2012). Measles virus C protein interferes with Beta interferon transcription in the nucleus. J Virol 86, 796–805. 10.1128/JVI.05899-11.

88. Baalwa, J., Wang, S., Parrish, N.F., Decker, J.M., Keele, B.F., Learn, G.H., Yue, L., Ruzagira, E., Ssemwanga, D., Kamali, A., et al. (2013). Molecular identification, cloning and characterization of transmitted/founder HIV-1 subtype A, D and A/D infectious molecular clones. Virology 436, 33–48. 10.1016/j.virol.2012.10.009.

89. Ochsenbauer, C., Edmonds, T.G., Ding, H., Keele, B.F., Decker, J., Salazar, M.G., Salazar-Gonzalez, J.F., Shattock, R., Haynes, B.F., Shaw, G.M., et al. (2012). Generation of Transmitted/Founder HIV-1 Infectious Molecular Clones and Characterization of Their Replication Capacity in CD4 T Lymphocytes and Monocyte-Derived Macrophages. Journal of Virology 86, 2715–2728. 10.1128/jvi.06157-11.

90. Parrish, N.F., Gao, F., Li, H., Giorgi, E.E., Barbian, H.J., Parrish, E.H., Zajic, L., Iyer, S.S., Decker, J.M., Kumar, A., et al. (2013). Phenotypic properties of transmitted founder HIV-1. Proceedings of the National Academy of Sciences of the United States of America 110, 6626–6633. 10.1073/pnas.1304288110.

91. Fenton-May, A.E., Dibben, O., Emmerich, T., Ding, H., Pfafferott, K., Aasa-Chapman, M.M., Pellegrino, P., Williams, I., Cohen, M.S., Gao, F., et al. (2013). Relative resistance of HIV-1 founder viruses to control by interferon-alpha. Retrovirology 10, 146. 10.1186/1742-4690-10-146.

