## Supplementary material for "Post-integration restriction of HIV-1 by genome maintenance factors and transcriptional regulators": Eight supplemeantal Figures

### Volcic *et al.,* Figure S1

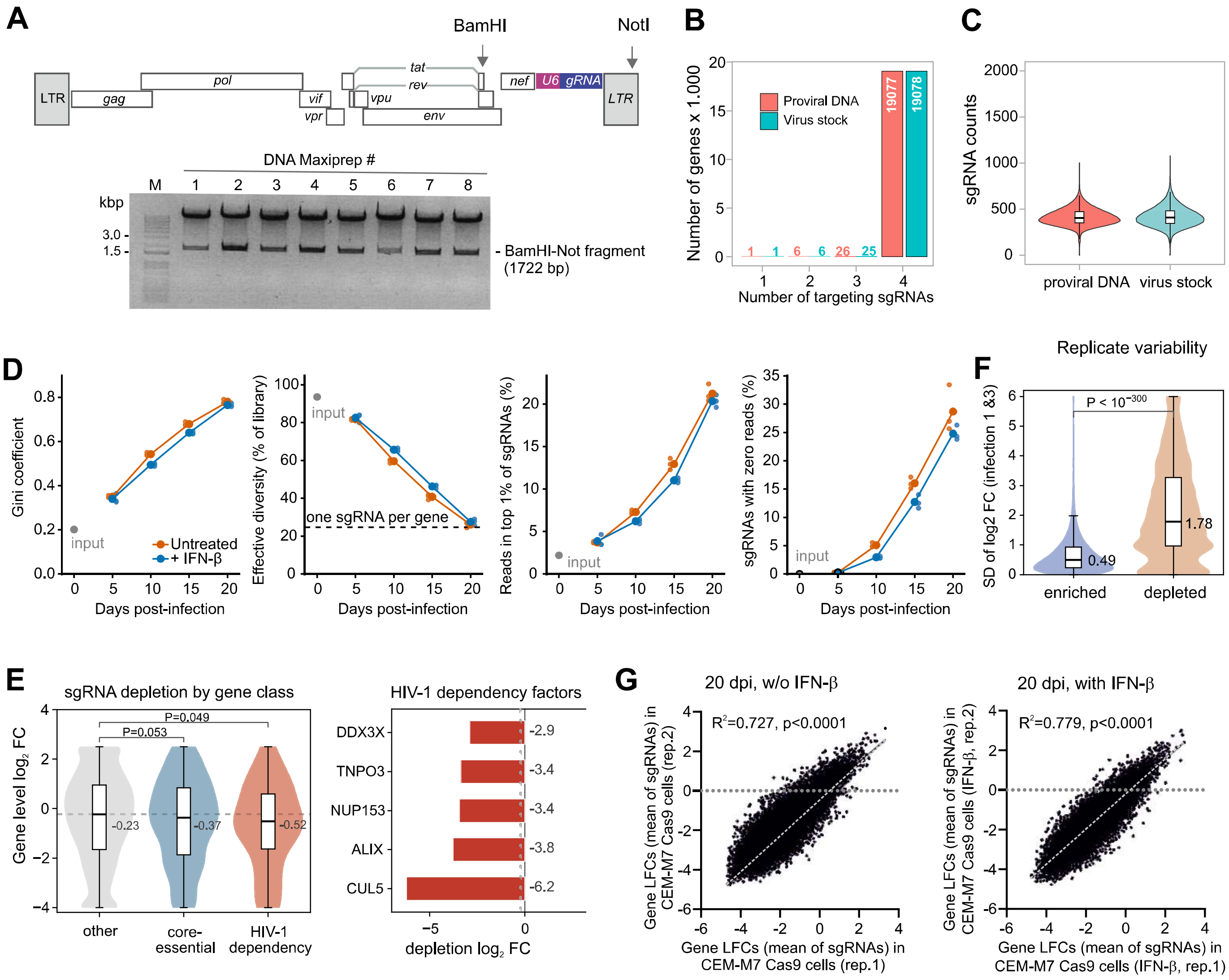

Volcic *et al.,* Figure S2

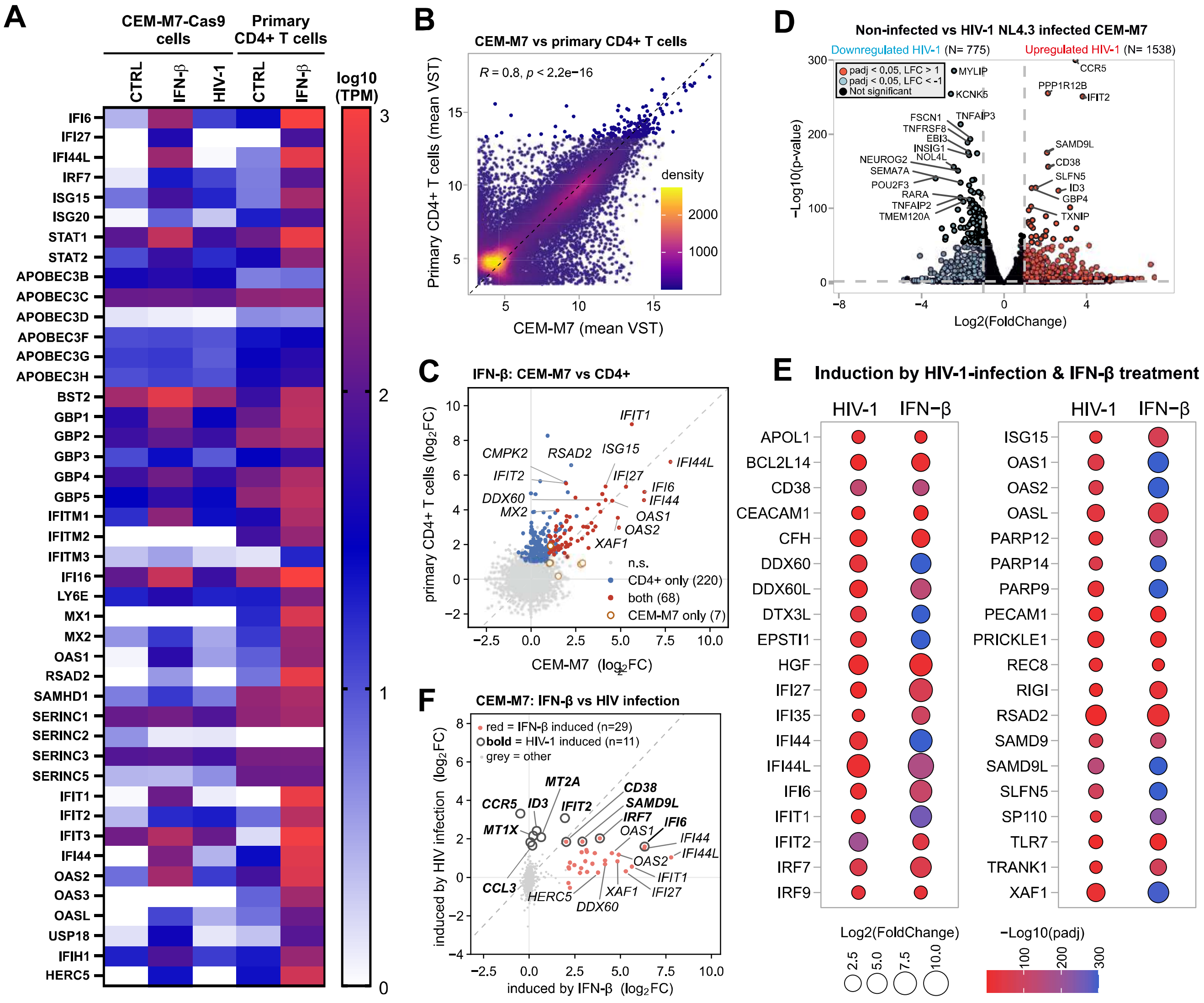

**A**

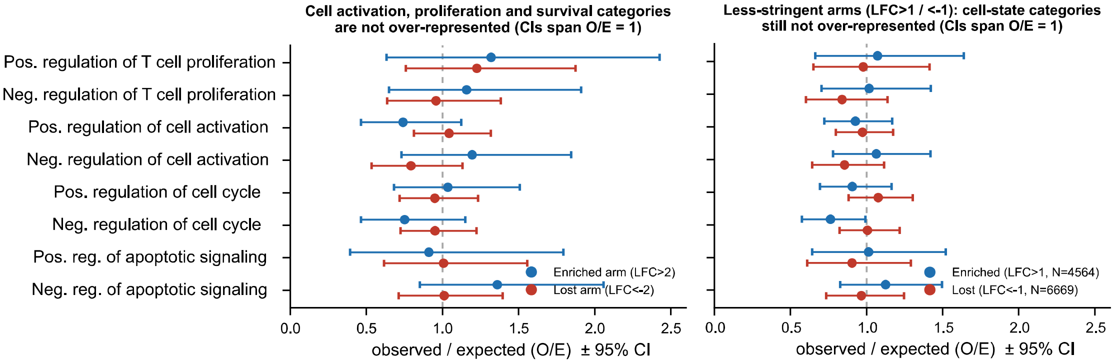


**B**

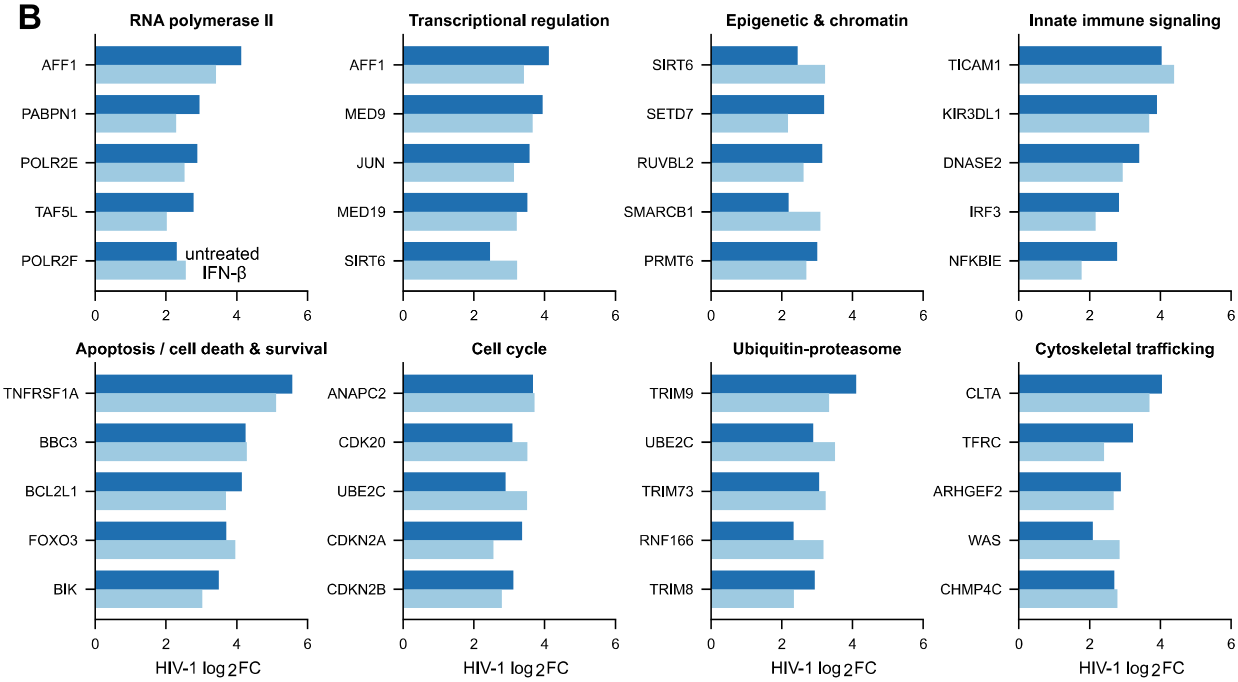


**RNA polymerase II**

| | |
|---|---|
| **AFF1** | super-elongation complex; recruits P-TEFb to Pol II |
| **PABPN1** | nuclear poly(A)-binding protein; mRNA 3′ polyadenylation |
| **POLR2E** | RNA Pol II core subunit RPB5 (shared Pol I/II/III) |
| **TAF5L** | SAGA/TAF co-activator subunit; Pol II transcription |
| **POLR2F** | RNA Pol II core subunit RPB6 (shared Pol I/II/III) |

**Transcriptional regulation**

| | |
|---|---|
| **AFF1** | super-elongation complex; recruits P-TEFb to Pol II |
| **MED9** | Mediator complex subunit; Pol II pre-initiation |
| **JUN** | AP-1 transcription factor; binds the HIV-1 LTR |
| **MED19** | Mediator complex subunit; Pol II co-activator |
| **SIRT6** | NAD+ histone deacetylase; H3K9ac/H3K56ac; LTR control |

**Epigenetic & chromatin**

| | |
|---|---|
| **SIRT6** | NAD+ histone deacetylase; H3K9ac/H3K56ac; LTR control |
| **SETD7** | SET7/9 H3K4 monomethyltransferase; also methylates p53 |
| **RUVBL2** | AAA-ATPase of INO80/SRCAP/TIP60 chromatin remodellers |
| **SMARCB1** | SNF5/BAF47; core SWI/SNF remodeller subunit |
| **PRMT6** | arginine methyltransferase; H3R2me2a blocks H3K4me3 |

**Innate immune signaling**

| | |
|---|---|
| **TICAM1** | TRIF; TLR3/4 adaptor; activates TBK1–IRF3 and NF-κB |
| **KIR3DL1** | inhibitory KIR; binds HLA-Bw4 to restrain NK killing |
| **DNASE2** | lysosomal DNase II; clears dsDNA; loss triggers cGAS |
| **IRF3** | master IFN transcription factor (cGAS-STING, RLR, TLR) |
| **NFKBIE** | IκBε; inhibits p65/RelA and c-Rel NF-κB dimers |

**Apoptosis / cell death & survival**

| | |
|---|---|
| **TNFRSF1A** | TNF receptor 1; NF-κB & death signalling; LTR silencing |
| **BBC3** | PUMA; p53-target BH3-only; neutralises anti-apoptotic BCL-2 |
| **BCL2L1** | BCL-XL; anti-apoptotic; blocks BAX/BAK-mediated MOMP |
| **FOXO3** | FOXO3a forkhead TF; induces BIM, TRAIL-R2, FasL |
| **BIK** | BH3-only, ER-localised; activates BAX/BAK (Ca2+) |

**Cell cycle**

| | |
|---|---|
| **ANAPC2** | APC/C cullin-like scaffold; mitotic ubiquitin ligase |
| **CDK20** | CDK20/CCRK; CAK for CDK2; ciliogenesis |
| **UBE2C** | APC/C E2; degrades cyclin B1 at mitotic exit |
| **CDKN2A** | p16INK4a/p14ARF; inhibits CDK4/6 and MDM2 |
| **CDKN2B** | p15INK4b; CDK4/6 inhibitor; TGF-β target |

**Ubiquitin-proteasome**

| | |
|---|---|
| **TRIM9** | E3 ligase; targets SNAP25/ULK1 |
| **UBE2C** | APC/C E2; degrades cyclin B1 at mitotic exit |
| **TRIM73** | TRIM72 paralogue; poorly characterised |
| **RNF166** | E3 ligase; LC3/GABARAP; selective autophagy |
| **TRIM8** | E3 ligase; targets PELI1; boosts NF-κB and type-I IFN |

**Cytoskeletal trafficking**

| | |
|---|---|
| **CLTA** | clathrin light chain A; clathrin-coat assembly (CME) |
| **TFRC** | transferrin receptor; CME cargo; binds HIV-1 Gag |
| **ARHGEF2** | GEF-H1; microtubule-regulated RhoA GEF |
| **WAS** | WASP; activates ARP2/3 actin branching via CDC42 |
| **CHMP4C** | ESCRT-III subunit; abscission checkpoint |

### Volcic *et al.,* Figure S4

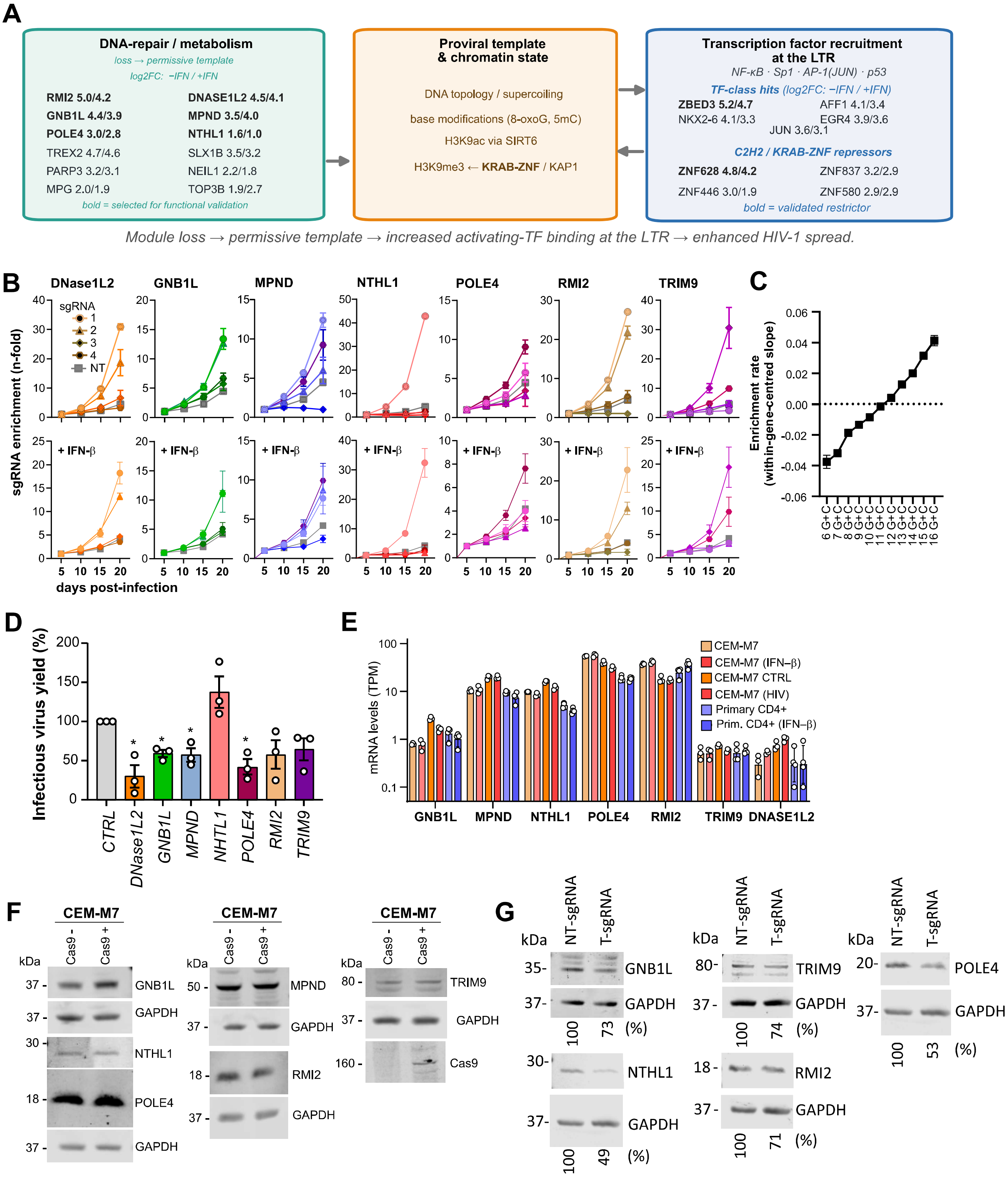

### Volcic *et al.,* Figure S5

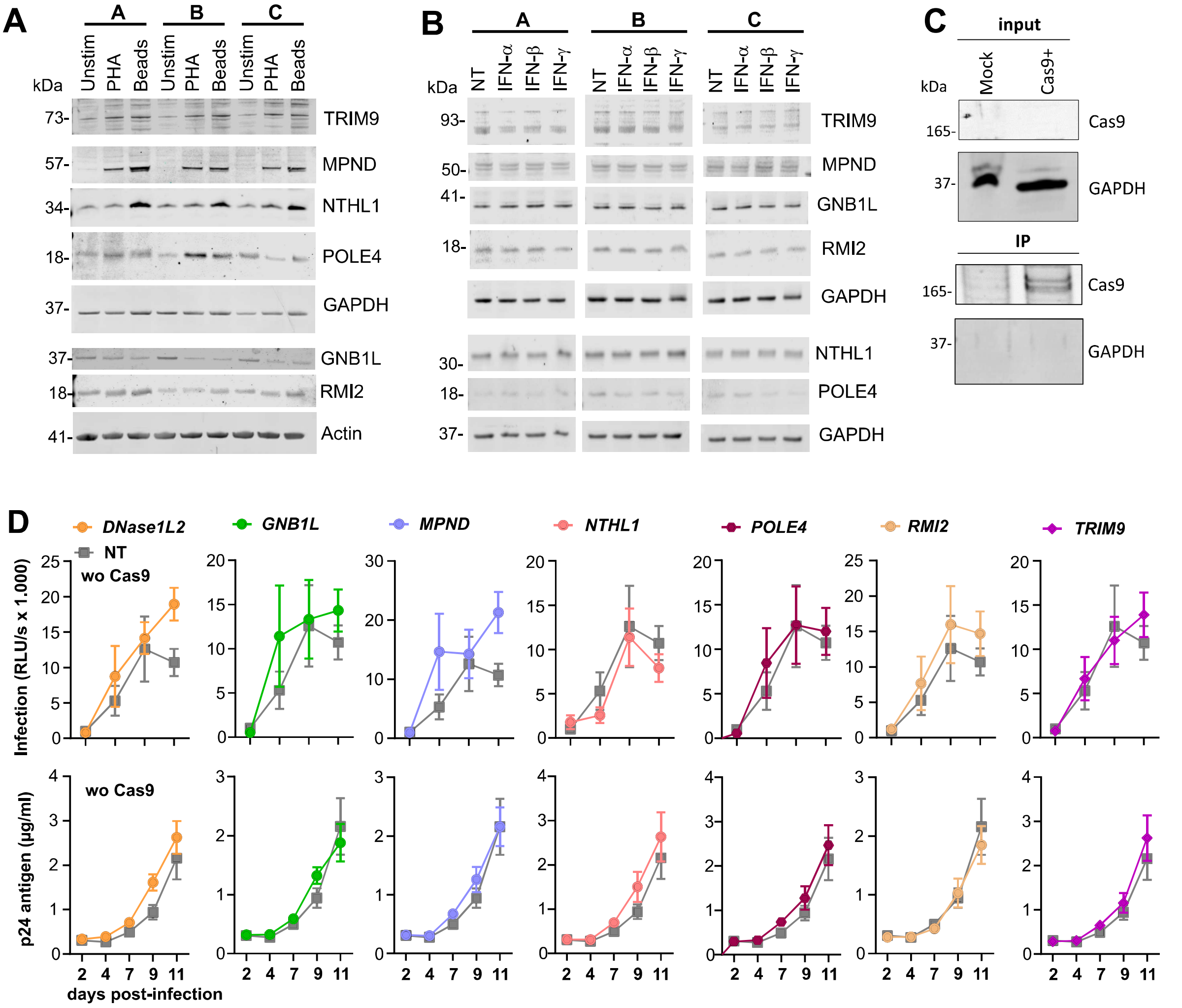

### Volcic *et al.,* Figure S6

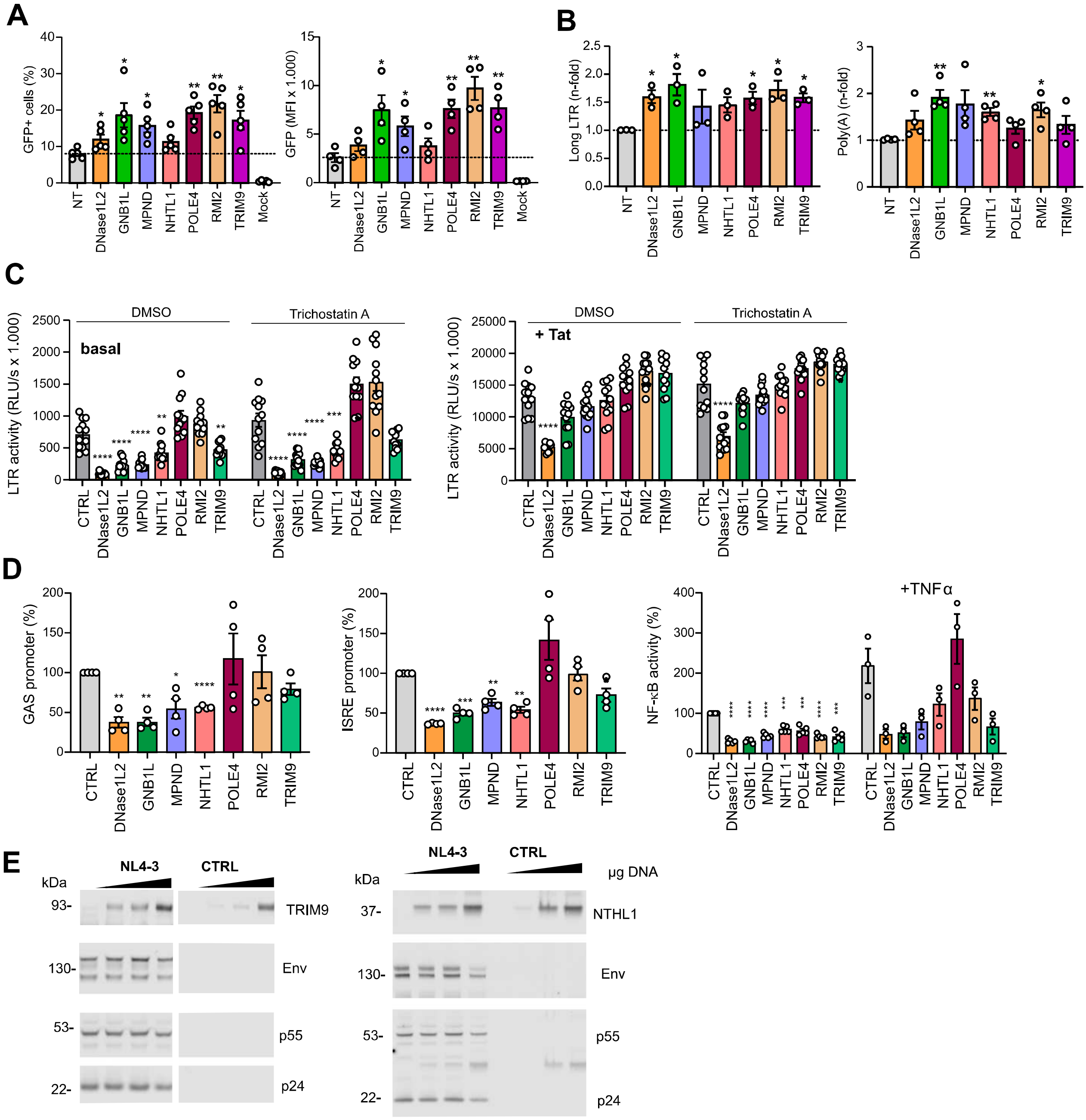

### Volcic *et al.,* Figure S7

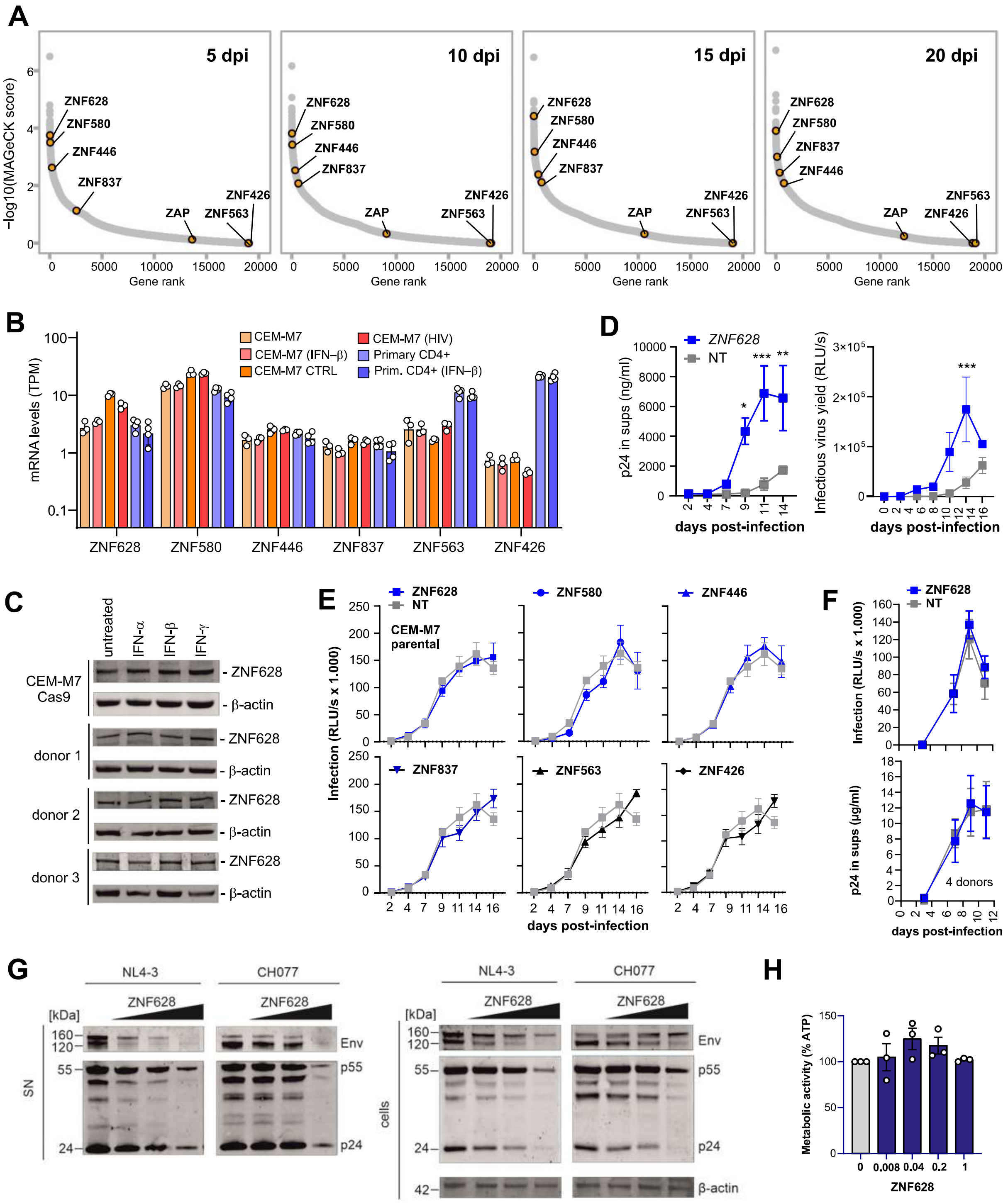

**A**

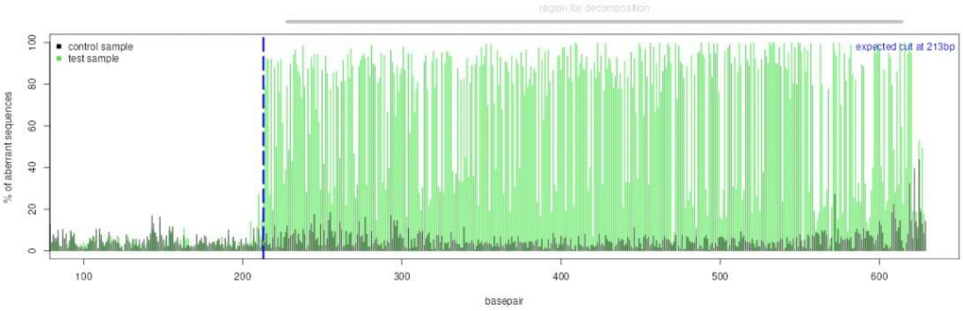
region for decomposition
control sample
test sample
expected cut at 213bp
% of aberrant sequences
0 20 40 60 80 100
100 200 300 400 500 600
basepair

**B**

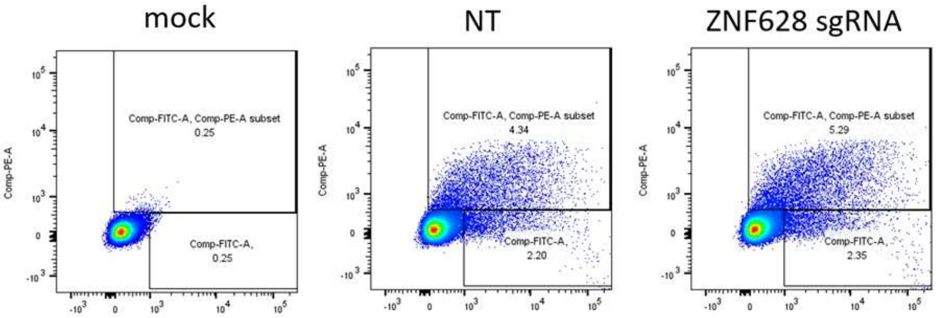
mock
Comp-PE-A
$10^5$ $10^4$ $10^3$ 0 $-10^3$
Comp-FITC-A, Comp-PE-A subset
0.25
Comp-FITC-A,
0.25
$-10^3$ 0 $10^3$ $10^4$ $10^5$
NT
Comp-PE-A
$10^5$ $10^4$ $10^3$ 0 $-10^3$
Comp-FITC-A, Comp-PE-A subset
4.34
Comp-FITC-A,
2.20
$-10^3$ 0 $10^3$ $10^4$ $10^5$
ZNF628 sgRNA
Comp-PE-A
$10^5$ $10^4$ $10^3$ 0 $-10^3$
Comp-FITC-A, Comp-PE-A subset
5.29
Comp-FITC-A,
2.35
$-10^3$ 0 $10^3$ $10^4$ $10^5$
